# A 3D transcriptomic atlas of the queen and worker bumble bee brain

**DOI:** 10.64898/2026.12.22.775911

**Authors:** Scott W. Wolf, Ian M. Traniello, Fiona E. Corcoran, Daniel C. Castro, Andrew E. Webb, Callum J. Kingwell, Sarthok R. Rahman, Xinhao Liu, Hongyu Zheng, Thomas Lund Koch, Helena Safavi-Hemami, Shao Zhi George Liu, Ella Bwonya, Benjamin J. Raphael, Sarah D. Kocher

## Abstract

Linking gene expression to behavior requires knowing both the molecular identities and anatomical addresses of the cells involved. To this end, we combined spatial and single-nucleus transcriptomics to build a three-dimensional atlas of the bumble bee brain. We profiled 1.3 million cells for 101 genes across serial sections of a queen and worker *Bombus impatiens* brain, mapping spatial profiles to a whole-transcriptome reference to give each cell a paired anatomical and molecular identity. Spatial expression patterns delineate classical insect neuropils and reveal finer subdivisions within regions as well as continuous molecular variation within cell-type boundaries. Between castes, cell-type composition is broadly conserved, and caste-biased expression spans cell types, with the most extensive changes in glia and Kenyon cells. Genes implicated in feeding and reproduction showed higher expression in queen Kenyon cells, whereas other caste differences emerged in the spatial extent of expression. The atlas is available as an interactive community resource.

## Main

New advances in transcriptomics have made it possible to study nervous systems at cellular resolution (Davie et al. 2018; Özel et al. 2021). Community efforts like the Fly Cell Atlas Consortium, the Mosquito Cell Atlas, and brain cell censuses in mouse and marmoset have surveyed hundreds of thousands to millions of cells or nuclei across the adult body or brain, including the nervous system (Li, Janssens, et al. 2022; Goldman, DeFoe, Qi, et al. 2025; Yao, Velthoven, et al. 2023; Krienen et al. 2023). However, these sequencing methods dissociate sampled tissues, and so discard each cell’s position.

Position is not incidental in the nervous system. Linking variation in behavior to its molecular basis requires a brain map in which every cell has both a molecular identity and an anatomical address (Robinson, Fernald, and Clayton 2008; Chen and Hong 2018; Moffitt et al. 2018). Spatial transcriptomics methods can retain position, but they also carry a cost in scope. For example, imaging-based spatial methods can resolve single cells, but they measure a preselected gene panel over a capture area far smaller than most brains, limiting sampling depth. In *Drosophila*, a 100-gene panel was measured across thirteen head sections drawn from twelve individual flies, localizing major cell classes. However, these sections were taken from different animals and could not be assembled into a volume (Janssens et al. 2025). Similarly, mouse atlases (Yao, Velthoven, et al. 2023; Zhang, Pan, et al. 2023) are built from spaced series of sections, with the tissue between them unmeasured. Even atlases built from spaced sections of whole brains have typically required massive community-level efforts (Yao, Velthoven, et al. 2023).

Brains on the millimeter scale turn the capture area constraint into an opportunity: an entire brain’s serial sections fit within the scope of a single experiment. Bees possess tiny brains capable of remarkable plasticity and elaborate social life. They also provide natural experiments in how one genome builds different brains: queens and workers share a genome yet differ radically in their behavioral and reproductive traits. Understanding how a shared molecular and cellular repertoire generates phenotypic differences among colony members has been a central focus of social insect research for decades (Robinson, Grozinger, and Whitfield 2005; Smith et al. 2008; Traniello et al. 2023; Li, Wang, et al. 2022). Most comparisons of social insect brains have focused on whole tissue, yet the insect brain is highly heterogeneous and whole-brain studies can mask crucial variation localized to particular cell types.

Here, we build a three-dimensional, spatially resolved cellular reference atlas for the entire brain of the bumble bee, *Bombus impatiens*, by generating and combining spatial and single-nucleus transcriptomic (snRNA-seq) datasets. *B. impatiens* is eusocial, forming annual colonies with a single reproductive queen and hundreds of largely non-reproductive workers. Queens and workers differ in body size and reproductive physiology but, unlike in more elaborate insect societies, the castes are not morphologically discrete. Instead, worker body and brain size vary continuously, as in *B. occidentalis* (Riveros and Gronenberg 2010), and although queens have relatively larger antennal lobes, lobulas, and mushroom body collars than workers (Richardson et al. 2026), these are quantitative shifts, not distinct structures. Therefore, differences between queens and workers are more likely represented by cell type proportions and expression programs than by distinct cell types (Li, Wang, et al. 2022; Zhang, Wang, et al. 2022). A reference in which every cell carries both a cell type label and an anatomical position provides the coordinate system onto which such variation, between castes and among individuals, can be mapped.

We profiled 1,300,192 cells for 101 genes at subcellular resolution across serial sections of a queen and a worker brain, and reconstructed each into a three-dimensional volume. We combined these data with a new reference genome assembly and replicated snRNA libraries for queens and workers, and we transferred cell type identity from the snRNA-seq dataset to our spatial volumes. Together, this integrated atlas allows us to ask: (1) whether molecular identity recapitulates classical anatomy or reveals novel structure within anatomically defined cell types, (2) whether queen and worker brains differ primarily in cellular composition or in the genes expressed within each cell type, and (3) where in the brain caste variation is localized. This atlas is released as an interactive, three-dimensional web resource (https://kocherlab.github.io/bombus-impatiens-brain-atlas/) in which any gene or region can be examined in anatomical and cell type context.

## Results

### Paired genomic and spatial resources for studying the bumble bee brain

We generated matched genomic and spatial datasets to study the bumble bee brain, including: (1) *Upgraded genome assembly*. We extracted DNA from a single, haploid male, and used a combination of PacBio HiFi and Omni-C to generate a chromosome-level genome assembly and annotation for *B. impatiens*. This new assembly contains 18 chromosome-length scaffolds produced from 26 contigs. EGAPx annotation identified 10,994 genes, with a BUSCO score of 99.0% (Supplementary Methods). Compared with the long-read, chromosome-level assembly of Toth et al. (2024) (BIMP_3.0), contig N50 rises from 3.2 to 14.9 Mb and the number of gaps falls from 761 to 8. (2) *Spatial transcriptomic datasets*. We generated whole-brain spatial transcriptomic data from a colony-matched queen and worker *B. impatiens* brain (n=1 each), profiling 101 genes with a custom Xenium panel (Supplementary Data 1). Each brain was cryosectioned at 10 µm through the full anterior–posterior extent of the cerebral ganglia. (3) *Single-nucleus RNA-seq datasets*. We also generated a *B. impatiens* snRNA-seq reference containing 73,463 nuclei (53,230 from the central brains of six queens and six workers from matched colonies, pooled in pairs into three samples per caste, and 20,233 from a separate sequencing of the optic lobe; Methods). We manually annotated the resulting cell clusters into 29 transcriptomic populations using marker genes from the literature (Fig. 1E). (4) *Matrix-assisted laser desorption ionization mass spectrometry imaging (MALDI-MSI) dataset*. MALDI imaging data were acquired at a 20 µm spatial resolution, also performed on a queen and worker brain cryosectioned through its full extent.

**Figure 1.**
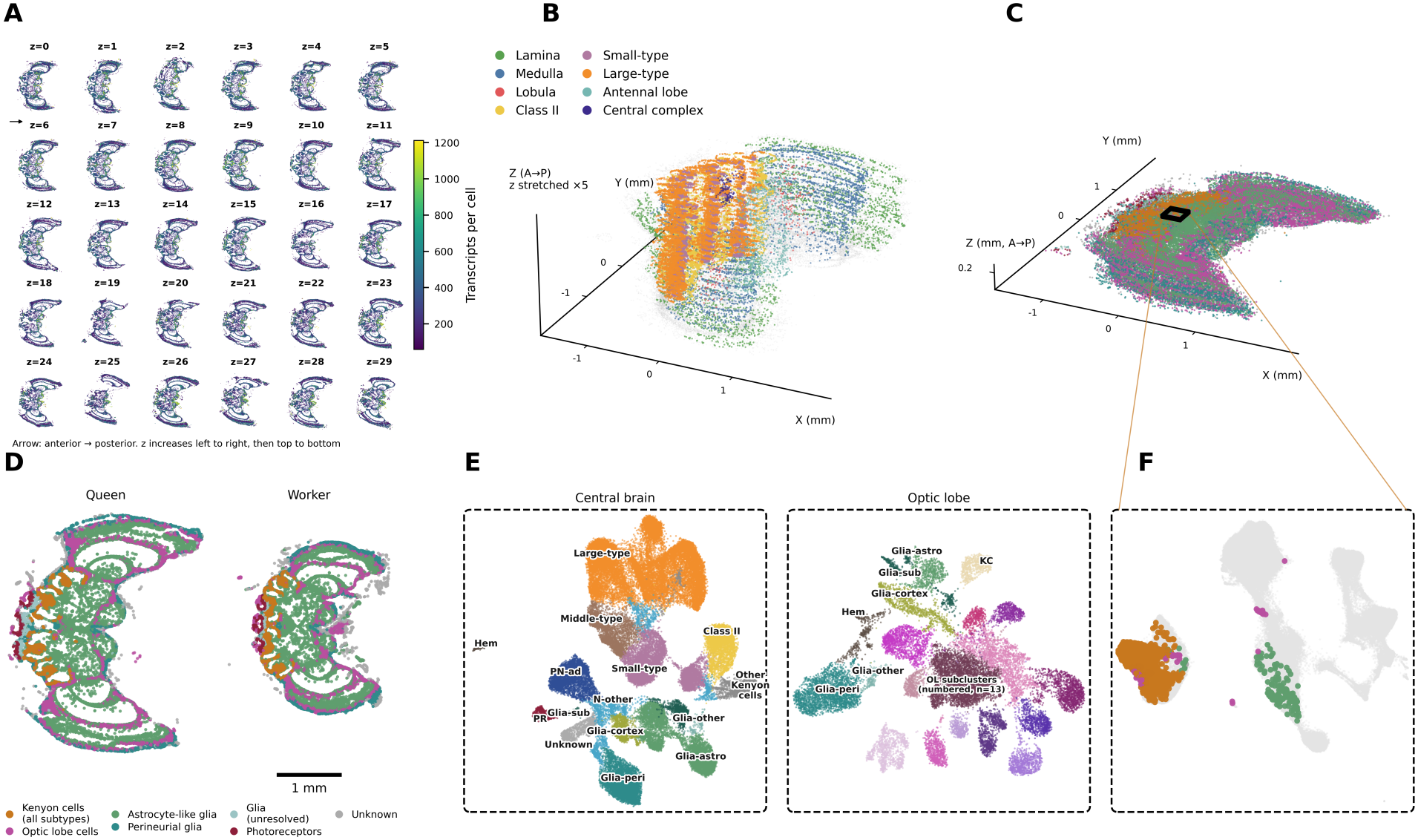
A three-dimensional atlas of the *Bombus impatiens* brain gives each of 1.3 million cells an anatomical position and a transcriptomic identity. (**A**) Serial 10 µm cryosections of the full queen brain along the anterior–posterior axis, ordered from anterior to posterior (z=0 to z=29), left to right and then top to bottom. Serial sections were sequentially arranged across the 10.45 mm × 22.45 mm capture area of two Xenium slides. Cells are colored by raw transcript abundance following automatic segmentation with the Xenium Analysis suite. (**B**) Reconstructed queen brain volume in three-dimensional space, colored by hand-annotated anatomical region; the z-axis is stretched fivefold so that individual sections can be told apart. The three Kenyon cell compartments (non-compact, inner compact, outer compact) are here termed Large-type, Small-type and Class II Kenyon cells, in line with recent nomenclature. Exploded view: Supplementary Fig. S3. (**C**) Cells in **B** now colored by single-nucleus (sn) RNA-seq cell type annotation, transferred with Tangram and voted per cluster (colors as in **D**; Methods). The black box outlines a block of tissue mostly within the Small-type Kenyon cell compartment, 255 × 255 µm in the section plane and three consecutive sections (30 µm) deep. Its corresponding cells are shown in **F**. (**D**) Representative mid-brain sections, queen (left) and worker (right), colored by cell type (Methods; *Glia (unresolved)*, clusters at least 50% glial with no single glial type dominant; *Unknown*, a reference cluster of unresolved identity, and *Photoreceptors*, the two other labels that win a cluster). Scale bar = 1 mm. (**E**) The snRNA-seq reference (central brain and optic lobe processed and analyzed separately): 29 annotated cell types, including 13 numbered optic lobe subclusters. Kenyon cell populations (*Large-*, *Middle-*, *Small-type*, *Class II* and *Other Kenyon cells*) colored as in Fig. 4A; *KC*, generic Kenyon cells; *PN-ad*, anterodorsal projection neurons; *Unknown*, a cluster of unresolved identity; *N-other*, *PR*, *Hem*, other neurons, photoreceptors, hemocytes; *Glia-\**, the five glial types (Methods). (**F**) UMAP of the combined Xenium data (1,300,192 cells; 200,000-cell subsample shown) with the cells boxed in **C** in their cell type colors: a compact anatomical volume maps to a restricted subset of cell types, primarily consisting of Kenyon cells, and some glia.

Throughout the manuscript, we summarize spatial caste contrasts as descriptive effect sizes without caste-level significance tests because the spatial cohort comprises a single queen and a single worker brain (n = 1 per caste) and the sections of each brain are not independent biological replicates (Lazic 2010; Zimmerman, Espeland, and Langefeld 2021). Within-brain spatial statistics that do not depend on caste replication (e.g. cell type localization such as focal cell type versus rest enrichment) are reported normally. All replicated caste-level statistical inferences derive from the n = 3 snRNA-seq reference.

### A complete, three-dimensional atlas of the bumble bee queen and worker brain

The small size of the bee brain allowed each series for queen and worker to be arrayed across the capture area of two Xenium slides and profiled in a single run per brain (Methods). The queen and worker series contained 686,105 and 614,087 cells, respectively (1,300,192 total; quality metrics in Supplementary Fig. S1B and Supplementary Data 2). We aligned each series into coherent three-dimensional coordinates by pairwise optimal transport between adjacent sections (PASTE3, Raphael Group 2025; Zeira et al. 2022; Liu, Zeira, and Raphael 2023; one adjacent worker pair is aligned by translation only, Supplementary Methods), producing a reconstruction of each brain in which every detected cell carries an anatomical position (Fig. 1A,B). The series comprise 30 queen and 35 worker sections and span 290 and 340 µm in *z* at 10 µm section spacing. Unsupervised Leiden clustering (Traag, Waltman, and Eck 2019) of spatially resolved brain cells recovered major anatomical structures, showing that the preselected Xenium gene panel identifies major cell types and regions (Supplementary Fig. S2). To relate these clusters to known anatomy, we manually outlined eight major brain regions spanning the optic lobe, mushroom body, central complex, and antennal lobe (Fig. 1B, Supplementary Fig. S3). We next assigned cell type identities to the clusters using the separately collected single-nucleus (sn) RNA-seq reference.

### Cell identity, neuroanatomy, and composition agree across castes

We mapped the 29 cell clusters established by snRNA-seq (Supplementary Data 3) onto the Xenium atlas with Tangram2 (Huang et al. 2025) (Tangram hereafter) using genes shared between modalities, and assigned labels at the level of expression-defined Leiden clusters rather than individual cells (Methods). We report 17 *atlas types*, which pool into eight coarse *groups*, because the panel does not resolve the 13 optic lobe subtypes (Supplementary Methods). The label assignment uses no anatomical information; anatomy informed only the choice of Tangram configuration: no setting in a preregistered grid met its criterion for stability across seeds, so we kept the one with the smallest spread across seeds among those that passed an anatomy floor. Averaging ten seeds then brought its labels within a separate stability criterion for averaged labels, defined after the single-seed results (Supplementary Methods). The floor required each Kenyon cell compartment to be at least half *Kenyon cells* and the optic neuropils together at least a quarter *Optic lobe cells* by cluster vote, so anatomical agreement is a consistency check rather than a fully independent test. Overlaid on the tissue, the labels follow coherent anatomical structures in both castes, including Kenyon cells populating the mushroom body calyx, glia lining neuropil boundaries, and *Optic lobe cells* in the optic lobes (Fig. 1C,D; Fig. 2). Quantitatively, Kenyon cell (KC) labels agreed with the outlined mushroom body at *F*_1_ = 0.920 at each of three Tangram seeds (Supplementary Methods). Cluster-level labels resolved the three largest populations, Kenyon cells (25.7%), glia (33.7%) and *Optic lobe cells* (36.6%), and photoreceptors (1.3%); no cluster was left undecided (labels from ten Tangram seeds; single seeds in Supplementary Methods). A further 2.7% of cells carry *Unknown*, the label of a transcriptionally complex reference cluster whose identity we leave unresolved. *Unknown* labels fell mostly at the section margin, with 85% of these cells within 50 µm of the tissue edge (31% of all cells) and 27% in tissue fragments detached from the section, and these cells carried a median of 151 transcripts against 337 overall. These cells thus lie mainly at the brain surface or at section edges.

**Figure 2.**
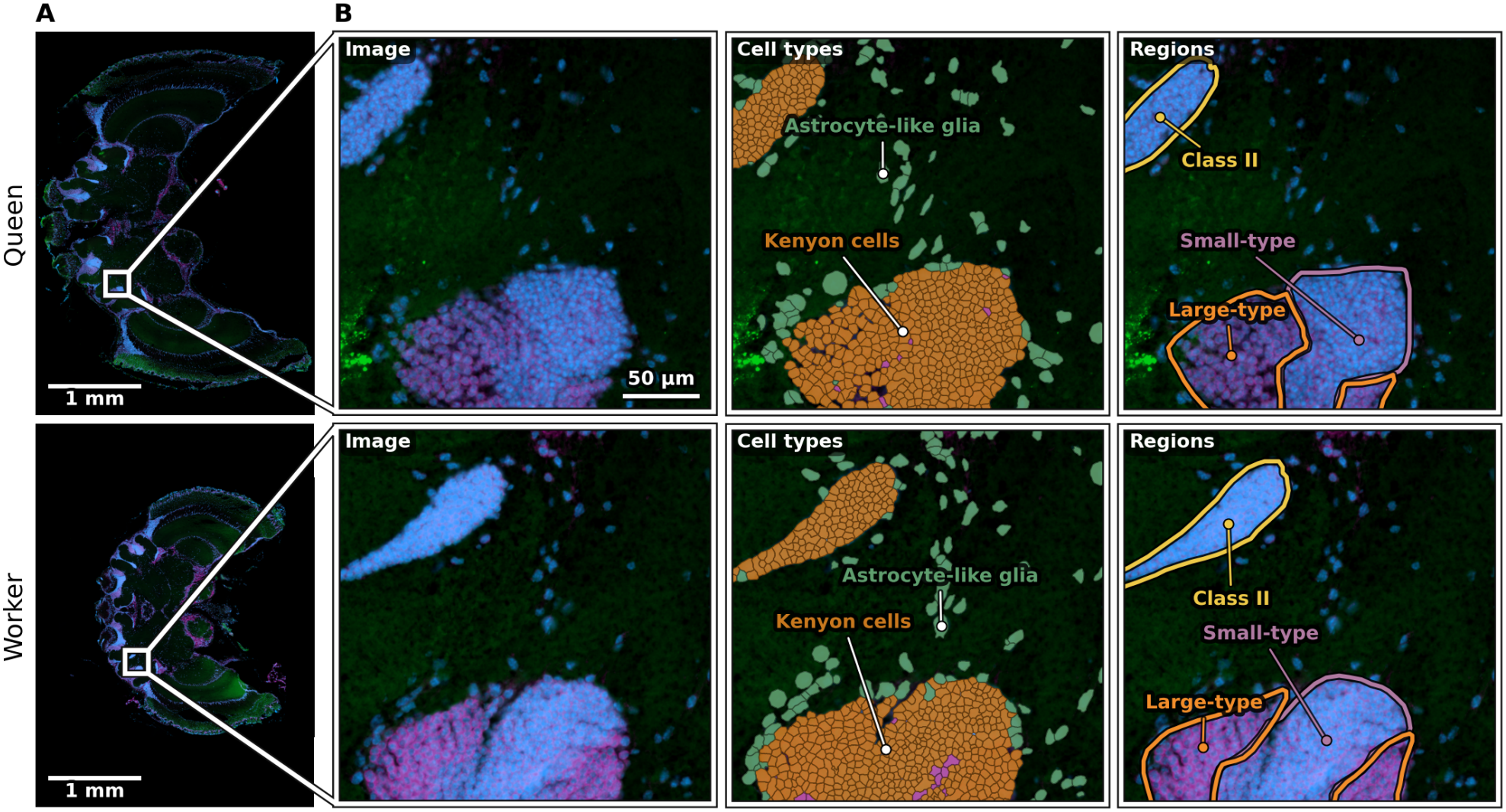
Cell type label transfer recapitulates classical anatomy in a queen and worker brain. (**A**) Multichannel Xenium image of the queen (*z* = 15 of 30, as numbered in Fig. 1A) and worker (*z* = 13 of 35) sections of Fig. 1D. Colors correspond to structures labeled as part of the Xenium In Situ Multimodal Cell Segmentation workflow: nuclei, cyan; membrane and cell-boundary, green; 18S ribosomal RNA, magenta. The box marks a 250 µm field in a lateral calyx of the mushroom bodies. (**B**) Magnified inset of boxed field in **A**: (left) image, (middle) automatically segmented cells colored by cluster-vote cell type label (colors as in Fig. 1D, Kenyon cells pooled; cells absent from the atlas not drawn), (right) hand-drawn region outlines (colors as in Fig. 1B).

To test if the panel genes we selected are sufficient to distinguish cell types in the bumble bee brain, we used several measurements to compare the cross-modality cell type mapping. Overall, we find high concordance between each measure (Supplementary Fig. S9). Held-out gene imputation recovers spatial expression with a median cosine similarity of 0.67 (versus 0.38 for randomly paired genes; Supplementary Fig. S5A, Supplementary Methods). Expression agrees between modalities (Spearman *ρ* = 0.68, *P* = 7.4×10^−15^, of each gene’s mean log-normalized expression across the 17 atlas types; *n* = 100 genes, as one panel gene, *pro-corazonin*, is absent from the optic lobe reference) and within each of the 17 atlas types (median *ρ* = 0.751; Supplementary Fig. S10). A classifier using only the panel genes assigns held-out reference nuclei to the 17 atlas types at balanced accuracy of 0.75 (mean per-type recall; 0.06 at chance), against 0.93 from the full shared transcriptome (Supplementary Methods). Therefore, while the panel represents only a fraction of the full transcriptome, panel genes are sufficient to distinguish cell types in the bumble bee brain.

As with positional information in development (Tkačik and Gregor 2021), a cell’s local neighborhood can encode its anatomical region. Using the 101-gene panel, we find that a cell’s 20 nearest neighbors predict its anatomical region at 71.0% accuracy from their transferred cell types (66.2–74.0% across ten Tangram seeds), against 44.2% from the cell’s own transferred cell type alone and a majority-class baseline of 31.7%, comparable to the 73.4% that the same neighbors’ spacing, size and transcript counts reach with no cell type information. Anatomical assignments based on the Leiden clusters from the 101-gene panel are even more accurate: assignments using this approach reach 92.7% accuracy, and cluster identity alone predicts region at 85.6% before any neighborhood information is added (Supplementary Methods). The Tangram-transferred labels are thus a coarse but spatially organized reading of a finer structure present in the expression data itself.

We then asked whether queen and worker brains differ in cell type composition (Fig. 3), cell type-specific gene expression patterns, or both. We scale each queen–worker difference against section-to-section variation within a single brain, measured as the per-section standard deviation for composition and over 200 random contiguous-block splits per brain for expression (Methods).

**Figure 3.**
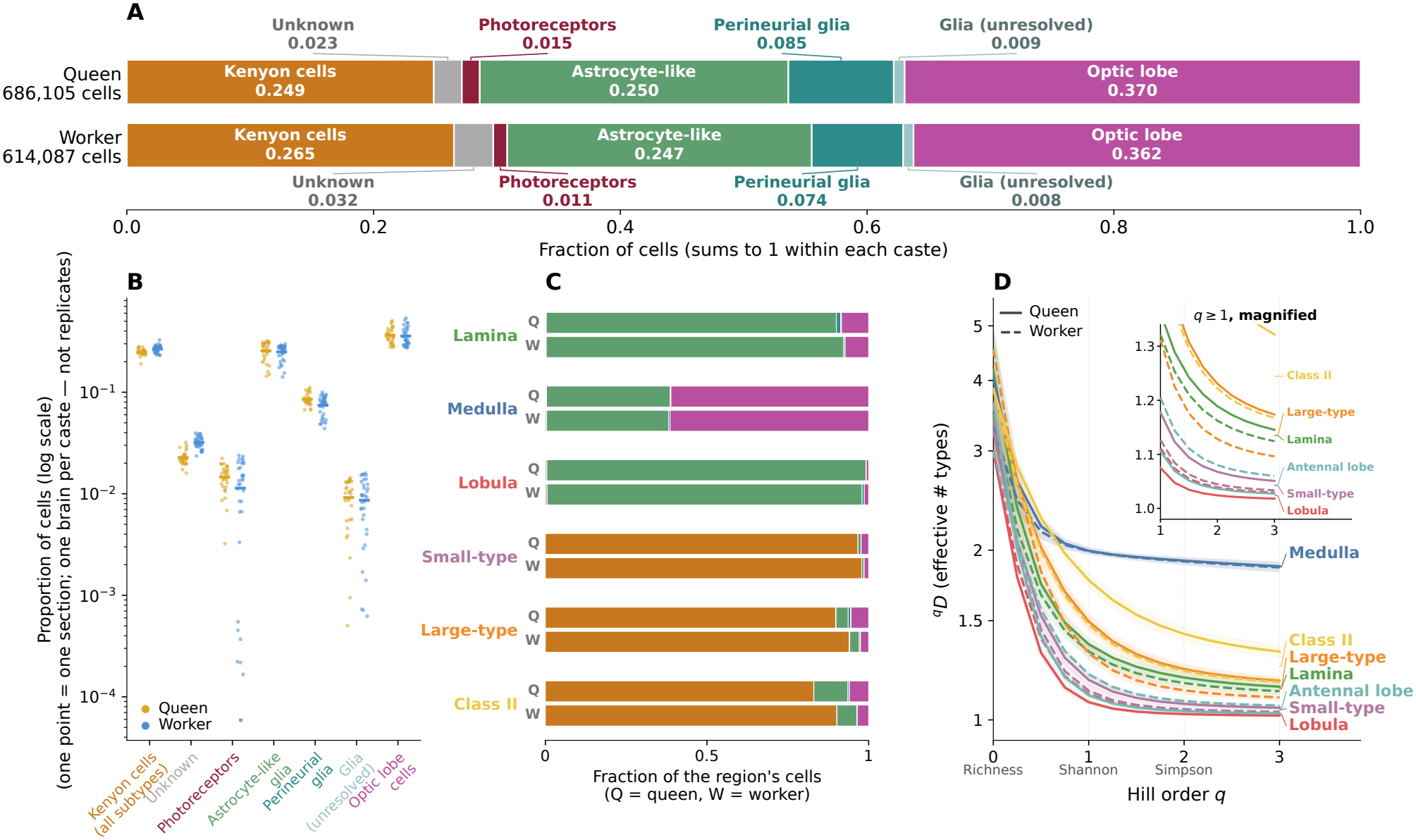
Shared cell type composition across queen and worker brains. (**A**) Brain atlas cellular composition does not strongly differ by caste, though perineurial glia and Kenyon cells were observed as slightly queen- or worker-biased, respectively. Cell types are identified by label transfer from the annotated snRNA-seq reference and a per-cluster vote (Supplementary Methods). (**B**) Caste-associated cell-type ratios are stable throughout the brain. Bars represent caste means across cryosections. (**C**) Cellular composition in the optic neuropils and Kenyon cell compartments across queens (Q) and workers (W). Glia are more abundant in primary sensory neuropils like the lamina, medulla and lobula of the optic lobe compared to densely packed Kenyon cells of the mushroom body; in the lamina and lobula this reflects the cluster vote, which assigns nearly all of their cells to astrocyte-like glia (Supplementary Methods). (**D**) Cellular composition in each brain region is similar between castes. *^q^ D* (Hill 1973; Jost 2006) per region from *q* = 0 (richness) to *q* = 3; for *q* ≥ 2, one or two types dominate each region (1.0 to 1.4 effective types, 1.9 in the medulla) and castes differ by at most 0.2 (inset). The medulla alone stays near two effective types at every order of one or more, because it is a mixture of astrocyte-like glia and optic lobe cells (**C**). Rarefied to *N* = 2,316 cells/caste; bands, 95% intervals over rarefaction subsamples of cells; no test (Supplementary Methods). Replicated caste inference is in the *n* = 3 snRNA-seq reference (Fig. 6).

Cell type composition was broadly similar between queens and workers. Every cell type of the snRNA-seq reference contained nuclei from both castes, with a queen share of 35–60% across all 15 central brain types (the fraction of each type’s nuclei that came from queens; reference composition by sample in Supplementary Fig. S11). After label transfer, the two castes had nearly the same cell type proportions (Fig. 3A-B; Supplementary Methods). The higher resolution provided by the replicated snRNA-seq data reveals that Kenyon cell subtype proportions vary across caste: *Class II* is 14.4% of named Kenyon cell nuclei in queens against 8.9% in workers, and *Small-* plus *Middle-type* 28.4% against 35.5%, with no overlap between the queen and worker samples (Supplementary Methods). However, comparisons of the manually annotated anatomical regions indicate that there is more variation across Kenyon cell compartments than across castes (Fig. 3C-D).

### The atlas resolves novel spatial structure within classical cell types

Kenyon cells are the intrinsic neurons of the mushroom body and play crucial roles in learning, memory, and sensory integration (Belle and Heisenberg 1994; Gronenberg 2001; Menzel 2014). The honey bee mushroom body calyx contains two Kenyon cell classes: class I KCs and class II KCs. Within the class I KCs, up to three different subtypes have been characterized: large (lKCs), middle (mKCs), and small (sKCs). In total, these four KC subtypes can be distinguished by soma size, location and gene expression (Farris, Abrams, and Strausfeld 2004; Kaneko et al. 2013; Oya et al. 2017). Our *B. impatiens* reference supports all four types (small, middle, large, and class II) as well as an unannotated population, *Other Kenyon cells* (4.4% of Kenyon cell nuclei, 649 marker genes), which does not match a named type (Fig. 1E). Small, large, and class II each map to an outlined compartment: the non-compact region contains lKCs, the inner-compact region contains sKCs, and the outer-compact region contains class II KCs. mKCs are not visually distinguishable by anatomy alone and were therefore not manually annotated. The Xenium panel recovers these three anatomically-defined regions from its own unsupervised clusters (Supplementary Fig. S12), and restricting the mapping only to cells within the mushroom bodies (*restricted reclassification*; Methods) resolves all five Kenyon cell labels (Fig. 4B). Drawn onto the tissues, the populations form the same two blocks as the manually outlined lKC and sKC compartments in both castes (Supplementary Fig. S6). The compartments were outlined from tissue morphology and the subtype identities come from published markers, so neither was derived from the other.

**Figure 4.**
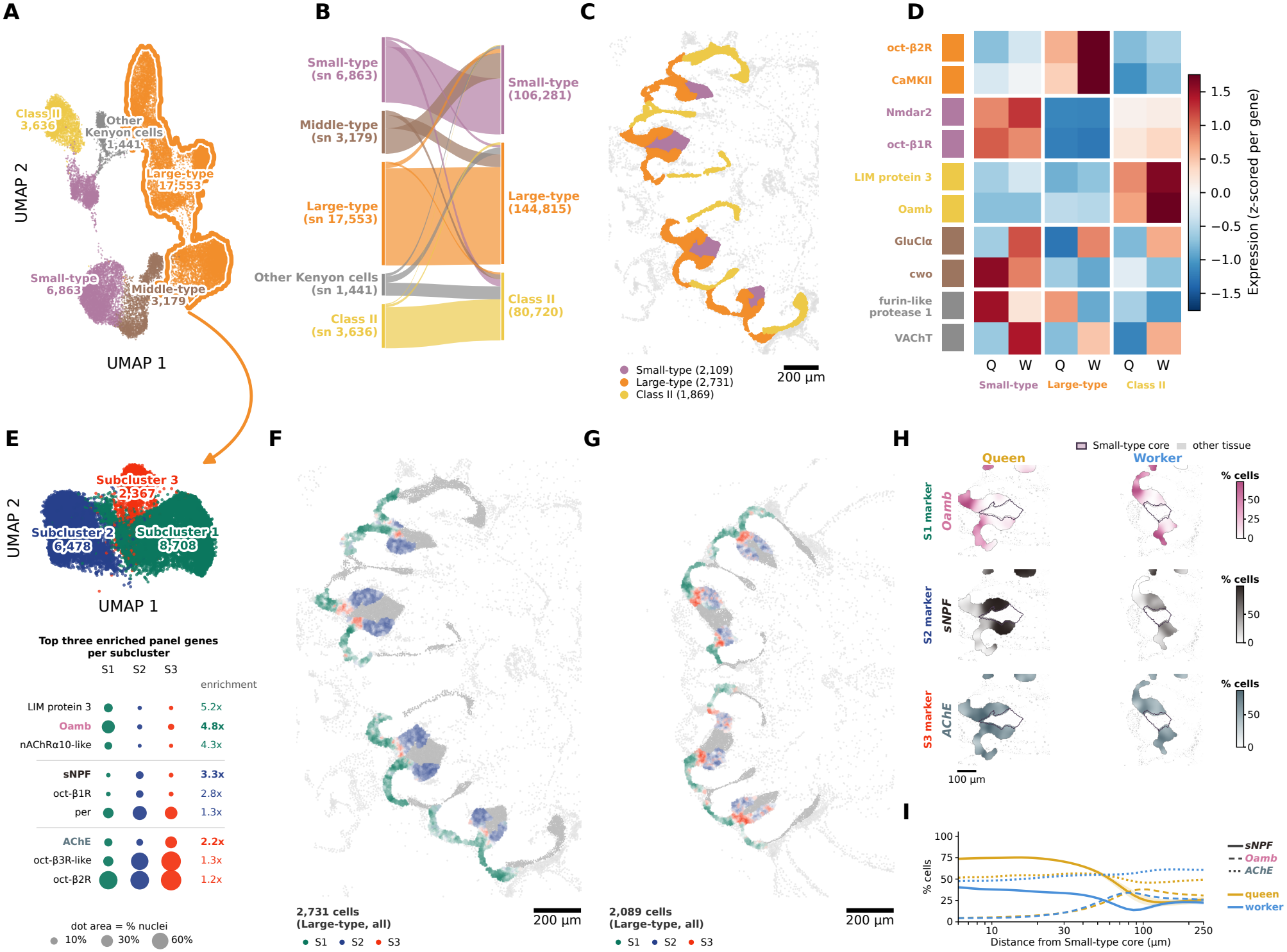
Multimodal integration of single-nucleus and spatial transcriptomics refines cryptic spatial and molecular variation within Mushroom body Kenyon cell subtypes. (**A**) All 32,672 central brain snRNA-seq Kenyon cell nuclei clustered into five populations corresponding to four named types, based on markers from the literature, plus *Other Kenyon cells*. (**B**) Annotated snRNA-seq Kenyon cell populations (left) transfer to consistent anatomical classifications (right). Ribbon thickness is the number of Xenium cells in the Kenyon cell compartments (both castes) assigned to each population (left) within each compartment (right; cell counts in parentheses); “sn” gives the reference nuclei per population. Each anatomical compartment is dominated by its namesake cell type: *Large-type* 77.8% (queen) and 81.4% (worker) of the Large-type compartment, *Small-type* 63.5% and 61.2%, *Class II* 57.7% and 64.9%. Per-cell confidence (seed 42; chance 0.20) has median 0.841, with 6.1% of cells below 0.5. (**C**) The three hand-outlined Kenyon cell compartments in one queen section (*z* = 26 of 30, as numbered in Fig. 1A; also in **F**, the worker’s *z* = 26 in **G**): Small-type 2,109, Large-type 2,731, Class II 1,869 cells, colored by compartment, not by transferred label. Scale bars = 200 µm. (**D**) Variation in the top snRNA-seq marker genes of each Kenyon cell subtype (Wilcoxon test with castes pooled, *P*_adj_ < 0.05; mean Xenium expression per compartment and caste, z-scored per gene; top two Xenium-panel genes per subtype shown) suggests molecular and potentially functional heterogeneity across densely packed cellular populations. (**E**) *Large-type* Kenyon cell (lKC) nuclei (17,553) subcluster into three groups (S1–S3; Supplementary Fig. S23). Below, the three panel genes most enriched in each subcluster; dot area corresponds to % of nuclei with at least one unique molecular identifier (UMI) count; bold genes are mapped in **H**. (**F**, **G**) lKCs mapped to a queen (**F**) and worker (**G**) section, colored by Tangram-projected subcluster probability (a per-cell blend: each pixel is the mean of the six nearest cells). Per-cell confidence over the three subclusters (chance 0.333) has median 0.671 across the three Kenyon compartments (14.2% of cells below 0.5; queen 0.664, worker 0.695). (**H**) Behaviorally relevant gene expression is differentially localized along a gradient in the lKCs, with overlapping subcompartments showing enrichment for *Oamb* (S1), *sNPF* (S2) or *AChE* (S3) in one calyx lobe per caste (smoothed over ∼16 µm); Small-type Kenyon cells outlined in black for reference; *AChE* changes little with distance. This gene expression gradient holds in 253 calyx lobe cross-sections (114 queen, 139 worker; expected sign for *Oamb* in 100% of lobes, for *sNPF* in 99% of queen and 96% of worker lobes). (**I**) Detection of *sNPF* (solid), *Oamb* (dashed) and *AChE* (dotted) against distance from the Small-type core, all Large-type compartment cells of the subcluster projection (queen 69,774 cells, 30 sections; worker 75,041, 35); bands (*sNPF*), 95% bootstrap over sections (Supplementary Methods).

Dissociated single-cell profiles can reveal variation in gene expression among cells of the same anatomically defined type, but they cannot, on their own, determine whether that variation follows a spatial pattern in the brain. We combined snRNA-seq and spatial transcriptomics to test whether gene expression varies along an anatomical gradient within the large-type Kenyon cells of the mushroom bodies. The mushroom bodies, and Kenyon cells in particular, play a central role in social behavior, learning and memory (Strausfeld 2012; Mobbs 1982) in insects. Large-type KCs are the most numerous cell type within the mushroom bodies, and our atlas reveals a novel spatial gradient within this cell class.

Reclustering the 17,553 *Large-type* nuclei based on their full transcriptomic profiles resolves three subclusters that are reproducible (adjusted Rand index, split-half ARI 0.89) but weakly separated (silhouette 0.156), consistent with graded zones rather than discrete groups (Fig. 4E, Supplementary Fig. S23; Fig. 4F,G). In tissue, the measured markers show the same order without the Tangram projection of the subclusters (Fig. 4H,I): *Oamb* detection rises with distance from the Small-type core and *sNPF* detection falls out to about 120 µm, measured in 253 lobe cross-sections with the expected sign in all of them for *Oamb* and in 99% (queen) and 96% (worker) for *sNPF*. Subcluster 3 lies between subclusters 1 and 2 in the projection (Fig. 4F,G), whereas its measured marker, *AChE*, changes little with distance (Fig. 4I). Among Large-type compartment cells at least 60 µm from the Class II compartment, *Oamb* detection still rises with distance from the core in all 65 sections. The finer Kenyon cell structure in the reference therefore appears as graded, spatially organized zones within a single morphological class, present in both castes.

### Spatial mapping localizes caste differences in neuropeptide expression

Neuropeptides are synthesized in the soma of neurons and then trafficked for deployment as neurotransmitters, neuromodulators, or neurohormones (Pol 2012; Wong et al. 2012; Nässel 2002; Nässel 2018). We used MALDI-MSI to visualize and compare spatial distributions of neuropeptides with distributions of their cognate transcripts. We then asked whether caste differences in neuropeptide localization and abundance lie within shared anatomical compartments, in the distribution of expressing cells across the brain, or both. Because mean expression depends on how the counts are normalized (Supplementary Methods), the spatial comparisons below are of expression prevalence, the fraction of cells that detect each gene. Two neuropeptide genes, *short neuropeptide F* (*sNPF*) and *tachykinin* (*Tk*), illustrate that both neuropeptide localization and abundance can vary across castes.

For *sNPF*, the caste difference is driven by variation in local abundance. In both brains, *sNPF* mRNA was concentrated in the mushroom body calyx, with fewer expressing cells in the worker than in the queen (Fig. 5A,B). This difference is the largest in one subregion of the Large-type Kenyon cell compartment. Within 30 µm of the Small-type core a median 75% of queen cells and 37% of worker cells per section detect *sNPF*; over all cells of the traced compartment, the queen-to-worker ratio is 2.0 within 120 µm of the core and 1.0 beyond it. In contrast, *Oamb* is detected in a similar fraction of cells in both castes (Fig. 4I). The replicated snRNA-seq data agree: *sNPF* is expressed at higher levels in the queen Kenyon cells (Fig. 5C; Supplementary Data 4): 21% of subcluster 2 nuclei in queens detect *sNPF* compared to 2.2% in workers. The queen bias of *sNPF* is therefore present in Large-type Kenyon cells as a whole (snRNA-seq) but, in space, largest near the core, a localization that requires both subclustering and spatial position. MALDI imaging of an independent queen–worker pair showed the peptide as a diffuse focus consistent with the mushroom body region in both brains (Fig. 5A).

**Figure 5.**
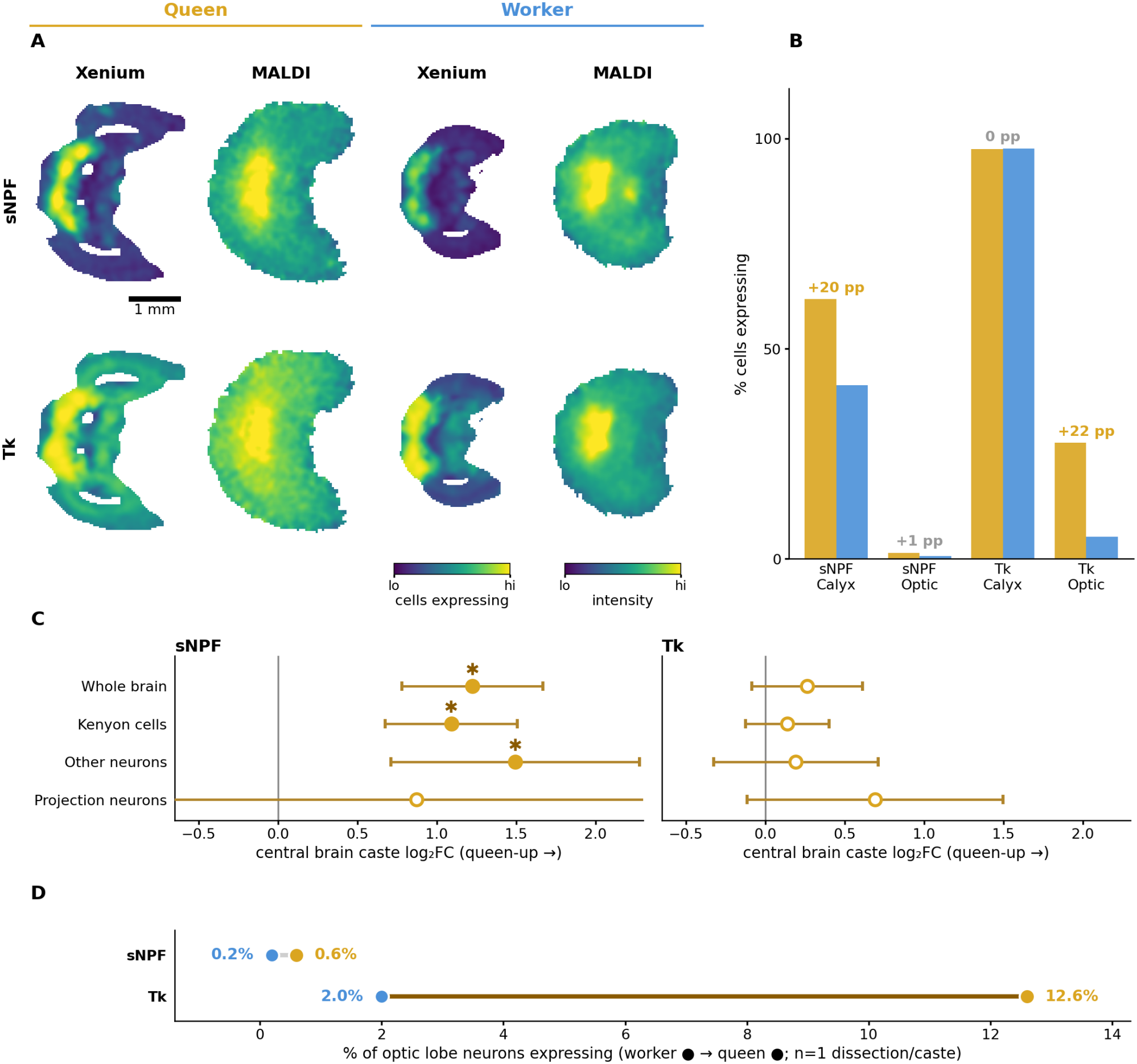
Spatial mapping of neuropeptides reveals caste-associated differences in both expression and distribution. (**A**) Xenium maps of expressing cells and matrix-assisted laser desorption/ionization (MALDI) peptide maps for *sNPF* (top) and *Tk* (bottom), queen and worker. Not co-registered; distribution, not coordinates, is compared, and MALDI shows location, not amount (peptide masses in Supplementary Methods). MALDI maps show the mean intensity per pixel in 40 µm bins, each scaled from zero to its own 96th percentile; bins with fewer than 5 pixels are blank. Scale bar 1 mm. Queen *Tk* extends beyond the Kenyon cells (Kenyon cell versus rest enrichment 2.9× queen, 6.7× worker). (**B**) Calyx and optic-neuropil cells expressing each gene: *sNPF* queen-up in the calyx (+20 percentage points), at floor in optic neuropils; *Tk* flat in the calyx, queen-up in optic neuropils (+22 percentage points). (**C**) snRNA-seq caste effect per central brain cell class (*n* = 3 per caste, DESeq2; 95% CI; filled + asterisk, FDR < 0.05): *sNPF* queen-up in Kenyon cells and other neurons, *Tk* null. (**D**) Optic lobe neurons expressing each gene (queen *n* = 8,584, worker *n* = 5,475), one pooled sample (six animals) per caste (blue, worker; gold, queen): *Tk* 2.0% → 12.6% (queen), *sNPF* at floor (0.2% → 0.6%). A–P profiles: Supplementary Fig. S16. “Expressing” = ≥1 transcript (Xenium) or ≥1 UMI (snRNA-seq): prevalence, not amount. The three modalities measure different animals.

Caste differences in *Tk*, on the other hand, are best explained by how broadly this gene is expressed. Of the 101 panel genes, *Tk* showed the largest worker-bias shift in Kenyon cell enrichment: 6.7-fold in the worker compared with 2.9-fold in the queen (Fig. 5A,B). This measure compares Kenyon cell compartments with the rest of the brain, where fewer cells expressed *Tk* in the worker than in the queen (Supplementary Figs. S21, S22; Supplementary Methods). In optic lobe snRNA-seq, independent of the spatial atlas (one pooled sample per caste), 12.6% of optic lobe neurons expressed *Tk* in the queen, compared with 2.0% in the worker. Kenyon cell carryover did not account for this difference (Fig. 5D; Supplementary Methods).

### Caste differences in expression are concentrated in glia and Kenyon cells

To compare queen and worker central brains across cell types, we performed pseudobulk differential expression analysis within each cell type, aggregating nuclei by caste × trial and fitting a model with trial (n=3) and caste as covariates (Methods). We identified 1,502 differentially expressed genes (DEGs) between castes in at least one cell type (excluding photoreceptors; false discovery rate [FDR] < 0.05; Supplementary Data 4). Caste-associated expression differences were shared predominantly among related cell types rather than across distinct cell classes (Fig. 6A). Glia exhibit the largest number of DEGs (n=1,127), most of which are queen-biased in expression (77% on average across the four annotated glial subtypes); the ten most significant per subtype are listed in Supplementary Data 5. Kenyon cells showed more variable patterns, with the balance of queen- and worker-biased expression differing among subtypes (Fig. 6B). When we refit the model with one trial’s caste labels swapped, the pooled glia and Kenyon cell DEG counts far exceed those of every swapped fit (671 against at most 71 for glia, 222 against at most 19 for Kenyon cells; Supplementary Methods), whereas the projection neuron and other neuron counts fall within that range.

**Figure 6.**
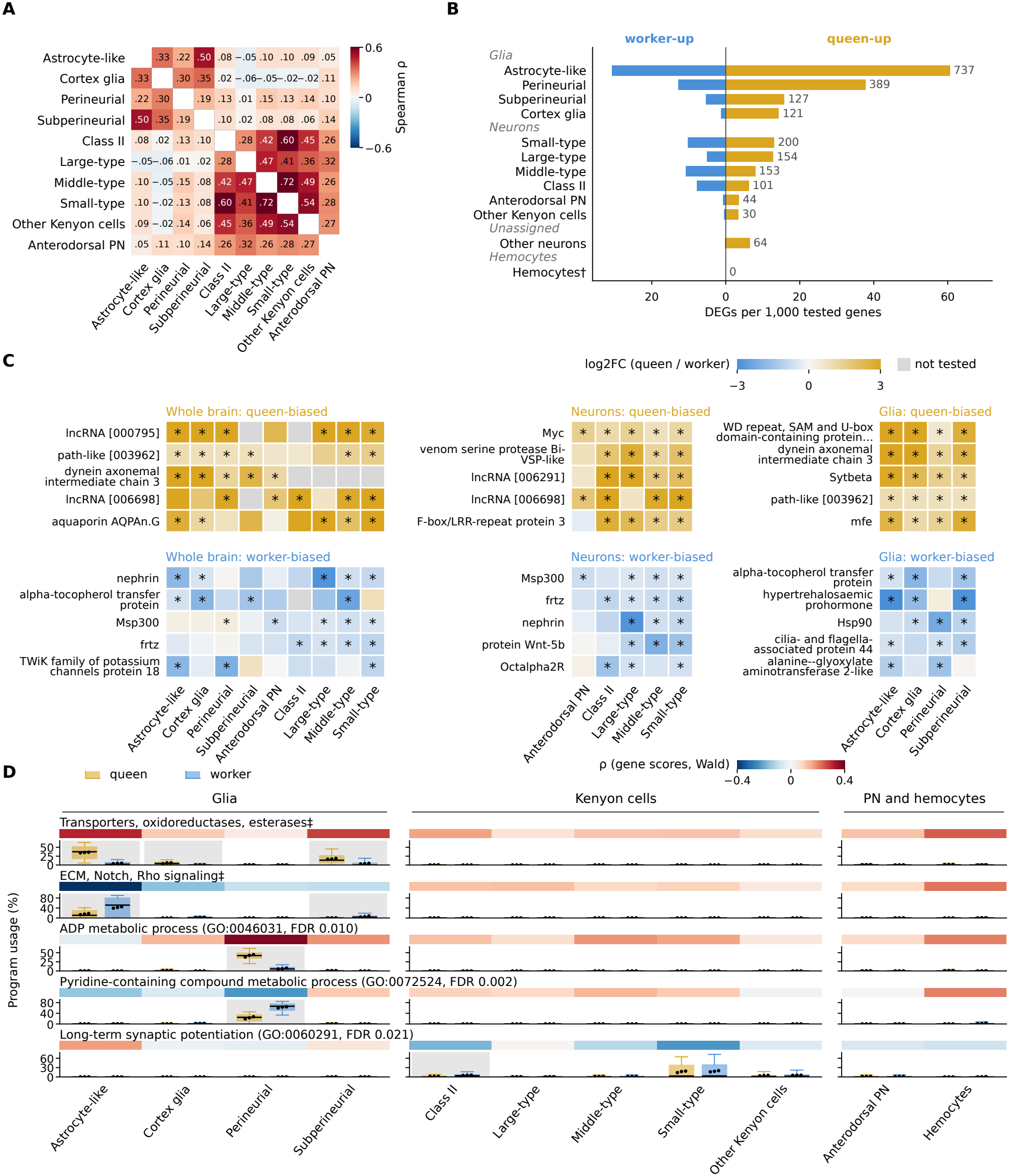
Glial and Kenyon cells deploy different gene expression modules across queens and workers. snRNA-seq data pseudobulked per cell type (DESeq2; ∼trial + caste; Benjamini–Hochberg FDR < 0.05; see Methods). (**A**) Caste-associated differentially expressed genes (DEGs) are similar within Kenyon cells and within glia. Heatmap shows similarity of the caste effect between cell types: rank correlation of caste effects (Wald statistic) over genes well detected in both types (baseMean at or above each type’s median; at least 500 genes per pair). (**B**) Glia dominate differential expression signals across the brain and are largely queen-biased. Caste DEGs per 1,000 tested genes, worker-up (blue, left) and queen-up (gold, right); the number at each bar is the DEG count (queen-up plus worker-up). Rows are grouped into glia, neurons, unassigned types and hemocytes, and sorted by that count. Photoreceptors (residual optic lobe contamination) and *Unknown* (Supplementary Fig. S13) are not shown. † Hemocytes, sequenced at low depth, have no DEGs (lowest *P*_adj_ 0.098). (**C**) DEGs are often shared within each broad cell class. For the whole brain, neurons and glia (*Other Kenyon cells* omitted), the five annotated genes or long non-coding RNAs (lncRNAs) significant with the same sign in the most cell types, queen-biased (top) and worker-biased (bottom); ties are broken by the mean |Wald statistic|. Color is log_2_ fold change (queen/worker), asterisks mark FDR < 0.05 in either direction, gray cells were not tested. Bracketed numbers are BIMP v4.3 gene identifiers, given where a gene has no name or its name is shared with other genes. (**D**) Most caste-biased gene programs are in glia (eight of nine combinations; cortex glia × program 26, one of the eight, is not shown). Five of the 50 programs of a joint cNMF of all central brain nuclei except photoreceptors (programs 18, 7, 20, 6 and 12, top to bottom). Each title is the lowest-FDR Gene Ontology (GO) biological-process term of a gene set enrichment analysis on the program’s gene scores, or a descriptive label (‡) where no term reaches FDR 0.05. Strip color, Spearman *ρ* between the program’s gene scores and the cell type’s caste Wald statistic. Boxes, usage per nucleus in queens (gold) and workers (blue), whiskers 5th to 95th percentile; dots, the three trial means. Gray, a caste difference in usage replicated in all three trials (Methods; Supplementary Data 6). No *P* value is computed for program usage.

The cellular growth regulator *Myc* was queen-biased in five of the six annotated neuronal subtypes, whereas genes implicated in neuronal wiring, such as *nephrin* and *wnt-5b*, were worker-biased in the three neuronal subtypes that make up the Class I Kenyon cells. We also found the octopamine receptor *Octalpha2R* to be worker-biased among Kenyon cells. Octopamine, an invertebrate analog to norepinephrine, modulates foraging and associative learning in honey bees (Giray, Galindo-Cardona, and Oskay 2007; Selcho 2024). Expression signatures in glia included genes associated with hormone metabolism, energy mobilization and cellular stress responses (Fig. 6C) (Helvig et al. 2004; Bomtorin et al. 2014; Jedlička et al. 2016; Darragh, Nelson, and Ramírez 2021). The amino acid transporter *path*-like, whose fruit fly relative *path* is implicated in glial nutrient sensing during brain development (Contreras and Sierralta 2022; Feng et al. 2020), was queen-biased across all annotated glial subtypes. In contrast, heat shock protein 90 (*Hsp90*) was worker-biased in three of the four glial subtypes. *Hsp90* is a molecular chaperone involved in protein homeostasis and neural responses to physiological stressors like foraging (Lutz et al. 2012).

In Kenyon cells, caste-biased genes included regulators of cellular biosynthesis, neuromodulatory signaling and synaptic organization (Fig. 6C). *Myc*, a regulator of ribosome biogenesis, translation, metabolism and cellular growth, was queen-biased in four of the five Kenyon cell types, as was the hormone-responsive transcription factor *Kr-h1* in pooled Kenyon cells. Worker-biased Kenyon cell genes included *Octalpha2R*, an octopamine receptor, identifying a potential difference in responsiveness to a neuromodulator implicated in bee foraging preferences (Giray, Galindo-Cardona, and Oskay 2007). Other worker-biased genes included *wnt-5b* (fly *Wnt5*), which promotes growth of the neuromuscular junction in *D. melanogaster* (Liebl et al. 2008), as well as several genes implicated in synapse formation and organization (Fig. 6) (Cherra and Jin 2015; Sugie et al. 2010; Bali, Lee, and Zinn 2022; Packard et al. 2015; Harris and Littleton 2015). Overall, Xenium expression trends in Kenyon cell compartments agree in direction with snRNA-seq: 66 to 69% of genes above the within-brain benchmark share the snRNA-seq caste direction, against 49 to 50% expected by chance (Supplementary Fig. S15, Supplementary Methods).

To identify coordinated gene-expression programs and assess their associations with caste, we performed consensus non-negative matrix factorization (cNMF) (Kotliar et al. 2019) jointly on all central brain nuclei except photoreceptors (Methods). We then compared program usage between castes within each cell type, requiring a mean difference of at least 0.5 standard deviations, the same direction and at least 0.25 standard deviations in each of the three trials, and a mean usage of at least 2% (Methods). Program 18, whose top genes include transporters and oxidoreductases, was queen-biased in astrocyte-like, cortex and subperineurial glia. In perineurial glia, two programs showed opposing caste biases and were enriched for overlapping metabolic functions: program 20 was queen-biased and enriched for ADP metabolic process (FDR = 0.010), whereas program 6 was worker-biased and enriched for pyridine-containing compound metabolic process (FDR = 0.002). One program localized to Kenyon cells (program 12, in Class II Kenyon cells) was enriched for long-term synaptic potentiation (FDR = 0.021) and action potential (FDR = 0.021), consistent with the worker-biased synaptic signaling and ion channel terms identified in the cell-type-specific enrichment analyses (Supplementary Data 7). Together, these analyses identify predominantly glial and metabolic caste-associated programs, alongside a weaker worker-biased signaling program in Kenyon cells.

## Discussion

Here, we present a new, integrative set of resources to facilitate the study of insect brains. Our study provides a roadmap to atlas development at the scale of a small collaborative group or even a single lab. We generated an improved chromosome-level genome assembly, a replicated single-nucleus reference, and three-dimensional spatial volumes of a queen and a worker brain from the eusocial bumble bee, *Bombus impatiens*. Thus far, spatial transcriptomic profiling of social insect brains has been limited to two-dimensional sections (Mu et al. 2025; Lee, Yeo, et al. 2026; Kim et al. 2026), including work on task-related variation among workers (Mu et al. 2025). We profiled 1.3 million cells reconstructed into two three-dimensional volumes, and we paired these spatial volumes with a replicated snRNA-seq reference of the queen and worker brain.

Since Dujardin’s initial description of the insect mushroom bodies in 1850 (Dujardin 1850), understanding of the bee brain has largely advanced through targeted anatomical (Strausfeld 2002), physiological (Galizia and Kimmerle 2004), and projectomic (Sayre et al. 2021) approaches. More recently, single-cell explorations of ant and honey bee brains have implicated particular cell types in reproductive division of labor and task allocation (Li, Wang, et al. 2022; Zhang, Wang, et al. 2022; Mu et al. 2025; Traniello et al. 2023). Here, we integrate spatial transcriptomic volumes with single-nucleus transcriptomics to anchor these dissociated cell types to the spatial coordinates that organize the brain.

Broadly, we find that molecular cell-type identity largely recapitulates the classical anatomy of the bee brain, and that queens and workers share the same cell types in broadly similar proportions. Caste differences lie primarily in gene expression, with the greatest divergence in the glia and Kenyon cells. The atlas and accompanying data are freely available as a community resource (https://kocherlab.github.io/bombus-impatiens-brain-atlas/).

Our atlas reveals new layers of complexity in the bee brain. Classical anatomy partitions KCs into different classes based on size and position in the calyx (Mobbs 1982; Fahrbach 2006; Strausfeld 2002). We identified a novel transcriptional continuum within the *Large-type* Kenyon cells: we find three lKC subclusters where gene expression varies, and our spatial data localize these subclusters to graded zones within the Large-type compartment. The correspondence with Kenyon cell birth order suggests that the gradient may reflect developmental history (Farris, Robinson, et al. 1999); whether it also marks functional differences is an open question. Comparable gradients in the mammalian hippocampus and cortex (Cembrowski, Bachman, et al. 2016; Tasic et al. 2018; Yao, Van Velthoven, et al. 2021) have informed a view of cell types as discrete populations with graded internal structure (Zeng 2022; Arendt et al. 2016; Cembrowski and Menon 2018; Kozareva et al. 2021).

Our atlas also reveals different ways in which neuropeptide transcripts can vary across castes. We find that *sNPF* shows variation in local abundance of its transcripts. *sNPF* is concentrated in the Kenyon cell compartment, and the queen has more of it there. *Tk* changes in distribution, with pooled Kenyon cell levels unchanged: in the queen, a larger fraction of optic lobe neurons express it (12.6% versus 2.0% in the optic lobe snRNA-seq data), and the atlas shows the same pattern brain-wide. Both peptides act in circuits relevant to the caste difference: *sNPF* couples nutritional state to behavior in mushroom body memory and hunger-dependent foraging (Knapek et al. 2013; Johard et al. 2008; Lee, You, et al. 2004; Tsao et al. 2018; Silva et al. 2025; Root et al. 2011; Bestea et al. 2022), and tachykinin, expressed in the optic lobes and mushroom bodies (Takeuchi et al. 2004), modulates sensory gain (Nässel et al. 2019; Ignell et al. 2009; Ko et al. 2015).

Most variation between queen and worker brains was associated with shifts in gene expression within particular cell types rather than changes in cell type composition. Worker-biased gene expression in the mushroom bodies implicated processes associated with foraging in honey bees, an energetically demanding task that depends on spatial navigation and reward processing. Workers in our experiment maintained these signatures but did not forage, suggesting that caste differentiation may establish part of the molecular machinery that workers later recruit for foraging. Glia showed the broadest divergence in gene expression and accounted for most replicated differences in co-expression program usage, with a prominent contribution from metabolic functions. The queen bias of *path*-like, an amino acid transporter of the SLC36 family, across all four glial subtypes points to nutrient sensing as one candidate process. In fruit flies, the related SLC36 transporter *path* is highly expressed in surface and cortex glia, and glial expression helps protect the larval brain under nutrient restriction (Feng et al. 2020; Contreras and Sierralta 2022). The insect blood–brain barrier (BBB), formed by perineurial and subperineurial glia, provides a precedent for such regulation at the interface between the brain and circulation (Limmer et al. 2014). In ants, the BBB regulates juvenile hormone access to the brain and contributes to behavioral differences between subcastes (Ju et al. 2023), and changes in juvenile hormone binding and transport proteins, one expressed mainly in subperineurial glia, have been linked to social evolution in sweat bees (Jones et al. 2023). Together, these findings suggest that caste-based glial programs tune how the brain senses and responds to circulating factors, with the BBB as one potential regulatory site.

Most cell atlases have been built through large community efforts, including the Fly and Mosquito Cell Atlases, and the brain atlases of the mouse and marmoset (Li, Janssens, et al. 2022; Goldman, DeFoe, Qi, et al. 2025; Yao, Velthoven, et al. 2023; Krienen et al. 2023). Our bumble bee atlas was constructed at a much smaller scale. The small size of insect brains makes this approach possible because a complete series of sections fits within the capture area of a single spatial transcriptomics experiment. The workflow, which included genome assembly and annotation, construction of snRNA-seq reference libraries, development of a targeted spatial panel, and label transfer onto reconstructed spatial volumes, can be adopted by small teams interested in developing similar reference atlases, including species that currently lack genetic tools or established cell type references. All code associated with this project is freely available, enabling other groups to adapt this workflow to their own needs. The development of this atlas can also provide novel cell type markers and candidate genes and neuroanatomical regions for future experimental needs. Such a resource can accelerate the development of new tools and experimental approaches, particularly for non-model organisms.

## Methods

### Bumble bee husbandry and collections

#### Husbandry for spatial transcriptomics, spatial MALDI, and single-nucleus RNA-Sequencing

Queenright *Bombus impatiens* colonies (Koppert Biological Systems Inc., Howell, MI USA) were kept in acrylic cages in a dark incubator under constant climate control (29^◦^C, 60% relative humidity [RH]). Colonies were fed freshly ground pollen (Swarmbustin’ Honey, Chester County, PA USA) and nectar substitute *ad libitum*. Recently eclosed adult bees (“callows”, approximately 1–12 hours old) were identified under red light, which bees cannot see (Peitsch et al. 1992; Skorupski and Chittka 2010), as having a wet, shiny appearance and walking sluggishly compared with nestmates. Callows were paint-marked with a dot of silver paint (Testors, Rockford, IL USA), and the queen was marked at the same time for consistency. Aside from routine feedings, colonies were then left undisturbed for 10 days, after which queens and workers were fresh-frozen for spatial transcriptomics and spatial MALDI or flash-frozen for single-nucleus RNA sequencing. Workers were therefore approximately 10 days post-eclosion at collection. Each queen was the mated foundress of her commercially supplied colony. At the time of collection, newly laid eggs were identified in each experimental colony, and ovary dissection confirmed mature, ready-to-lay oocytes in queens and undeveloped or threadlike ovaries in workers. These features confirmed that we sampled from each colony a healthy, laying queen and a group of cooperative, reproductively suppressed workers.

For spatial transcriptomics and spatial MALDI, a vial of isopentane was chilled in a bucket of dry ice at least 30 min prior to starting dissections. Live bees were rapidly decapitated and the head was submerged in ice-cold PBS for brain dissection. Whole brains were transferred to a drop of Tissue-Tek^®^ Optimum Cutting Temperature (OCT; Sakura Finetek, Torrance, CA USA) for Xenium or M-1 Embedding Matrix (Epredia, Portsmouth, NH, USA) for MALDI in a labeled cryomold. After positioning the brain with the dorsal surface facing downward, more OCT or M-1 was added and the mold was frozen in dry-ice-chilled isopentane. Cryomolds were stored in airtight 50 ml conical tubes at −80 ^◦^C until further processing.

#### Husbandry for genome sequencing and assembly

For DNA sequencing and chromatin conformation analysis, male bumble bees, which are haploid, were removed from their natal colonies and placed in small, empty cages in a dark incubator (29^◦^C, 60% RH). Bees were starved for ∼24 hr, as a sequencing pilot analysis showed a strong contaminating effect of recently consumed pollen on genome sequencing data, and flash-frozen in liquid nitrogen at the end of this period. To capture workers across a variety of ages for isoform sequencing (Iso-Seq), two pools of five randomly collected bumble bee workers were flash-frozen.

### Tissue processing

#### Spatial transcriptomics

Cryomolds containing brains embedded in OCT or M-1 medium were equilibrated for one hour in a CM3050S cryostat (Leica Biosystems, Nussloch, Germany) held at −18^◦^C (specimen head set to −16^◦^C) for Xenium or −14^◦^C (specimen head set to −12^◦^C) for MALDI, in a low-humidity room. We serially sectioned each brain at 10 µm using low-profile Infinity microtome blades (C.L. Sturkey, Lebanon, PA, USA) with the blade angle set to 2.5 degrees. Frozen cryosections were collected along the anterior–posterior axis of the brain via thaw-mounting onto the capture area of a Xenium slide or a MALDI IntelliSlide. Each brain was cryosectioned onto two Xenium slides or two IntelliSlides that were transferred to a slide mailer and stored at −80 ^◦^C until further processing.

Before processing for Xenium analysis, slides were removed from the freezer and placed on a 10x Genomics Xenium thermocycler adapter warmed to 37 ^◦^C for 1 min. Slides were then incubated in room-temperature PBS with 3.7% formaldehyde. We then proceeded to follow the remaining steps of the “Xenium *In Situ* for Fresh Frozen Tissues – Fixation & Permeabilization” protocol (CG000581). Next, we followed the “Xenium In Situ Gene Expression with Cell Segmentation Staining User Guide” (CG000749) to perform probe hybridization, washing, ligation, amplification, and cell segmentation. We then ran our slides on the Xenium Analyzer according to the “Xenium Analyzer User Guide” (CG000584), and automated analysis was performed on the instrument (instrument software 3.4.1.0; analysis software xenium-3.3.0.1).

#### Spatial MALDI

IntelliSlides containing queen and worker cryosections were washed twice for 10 s in 70% ethanol, followed by one 10 s wash in 95% ethanol with a 30 s drying time between each wash step. Slides were then desiccated in a vacuum desiccator for 15 min prior to MALDI matrix application. The MALDI matrix was 10 mg/mL *α*-cyano-4-hydroxycinnamic acid and was applied using an M5 sprayer (HTX Technologies, Chapel Hill, NC, USA). MALDI imaging data were acquired on a timsTOF fleX (Bruker, Billerica, MA, USA) in positive ion mode at a 20 µm spatial resolution; the exported spectra span *m/z* 600–2,000 (queen) and 700–2,000 (worker). Each pixel was acquired at 10 kHz repetition rate with 150 laser shots per pixel using a Smart Beam 3D Nd:YAG laser operating at a wavelength of 355 nm.

#### Single-nucleus RNA-Seq

Flash-frozen bees were decapitated, and the brain was dissected in a dry ice/ethanol bath. Using the antennal lobe and lateral mushroom body calyx as landmarks, the optic lobe was removed from each brain. Central brains were pooled by caste and transferred to Sample Dissociation Tubes (10x Genomics) within 24 hr of nuclear extraction. Each trial comprised one two-worker pool and one two-queen pool, with each pool containing one individual from each of the same two colonies. Thus, queen and worker pools were matched for colony composition within each trial, and three central brain trials were performed. Remaining optic lobes from six queens and six workers were separated by caste and pooled together for a single trial.

We performed nuclear extraction on frozen brains by following the 10x Genomics Chromium Nuclear Isolation protocol (https://www.10xgenomics.com/support/epi-atac/documentation/steps/sample-prep/chromium-nuclei-isolation-kit-sample-prep-user-guide) with some modifications. All centrifugation steps were performed at 4 ^◦^C and each washing step was performed with a swinging-bucket rotor to maximize nuclei recovery.

Briefly, frozen tissue was mechanically dissociated in ice-cold Lysis Buffer and allowed to sit undisturbed on wet ice for 10 min. The resulting suspension was passed through a Nuclei Isolation Column seated in a Collection Tube via centrifugation at 16,000 rcf for 30 s. The suspension was then gently pipette-mixed and spun down for 6 min at 500 rcf in a swinging-bucket centrifuge, after which a pellet was clearly visible in the base of the Collection Tube. The supernatant was removed and the pellet was resuspended in ice-cold Debris Removal Buffer, spun again at 700 rcf for 10 min, and finally washed in 1 ml of Wash and Resuspension Buffer. After the final spindown (500 rcf for 10 min), the supernatant was removed and the pellet was gently resuspended in 30–50 *µ*l of Wash and Resuspension Buffer before moving on to nuclei quantitation.

Nuclear quantitation was performed with an acridine orange/propidium iodide (AO/PI) Live/Dead stain on a K2 Cellometer (Nexcelom Bioscience, Lawrence, MA USA). We confirmed nuclear suspensions did not contain clumps or debris, and that nuclei were generally round and intact. Isolated nuclei were diluted to the recommended range of 700–1200 nuclei/*µ*l before library preparation began.

We generated single-nucleus RNA-seq libraries using the GEM-X Universal 3^′^ Gene Expression v4 4-plex workflow with on-chip multiplexing (OCM; 10x Genomics), following the manufacturer’s instructions. We performed three colony-matched trials per caste for central brain sequencing and a single trial for the optic lobe. Each sample used two distinct OCM barcode sets to target 10,000 nuclei.

Diluted nuclei suspensions were mixed with sample-specific gel beads and partitioning reagents on a GEM-X 3^′^ OCM chip and gel bead-in-emulsions (GEMs) were generated on the Chromium X instrument. We then performed barcoded reverse transcription within the GEMs, broke the emulsions, and the resulting cDNA was recovered, amplified, and used to construct an indexed 3’ gene-expression library.

#### Genome sequencing

We used a single frozen male head and thorax from the same bee to prepare Omni-C and DNA libraries, respectively. The head (∼15 mg) was cryomilled (two 30 s milling cycles at 25 Hz) into a fine powder and subjected to the Dovetail Omni-C workflow (Dovetail Genomics, Scotts Valley, California). We followed the manufacturer’s protocol for “Mammalian and Non-mammalian Animal Tissues”, except that we prepared the Nuclease Enzyme Mix at a 1:2 dilution in Nuclease Enzyme Buffer to prevent overdigestion observed in an early pilot trial. We performed a low-coverage sequencing run (2 × 150 bp on a MiSeq Micro [Illumina]) to confirm that our libraries retained substantial long-range intrachromosomal contacts, according to the metrics of the Dovetail Omni-C post-sequencing QC workflow (https://dovetail-analysis.readthedocs.io/en/latest/). Final libraries were sequenced 2 × 150 bp on a NovaSeq SP (Illumina).

From the same male, a high-molecular weight (HMW) DNA extraction was performed on the frozen thorax using the Nanobind PanDNA kit (Pacific Biosciences [PacBio], Menlo Park, CA, USA) and following the PacBio procedure “Extracting HMW DNA from insects using the Nanobind PanDNA kit” (https://www.pacb.com/wp-content/uploads/Procedure-checklist-Extracting-HMW-DNA-from-insects-using-the-Nanobind-PanDNA-kit.pdf). Sample concentration was assessed on a Qubit fluorometer (Invitrogen, Carlsbad, CA, USA) and sequencing was performed on a Revio SMRT Cell (PacBio) to generate HiFi reads.

### Analysis

#### Spatial transcriptomics

We profiled whole brains from one reproductive queen and one colony-matched worker *Bombus impatiens* using serial 10 µm cryosections and the 10x Genomics Xenium In Situ platform (Janesick et al. 2023) with a custom 101-gene panel (BIMP vNP3.1). After preprocessing (Scanpy (Wolf, Angerer, and Theis 2018); cells with ≥ 10 genes detected), we aligned sections in three dimensions (PASTE3 (Raphael Group 2025; Zeira et al. 2022; Liu, Zeira, and Raphael 2023); pairwise optimal transport between adjacent sections, then a rigid rotation and translation per section, with sections spaced 10 µm in *z*). Anatomical regions were outlined by hand in QuPath on every section (Supplementary Methods). We then built a *k*-nearest-neighbor graph on principal components (*k* = 15), and clustered cells (Leiden).

Cell type identity was transferred from the snRNA-seq reference by Tangram2 (Huang et al. 2025), which gives each cell a probability vector over the reference’s 29 fine types; we averaged these vectors over ten fits with different seeds. Each cell’s most probable type under that average was counted within its Leiden cluster, and a cluster took the name of its dominant type (pooled to 17 atlas types, or to a broader group when no single type dominated), or *Mixed* when unresolved at both levels (the *cluster vote*; Supplementary Methods); no anatomical information enters this assignment. Fine types are pooled to eight display groups (Supplementary Fig. S5); the cluster vote resolves five of them (Kenyon cells, optic lobe cells, glia, photoreceptors and *Unknown*, a reference cluster of unresolved identity), shown as seven labels because glia are split into astrocyte-like, perineurial and unresolved glia (Fig. 3A); no cluster is left unresolved. The other groups appear only in the reference, on which the cell type DESeq2 of Fig. 6 is run; the full correspondence is in Supplementary Methods (“Atlas types and groups”). A nonlinear alignment (MOSAIC-Field), not used for any reported result, is in Supplementary Methods and Supplementary Fig. S24.

Because the spatial cohort comprises a single queen and a single worker brain (n = 1 per caste), the sections of each brain are not independent biological replicates (Lazic 2010; Zimmerman, Espeland, and Langefeld 2021). We therefore summarize spatial caste contrasts as descriptive effect sizes, without caste-level significance tests: cell type composition (scCODA (Büttner et al. 2021; Heumos et al. 2026) inclusion probabilities and centered log-ratio (CLR) values between the two brains) and per-gene expression (log fold-changes). Within-brain spatial statistics that do not depend on caste replication (e.g. cell type localization such as Kenyon cell versus rest enrichment) are reported normally. All replicated caste-level statistical inference derives from the n = 3 snRNA-seq reference (DESeq2; below).

We assessed biologically replicated caste differential expression in the snRNA-seq reference: for the whole brain, each major cell type and each fine type, ambient-corrected (CellBender) counts were summed per sample within the central brain atlas (three queen and three worker samples of two pooled bees each, trials t1/t2/t3) and tested with DESeq2 (Love, Huber, and Anders 2014) with trial as a blocking term (Wald test, dispersion shrinkage; Benjamini–Hochberg FDR; Fig. 6 and Supplementary Fig. S13; Methods, “Pseudobulk differential expression between castes”). To resolve Kenyon cell heterogeneity beyond the reach of the 101-gene panel, *Large-type* Kenyon cell nuclei from the central brain reference were subclustered (Leiden, resolution 0.05) into three de novo transcriptomic subclusters, independent of the panel, and the partition was validated by clustering two disjoint halves of the nuclei separately (Supplementary Methods). We then tried three ways of projecting reference Kenyon cell populations onto the spatial data with Tangram2. *Renormalization-only* takes the unrestricted, whole-atlas mapping over the 29 reference fine types exactly as run and renormalizes each cell’s probability mass among the four named morphological types after the fact, leaving the original 29-way competition intact. *Restricted reclassification* (Fig. 4B) instead restricts the spatial *query* itself, before mapping, to cells inside the hand-annotated Kenyon cell compartments, and reruns Tangram2 with the reference limited to the corresponding five named populations, removing competition from non-Kenyon types directly. The *subcluster projection* (Fig. 4F,G) applies the same restricted design to map the three de novo *Large-type* subclusters, as per-cell probability vectors, onto every cell in the three hand-annotated Kenyon cell compartments, with no cell type gate; Large-type compartment cells are analyzed downstream. The Aitchison (CLR) compositional caste comparison (Aitchison 1982; Aitchison et al. 2000) is computed on that subcluster-projection mapping. Because the units available to that comparison are sections within a single brain per caste, its statistics are reported descriptively (Supplementary Methods). Subcellular transcript localization was characterized with bento-tools (Mah et al. 2024) across 28 of the 32 capture regions (user-defined Xenium imaging regions, up to eight per slide (10x Genomics 2025)) (Supplementary Fig. S19); the five-gene cross-Ripley proximity analysis alone is restricted to two sections per brain (capture region 4 on slide 1; Supplementary Methods). Tachykinin and sNPF were examined by MALDI imaging (timsTOF fleX) on separate brains not used for Xenium, one queen and one worker, i.e. n = 1 per caste (Castro et al. 2025).

#### Spatial caste comparisons

Because the atlas holds one brain per caste, spatial caste comparisons are descriptive. For each annotated region we report effect sizes (log_2_ ratio of mean log-normalized expression, worker/queen, so positive means higher in workers) rather than significance tests. To scale them, we split each brain’s sections into two halves (200 random contiguous-block splits per brain), computed the same per-region log_2_ fold change between the halves, and counted a caste contrast as notable only if its absolute value exceeded the 95th percentile of the absolute within-brain values. Separately, we compared the direction of each contrast with the *n* = 3 snRNA-seq DESeq2 result for the matching cell type (Supplementary Methods).

#### Mapping validation

For gene imputation, we withheld each of the 100 shared genes in turn (pro-corazonin is absent from the optic lobe and combined references), predicted its spatial expression with a separate Tangram run from the remaining genes, and scored predicted against measured patterns by cosine similarity, against the similarity of randomly paired measured genes. We scored cross-modal concordance as the Spearman correlation of mean normalized expression between modalities across genes and within each atlas type, and per gene across atlas types, with agreement on each gene’s top-expressing cell class summarized by Cohen’s *κ*; placement was tested on the cell types whose territory is known independently of this atlas. A classifier trained on reference nuclei with only the panel genes measures how much cell type information the panel carries. Three further tests address the mapping directly. We scored reference-defined Kenyon markers against Kenyon cell versus optic anatomy by AUROC against an abundance-matched null, permuted labels within sections to test whether neighboring cells share transferred labels, and correlated per-modality gene-specificity scores (Yanai’s *τ*) against a wrong-partition null. Parameters and results are in Supplementary Methods.

#### Region prediction

To ask whether local cell type composition predicts anatomical region, we fit multinomial logistic regression models (Pedregosa et al. 2011), restricted to the 458,194 cells assigned to exactly one of seven anatomical regions (lamina, medulla, lobula, Small-type, Large-type, Class II, antennal lobe). The *composition model* used the fraction of each atlas type among a cell’s 20 nearest spatial neighbors; the *geometry model* used the same neighbors’ spacing and their average cell size, nucleus size, transcript count and gene count, with no cell type information, as a control for tissue packing. We also fit composition built from the panel’s own expression clusters, a model on a cell’s own type alone, and a within-section label permutation. Cross-validation used four schemes (five splits, because the cross-brain scheme runs in both directions): leave-section, blocked (contiguous five-section runs held out together (Roberts et al. 2017)), cross-brain, and, for comparison only, an unblocked random split over cells. All but the last held out whole sections, never individual cells. Because region sizes differ by more than an order of magnitude, we report balanced accuracy and macro-*F*_1_ alongside accuracy against a majority-class null. Results, per-region *F*_1_, the fold-wise expression-cluster control and the three-dimensional neighborhood variant are in Supplementary Methods and Supplementary Fig. S12.

### Single-nucleus RNA-Sequencing quality control, clustering and annotation

After alignment with Cell Ranger’s cellranger multi pipeline (v10.0.0) (Zheng et al. 2017) using default settings, single-nucleus RNA-seq libraries from queen and worker central brains (three replicate trials per caste, six samples in three libraries) were processed with CellBender v0.3.0 (Fleming et al. 2023) to remove ambient RNA and call nuclei (learning rate 5 × 10^−5^, 10,000 expected cells, 20,000 droplets included; Supplementary Data 8). Filtered matrices were concatenated in Scanpy v1.11.5, and we removed nuclei with fewer than 200 detected genes and genes detected in fewer than three nuclei. Nuclei with ≥ 2% mitochondrial counts were removed. Within each sample, nuclei more than five median absolute deviations from the median for log1p total counts, log1p genes detected, or percentage of counts in the top 20 genes were removed. Doublets were then scored per sample with Scrublet (scanpy.pp.scrublet, default settings; (Wolock, Lopez, and Klein 2019)), and nuclei with a fixed doublet score threshold of ≥ 0.15 (based on score distributions) were removed.

Counts were then normalized to 10,000 per nucleus and log-transformed. We selected highly variable genes using sample-aware selection, ran PCA on them (50 components, ARPACK; data unscaled), and integrated samples with Harmony (batch key = sample, maximum 15 iterations). A *k*-nearest-neighbor graph was built from the first 20 Harmony dimensions (*k* = 15), embedded with UMAP (default min_dist = 0.5), and clustered with the Leiden algorithm at resolution 0.6. We annotated the resulting 20 clusters with marker genes from the literature (Supplementary Data 9).

The optic lobe library (one queen and one worker sample) was processed in the same way, with the following differences. CellBender was run with default settings (Supplementary Data 8), 1,914 highly variable genes were selected across the two samples, the neighbor graph used the first 15 Harmony dimensions, and clusters were called at Leiden resolution 0.4. With one sample per caste, the Harmony batch key (sample) coincides with caste.

#### Pseudobulk differential expression between castes

For each annotated cell type in the central brain snRNA-seq samples, ambient-corrected (CellBender) UMI counts were summed per sample (caste × trial), giving up to six pseudobulk samples (three trials × two castes). A sample with fewer than 10 nuclei of a cell type was dropped together with the other caste’s sample from the same trial, and a cell type was tested if all three trials remained, which excluded only *Other glia* (its trial 1 queen sample has 8 nuclei). The whole brain and each pooled class (glia, Kenyon cells, projection neurons, other neurons, photoreceptors, hemocytes), whose counts are the sums of their types’ counts, were tested the same way and kept all six samples. Genes with zero counts across all retained samples were removed. Differential expression was tested with PyDESeq2 v0.5.4 (Love, Huber, and Anders 2014; Muzellec et al. 2023) using the design ∼trial + caste. Each trial sequenced its queen and worker nuclei as one library, distinguished by on-chip multiplexing barcodes, so we blocked on trial, which costs two of the four residual degrees of freedom. Wald tests were run for the contrast queen versus worker, and *P* values were adjusted by Benjamini–Hochberg (Benjamini and Hochberg 1995). Genes were called differentially expressed at adjusted *P <* 0.05, with no fold-change threshold. Positive log_2_ fold changes and Wald statistics indicate queen-biased expression. Genes for which DESeq2 returned no adjusted *P* value (independent filtering) were treated as untested. Gene names and descriptions were retrieved from the BIMP v4.3 annotation. Every result shown uses PyDESeq2 v0.5.4 (scripts/caste_de/caste_de_blocked_all.py); an independent v0.5.2 run of the 14 fine types fitted on all six samples, on the same pseudobulk counts, fitted the same genes in each of them, with Wald statistics agreeing at Pearson *r* ≥ 0.9995 (Supplementary Methods).

Four glial types (astrocyte-like, cortex, perineurial, subperineurial) and six neuronal types (five Kenyon cell classes and anterodorsal projection neurons) were analyzed as glia and neurons. *Unknown*, *Other neurons*, *Other glia*, photoreceptors and hemocytes were excluded from lineage-level comparisons. For concordance of caste effects, we computed the Spearman correlation of Wald statistics between each pair of cell types, using genes tested in both cell types with baseMean at or above that cell type’s median in both (at least 500 genes per pair).

#### Gene set enrichment

Gene Ontology (GO) (Ashburner et al. 2000) annotations came from eggNOG-mapper v2.1.12 (Cantalapiedra et al. 2021) on the BIMP v4.3 gene models, whose GO lists are already propagated to parent terms. Gene sets were built from the GO identifiers of all three namespaces and limited to 10–500 genes; term names and namespaces came from the GO ontology file (go-basic.obo, release 2026-07-26), and the restriction to biological-process terms was applied after enrichment, so FDRs are computed across all namespaces. For each of 11 glial, neuronal and *Unknown* types, genes with baseMean > 10 were ranked by Wald statistic, and preranked GSEA (Subramanian et al. 2005) was run with GSEApy v1.2.1 (Fang, Liu, and Peltz 2023) (1,000 permutations, seed 0). Terms with FDR *q <* 0.05 were considered significant. All terms tested in each cell type are in Supplementary Data 7.

#### Gene expression programs (cNMF)

Consensus NMF (cNMF; v1.7.1) (Kotliar et al. 2019) was run jointly on all central brain nuclei except photoreceptors, using the ambient-corrected counts, genes detected in at least 10 nuclei, and the 3,000 most overdispersed genes. We ran cNMF for *k* = 30, 40, 50, 60 and 70. For each *k*, we ran 10 factorizations from different random initializations and clustered the resulting programs without removing any (cNMF’s local density threshold was set to 2.0, above the largest distance between two normalized programs). Reproducibility across runs was quantified by the silhouette score of this clustering (stability), which ranged from 0.81 to 0.83 over *k* = 30–70 and was highest at *k* = 40 and 50 (0.833 and 0.832), while reconstruction error fell steadily with *k*. We used *k* = 50; at *k* = 40, nine program × cell type combinations met the replication rule below, in the same cell types. Program usages were normalized to sum to one per nucleus. For each program and cell type, the caste effect was the mean usage in queens minus workers within each trial, divided by the standard deviation of that program’s usage in the cell type. A program was called caste-associated in a cell type if the effect had the same sign in all three trials, the mean effect was at least 0.5 SD, the weakest trial was at least 0.25 SD, and mean usage in that cell type was at least 2%. Agreement with the differential expression results was measured as the Spearman correlation, across all genes with a Wald statistic in that cell type, between program gene scores and each cell type’s Wald statistics. Programs were labeled by preranked GSEA on gene scores against the GO gene sets above (all three namespaces; 1,000 permutations, seed 0; FDR computed across all terms; Supplementary Data 10), using the biological-process term with the lowest FDR as the label. Programs with no biological-process term at FDR < 0.05 were labeled descriptively from their highest-weight annotated genes (marked ‡).

#### Genome assembly

*Contig assembly*. We removed adapter-contaminated PacBio HiFi reads, and the remaining reads achieved approximately 120× genome coverage based on estimations using the BIMP_2.2 assembly (GCF_000188095.3) (Sadd et al. 2015). We assembled them into primary contigs with hifiasm (Cheng et al. 2021). *Omni-C scaffolding*. We aligned Omni-C reads to the contig assembly, filtered and paired the alignments with the Arima Genomics mapping pipeline, removed duplicates, and scaffolded the contigs with YaHS (Zhou, McCarthy, and Durbin 2023), with and without contig error correction. We inspected both scaffold sets manually in Juicebox (Durand, Robinson, et al. 2016) using the Omni-C contact maps, and selected the assembly generated without contig error correction for curation.

Eighteen chromosome-length scaffolds (ranging 8.6–24.7 Mb) were selected, comprising 26 contigs connected by 8 joins with 100 bp gaps. The reviewed assembly FASTA was generated from the curated Juicebox assembly file.

*Contamination screening*. We mapped HiFi reads to the reviewed assembly to estimate per-sequence coverage, searched 250 kb chunks of the assembly against NCBI nt and UniProt, and combined the hits, HiFi coverage and BUSCO results in BlobToolKit. All chromosomes were assigned to *Bombus* and retained. Tool versions, parameters and the BUSCO assessment of the final assembly are in the Supplementary Methods.

#### Genome annotation

EGAPx (v0.4.0-alpha) (National Center for Biotechnology Information 2025) was run with default parameters using 37 paired-end short-read RNA-seq samples and two PacBio Iso-Seq full-length non-concatemer (FLNC) read sets. Of the RNA-seq samples, 24 were obtained from the NCBI SRA and 13 were generated in-house; all RNA-seq reads were adapter- and quality-trimmed prior to annotation. RNA-seq datasets included brain, fat body, and other tissue samples from queens and workers, representing a diversity of adult and immature stages and conditions (Supplementary Data 11).

The Iso-Seq data comprised two FLNC read sets generated in-house from the two worker pools described under *Husbandry for genome sequencing and assembly* (Supplementary Data 12). The EGAPx annotation resulted in 10,994 genes with a BUSCO (v6.0.0, (Simão et al. 2015)) score of 99.0% using the Hymenoptera odb12 database (Tegenfeldt et al. 2025).

### Statistics and reproducibility

The spatial atlas and MALDI imaging each have one animal per caste, and the optic lobe snRNA-seq one pooled sample (six animals) per caste, so we report their caste contrasts as effect sizes without tests. Caste-level tests use the central brain snRNA-seq reference of three queen and three worker samples (two pooled bees each) (pseudobulk DESeq2 with Benjamini–Hochberg correction, FDR < 0.05). Random seeds are fixed in the code and, for the mapping and resampling analyses, given in the Supplementary Methods.

### Software and data availability

We ran every analysis in Python 3.12, except snRNA-seq quality control and clustering, cNMF and GSEA (Python 3.10) and Bento (Python 3.11), with packages listed in the Supplementary Methods. Full protocols, parameters, reagent details, and software versions are in **Supplementary Methods**. Further tables give caste differential expression in pooled glia (Supplementary Data 13), marker genes of each cell type (Supplementary Data 14) and region (Supplementary Data 15 and 16), and regional queen–worker comparisons (Supplementary Data 17 and 18).

### Use of AI tools

We used a large language model-based coding assistant to assist in writing and debugging analysis code and to proofread the manuscript. The authors designed the study and the analyses, verified all outputs, and wrote the manuscript.

## Data availability

Raw and processed sequencing data will be deposited at the Gene Expression Omnibus and released on publication. The BIMP_genome_v4 assembly and annotation will be deposited at NCBI. The MALDI imaging data, which GEO does not accept, will be deposited at Zenodo. The aligned atlas is browsable as an interactive three-dimensional viewer at https://kocherlab.github.io/bombus-impatiens-brain-atlas/, which renders all 1.3 million spatially registered cells in the browser and allows direct inspection of anatomical labels, cell type assignments, and per-gene expression.

## Code availability

All analysis code, pipelines, and figure-generating scripts are available at https://github.com/kocherlab/bombus-impatiens-brain-atlas. The leave-one-out gene-imputation scores were computed with Tangram2 commit 0af3056, the same commit used for the cell type mapping (Supplementary Methods).

## Acknowledgements

This work was supported by the Howard Hughes Medical Institute, the David and Lucile Packard Foundation, and the National Institute of General Medical Sciences (DP2GM137424 and R35GM161734) to S.D.K. S.D.K. is an HHMI Freeman Hrabowski Scholar. I.M.T. is supported by the Lewis-Sigler Scholars Program at Princeton University. T.L.K. was supported by a fellowship from the Independent Research Fund Denmark (3102-00006B). X.L. and B.J.R. were supported by NCI grant U24CA248453. H.Z. was supported by the Schmidt DataX Fund at Princeton University, made possible through a major gift from the Schmidt Futures Foundation. We also thank Jennifer Miller, Julia Good, and Dr. Wei Wang of the Lewis-Sigler Institute Genomics Core at Princeton University for assistance in preparing samples to be run on the Xenium Analyzer and for the preparation and sequencing of single-nucleus RNA-seq libraries. This study was supported in part by the Lewis-Sigler Institute for Integrative Genomics at Princeton University. The work reported in this paper was generated using the Princeton Research Computing resources at Princeton University, a consortium of groups led by the Princeton Institute for Computational Science and Engineering (PICSciE) and Office of Information Technology’s Research Computing.

## Competing interests

D.C.C. is an employee of Bruker Scientific LLC, which manufactures the timsTOF fleX instrument used for MALDI imaging. The other authors declare no competing interests.

## Authors’ contributions

I.M.T., S.W.W. and S.D.K. conceptualized the project; I.M.T. and S.W.W. contributed equally. I.M.T. performed tissue collection for the spatial analyses, and I.M.T. and F.E.C. performed bumble bee collections for single-nucleus RNA-seq experiments. D.C.C. performed MALDI imaging and preliminary analyses, with contributions from C.J.K. S.W.W. performed spatial analyses and developed the computational pipeline and the web atlas; I.M.T. and S.W.W. analyzed the single-nucleus RNA-seq data. A.E.W. assembled and annotated the genome, with contributions from C.J.K., S.R.R., and I.M.T. S.W.W., E.B. and S.Z.G.L. annotated brain regions. X.L., H.Z. and B.J.R. contributed to the spatial alignment (PASTE3 and MOSAICField). T.L.K. and H.S.-H. identified and annotated neuropeptide-encoding genes; S.W.W. drafted the initial manuscript, and all authors reviewed and edited it. S.D.K. supervised the project and acquired funding. All authors contributed to the interpretation of the results and approved the publication.

## Supplementary Information

*Unless a caption says otherwise, every spatial queen–worker comparison below is descriptive: the spatial cohort is one brain per caste (Results, Methods), so slices are within-brain sections rather than biological replicates, and any P-value shown indexes within-brain consistency, not a caste-level test. Captions mark this as (descriptive, n* = 1/*caste) rather than restating the rule*.

### Supplementary Figures

**Figure S1.**
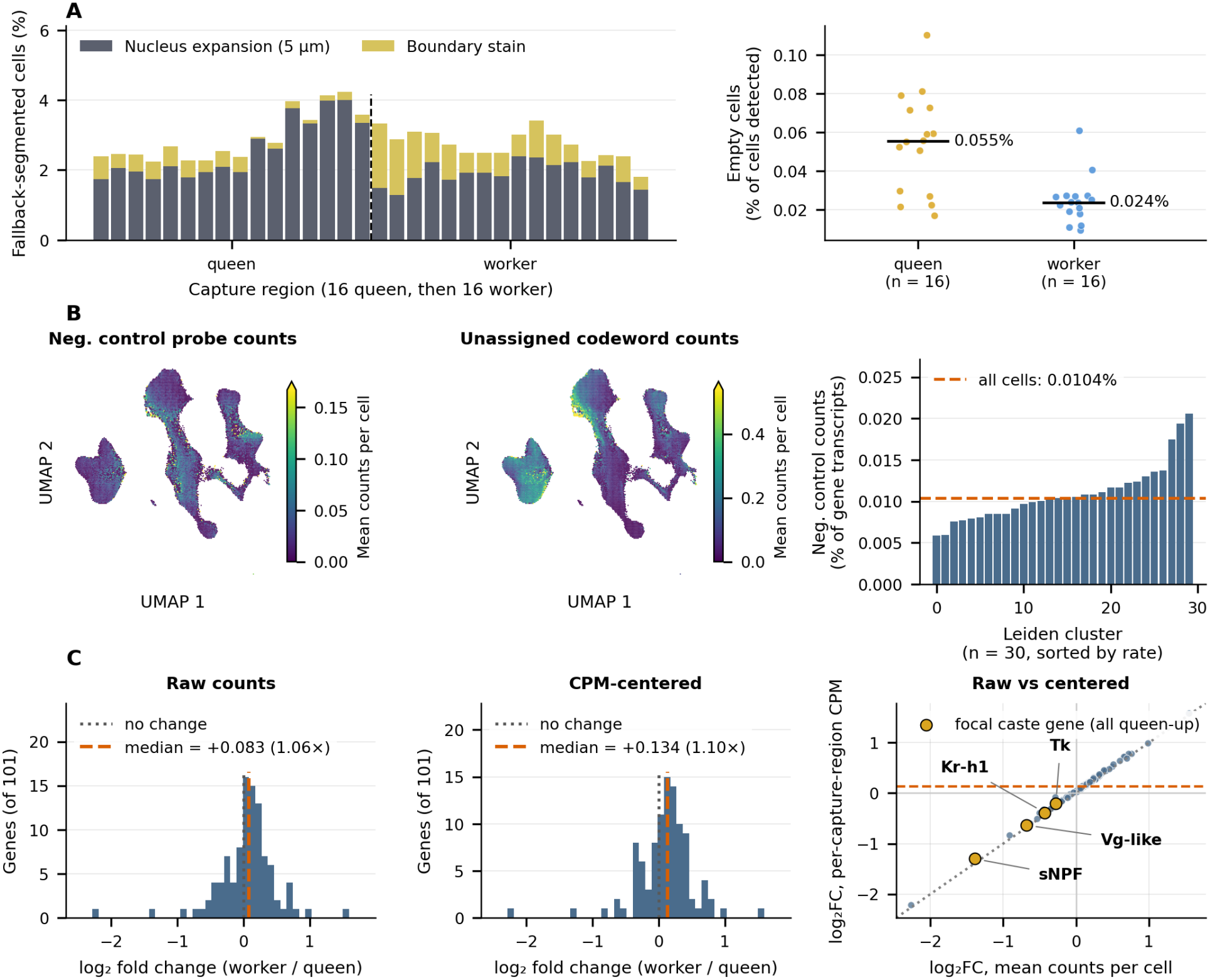
Xenium quality control: segmentation, control signal, and the caste–run confound. Per-capture-region run metrics are in Supplementary Data 2. (**A**) Cells segmented by a fallback (nucleus expansion or boundary stain) and empty cells, per capture region; the interior-stain step (18S and the *α*SMA/Vimentin protein stain) segments 95.8–98.2% of cells per region. (**B**) Negative-control probe and unassigned-codeword counts per cell on the UMAP, and per Leiden cluster the negative-control probe and negative-control codeword counts of cell-assigned transcripts as a share of the same cells’ gene transcripts (0.0104% of gene transcripts overall, 0.0059–0.0206% across clusters with non-zero counts). This in-cell ratio is computed from cell counts, not the per-region adjusted negative-control probe rate of Supplementary Data 2. (**C**) Per-gene log_2_FC (worker/queen) on pooled raw counts and after per-capture-region CPM centering: a worker-up tilt (median log_2_FC = +0.083, 67/101 genes worker-up) grows to +0.134 after centering (70/101), so it is compositional, not library size, and effects below ∼0.13 log_2_FC on this scale should not be claimed alone. The focal genes move against the tilt (*sNPF* −1.390, *Vg-like* −0.681, *Kr-h1* −0.430, *Tk* −0.277, all queen-up), so the run offset deflates rather than creates them. Percent of cells expressing leans slightly with the tilt, toward the worker: median queen−worker difference −0.386 pp (43/101 genes queen-higher).

**Figure S2.**
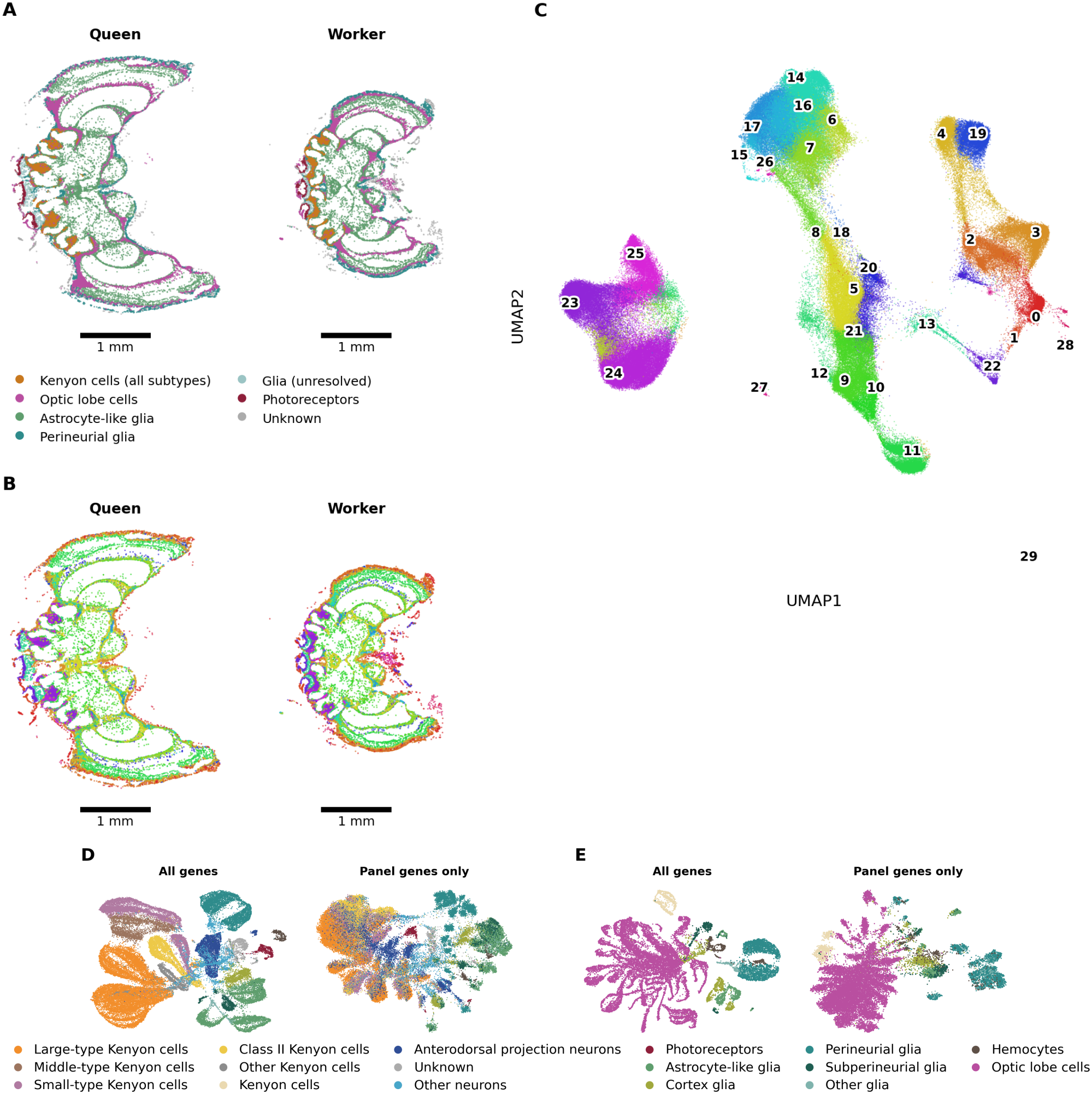
What the 101-gene panel resolves on its own, in the spatial data and in the reference. (**A**) Two mid-brain sections (queen *left*, 24,133 cells; worker *right*, 18,913 cells) colored by the cluster-vote label. Of 30 spatial Leiden clusters, 13 vote *Optic lobe cells*, 10 a glial group (7 astrocyte-like, 2 perineurial, 1 unresolved), 3 Kenyon cells, 3 *Unknown* and 1 photoreceptors; none is undecided (*Mixed*) and none votes other neurons. Scale bars = 1 mm. (**B**) The same sections colored by Leiden cluster (0–29). (**C**) UMAP of the same clusters (1,300,192 cells, 200,000-cell subsample); colors as in **B**, cluster numbers at each cluster’s densest point (cluster 29, the smallest, has few points). (**D**, **E**) Each snRNA-seq reference embedded from all detected genes (*left*) and from panel genes only (*right*), colored by each atlas’s own labels (15 central brain types, 13 optic subclusters pooled to *Optic lobe cells*; union the atlas 17): central brain (**D**; 53,230 nuclei; 10,661 genes vs. 101) and optic lobe (**E**; 20,233 nuclei; 10,481 vs. 100, one panel gene undetected). Only 0.016 (central brain) and 0.028 (optic lobe) of each nucleus’s 15 nearest neighbors survive the reduction, against 0.0003/0.0007 by chance (57×/38×): real signal, but 97–98% of neighborhoods lost. The panel supports cell-*class* inference (Supplementary Fig. S9), not subtype-level embedding fidelity.

**Figure S3.**
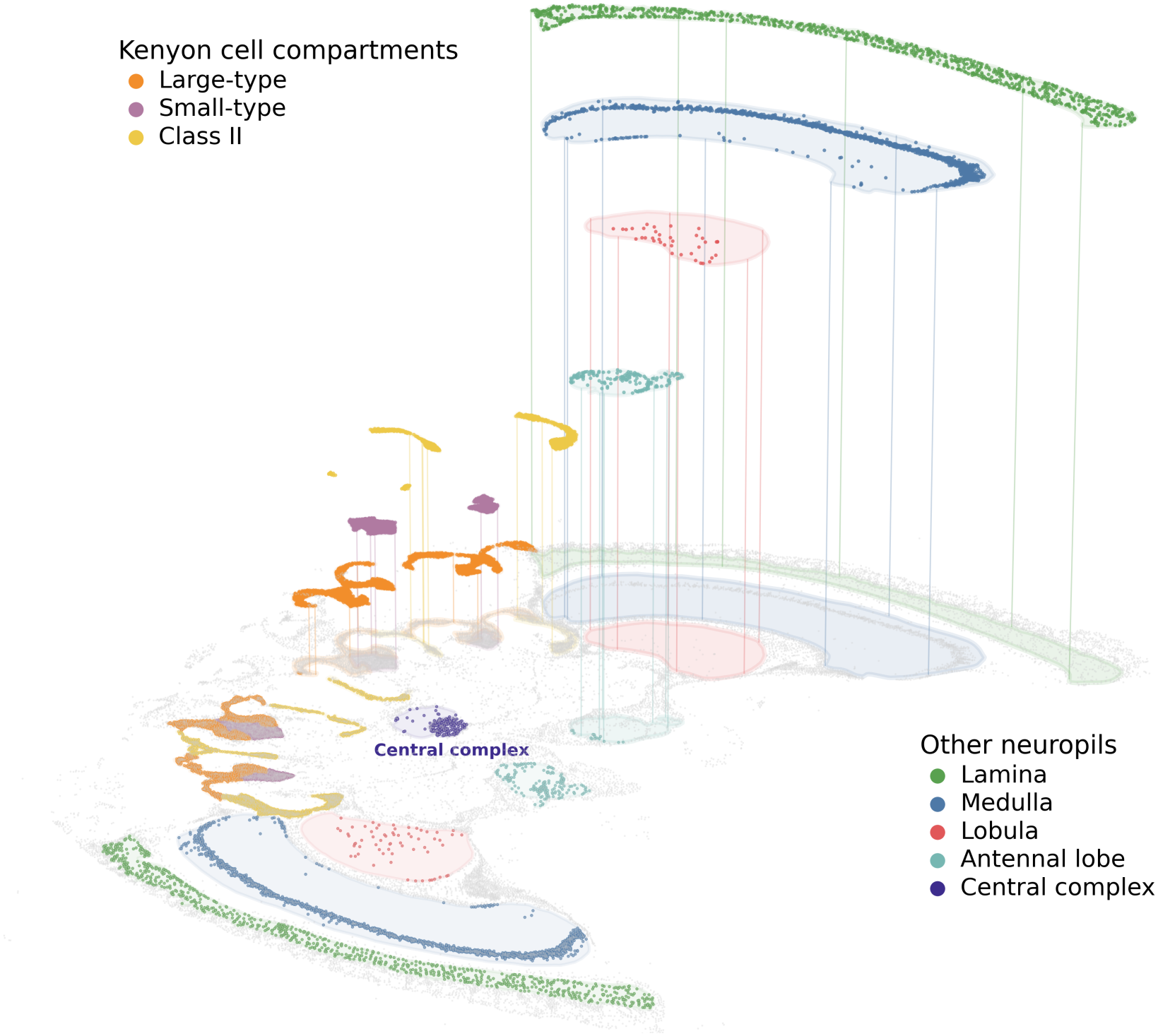
Exploded view of the eight annotated regions in one section. A representative queen coronal section with each hand-drawn region’s cells and outline; paired regions are drawn at their native position, and those of one hemisphere again lifted vertically, joined by connecting lines, so overlapping regions can be told apart. The central complex, on the midline, appears only in the base layer (184 cells). Lamina (green), medulla (blue), lobula (red), Class II (outer compact, yellow), Small-type (inner compact, purple), Large-type (non-compact, orange), antennal lobe (teal), central complex (indigo).

**Figure S4.**
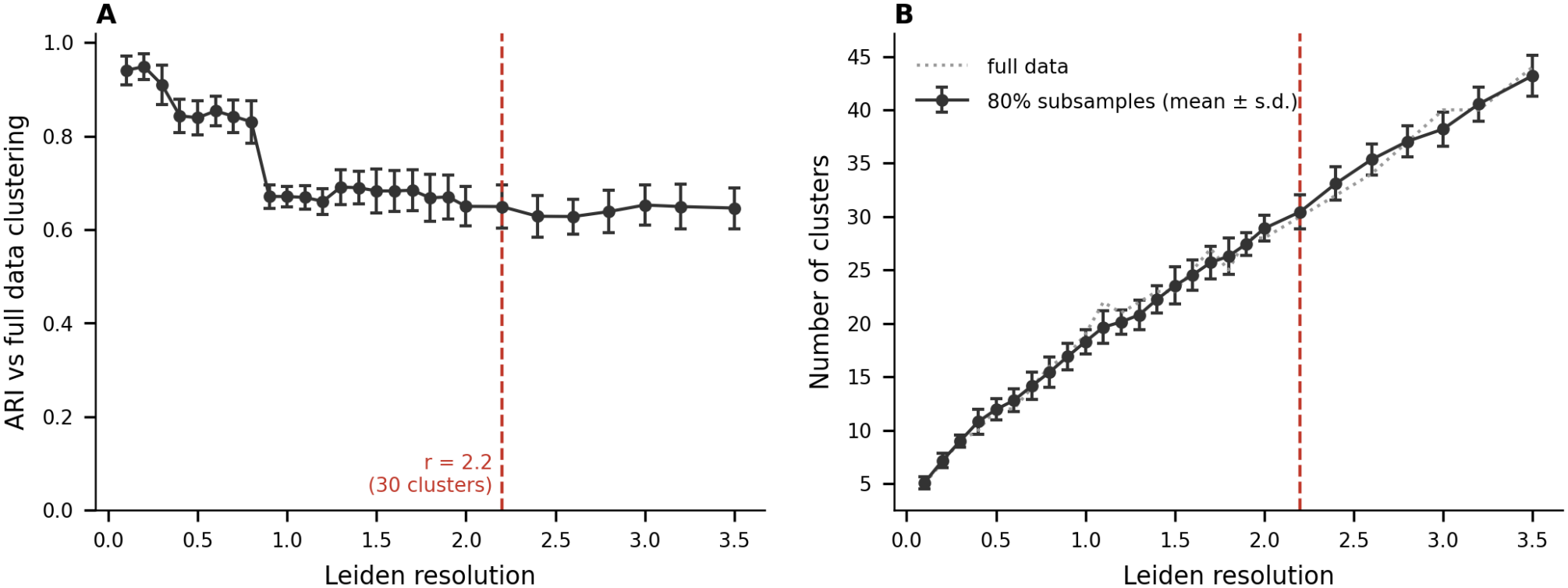
Clustering stability across Leiden resolution under 80% resampling. For each resolution, 20 random subsamples of 80% of the 1,300,192 cells were re-clustered from the principal components onward. (**A**) Adjusted Rand index (ARI) of each subsample clustering against the full-data clustering at the same resolution, on the subsampled cells; mean ± s.d. (**B**) Number of clusters, mean ± s.d., and the full-data count (dotted). Dashed line, the atlas resolution, *r* = 2.2 (30 clusters on the full data). ARI declines from 0.95 at *r* = 0.2 to 0.67 at *r* = 0.9 and stays between 0.63 and 0.69 up to *r* = 3.5; 0.65 ± 0.05 at *r* = 2.2 (Supplementary Methods).

**Figure S5.**
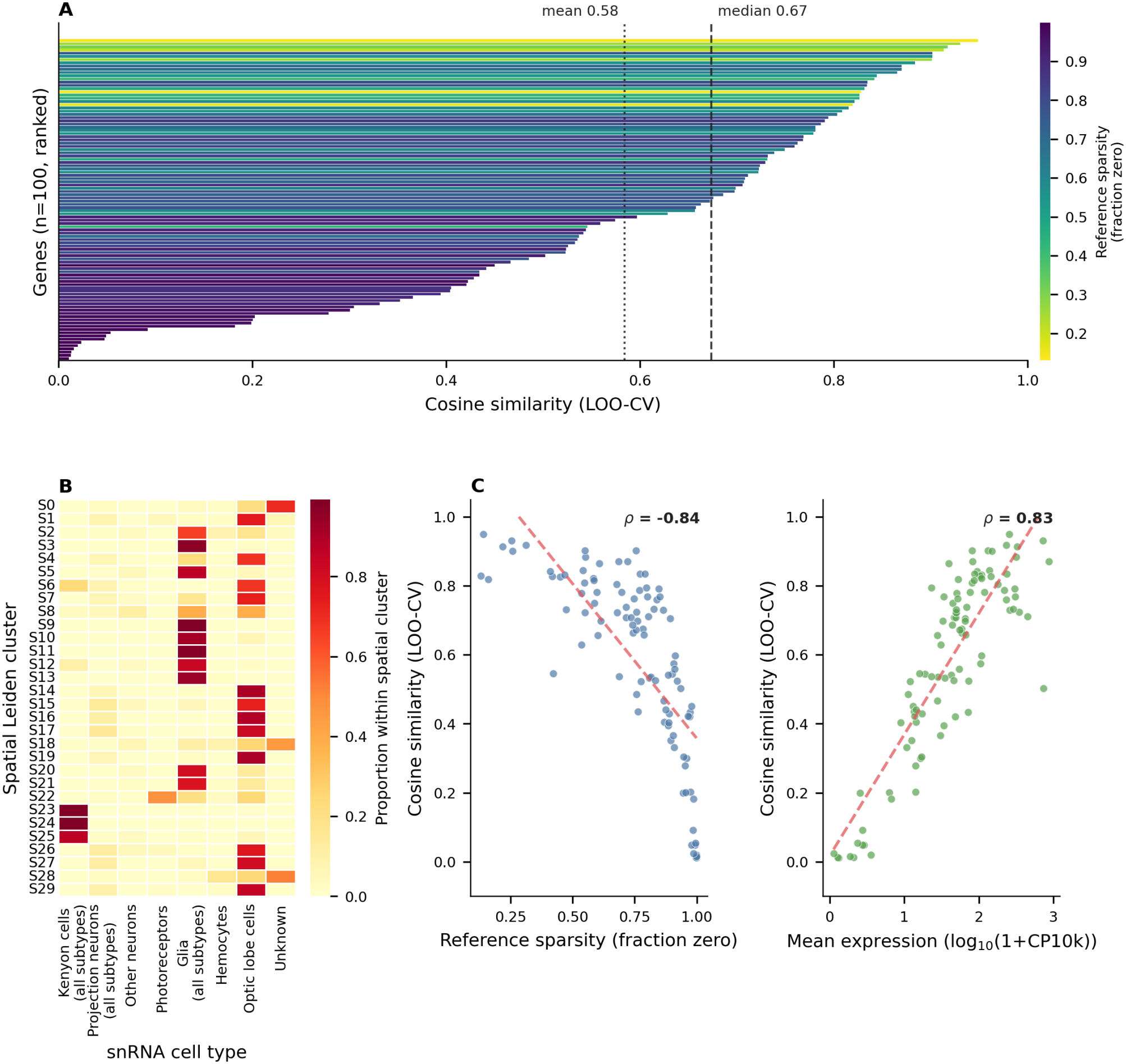
Tangram cell type mapping validation. (**A**) Leave-one-out cross-validation (LOO-CV) of gene imputation: per-gene cosine similarity between predicted and observed spatial expression for the 100 matched panel genes; median 0.67, mean 0.58. Bars are colored by reference sparsity (fraction of zero-count nuclei). (**B**) Fraction of each spatial Leiden cluster’s cells (rows) whose per-cell Tangram label falls in each pooled reference group (columns): the input to the cluster vote (Methods). Rows are all 30 clusters, each holding at least 100 cells. *Photoreceptors* lead one cluster (share 0.48, in row S22), which the vote names *Photoreceptors*. (**C**) LOO-CV cosine similarity vs. reference sparsity (Spearman *ρ* = −0.84) and mean Xenium expression (log_10_(1 +CP10k); *ρ* = 0.83).

**Figure S6.**
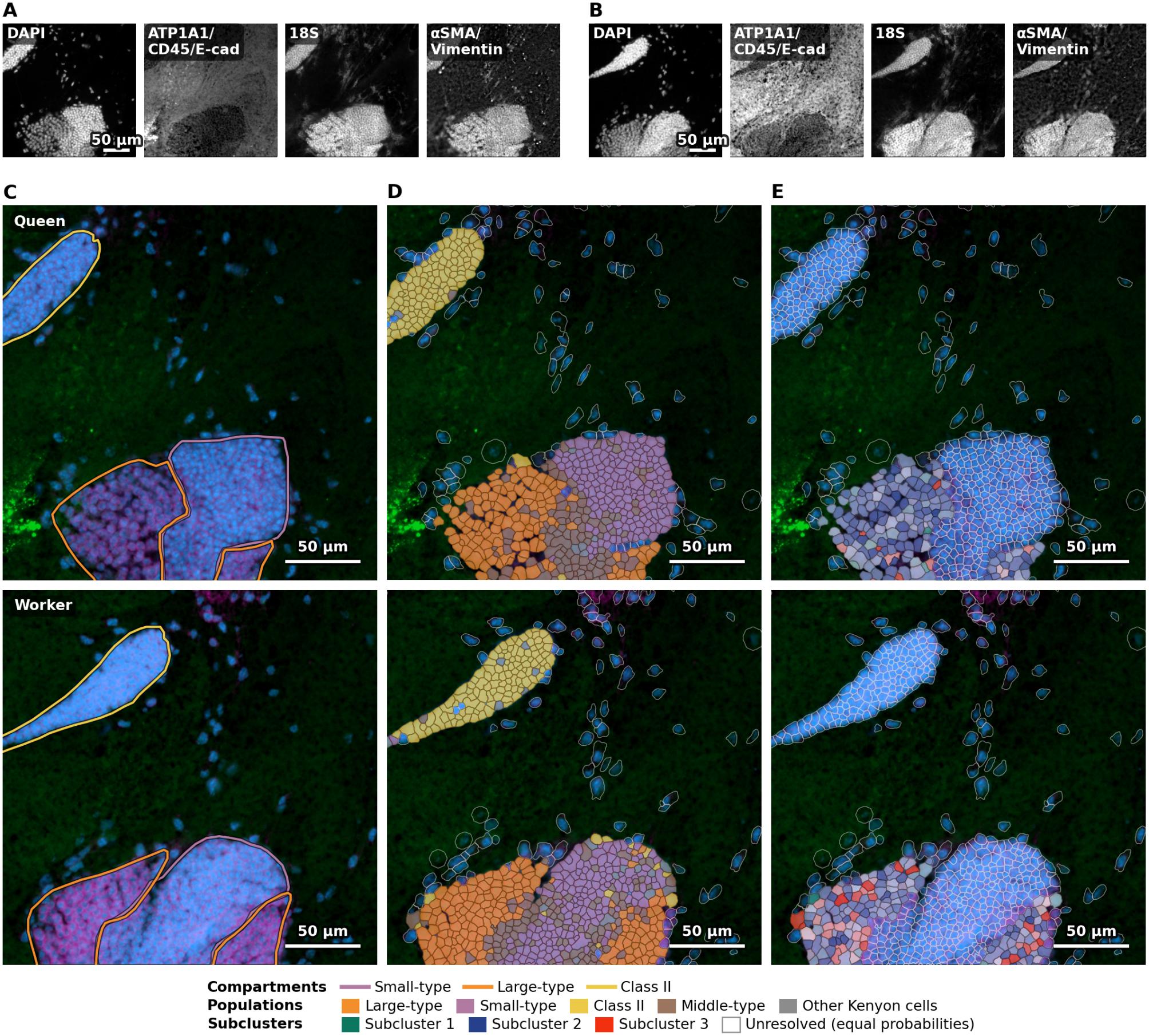
Image channels, Kenyon cell compartments and populations in the fields of Fig. 2B. (**A**, **B**) Individual image channels of the queen (**A**) and worker (**B**) field: DAPI, the boundary stain (ATP1A1/CD45/E-cadherin), 18S, and the interior protein stain (*α*SMA/Vimentin); names follow the image metadata. (**C**–**E**) Queen (top) and worker (bottom). (**C**) Hand-drawn Small-type, Large-type and Class II compartment outlines on the multichannel image. (**D**) Kenyon cells filled by population in the restricted reclassification (Methods; palette as in Fig. 4A). (**E**) Large-type compartment cells colored by their subcluster probability blend; white, near-equal probabilities (unresolved). These are Tangram projections, not measured subtype calls; cells without a call in **D**, or outside the Large-type compartment in **E**, are outlined but unfilled. Scale bars = 50 µm.

**Figure S7.**
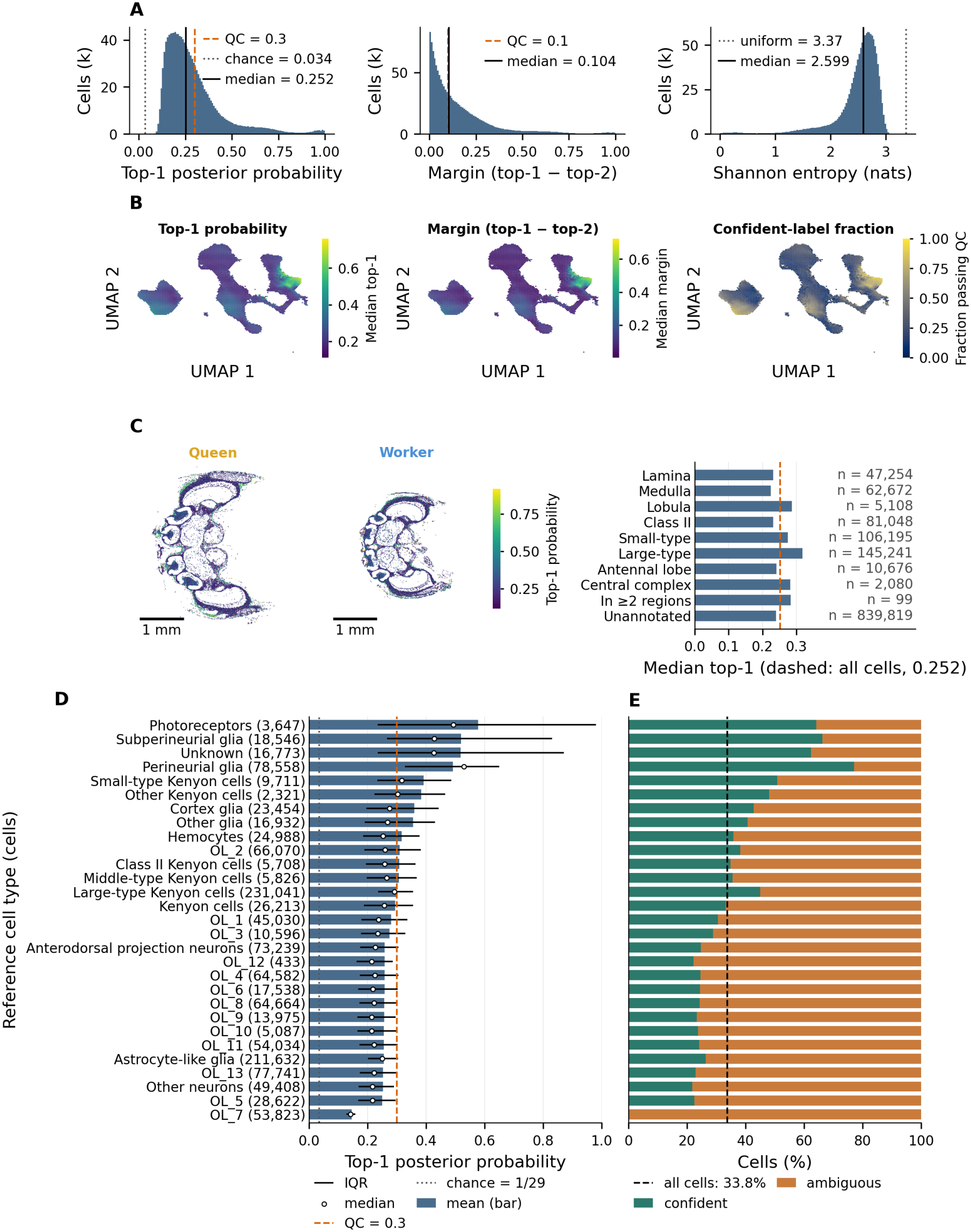
Tangram label-transfer confidence. Mapping from the 29-class reference onto 1,300,192 spatial cells. Per-cell values are means over ten single-seed Tangram fits; the panels draw seed 42. (**A**) Top-1 posterior, top-1−top-2 margin, and Shannon entropy: median top-1 0.244 (chance 1/29 = 0.034), median margin 0.099, median entropy 2.635 nats (max ln(29) = 3.37); seed 42, as annotated in **A** and **C**: 0.252, 0.104 and 2.599. (**B**) Median top-1, margin and confident-label fraction on the UMAP. (**C**) Top-1 probability in the largest section of each brain (queen 28,675 cells, 30.6% confident; worker 20,875 cells, 32.7% confident), and median top-1 by region. Region *n* counts cells inside that one region only (Class II 81,048 here versus 81,061 including cells also inside an overlapping region); the eight regions, the 99 cells inside two overlapping annotations and the unannotated cells partition the 1,300,192 cells exactly. (**D**) Mean (bar), median and interquartile range of top-1 probability per reference type; cells per type in parentheses. (**E**) Fraction passing the confident-label rule (top-1 ≥ 0.3, margin ≥ 0.1) per cell type; 31.3% overall (seed 42, drawn: 33.8%). Per-cell argmax labels are weakly resolved, hence the cluster vote (Methods; Supplementary Fig. S8).

**Figure S8.**
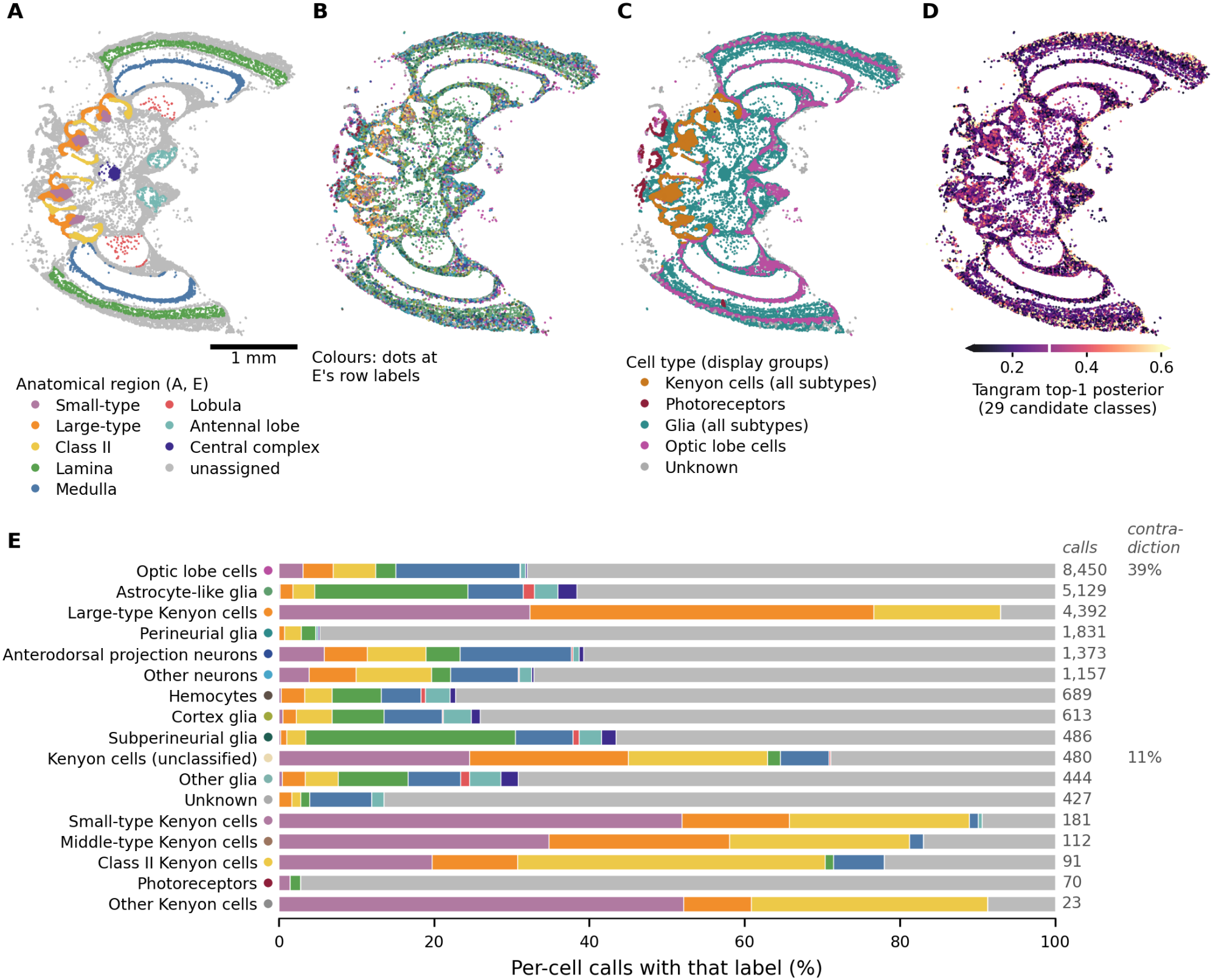
Per-cell Tangram argmax labels versus the cluster vote, on one section. The same 25,948 cells of one representative queen section in every panel. (**A**) The eight annotated regions; 43.1% of the section’s cells fall inside one. (**B**) Raw per-cell argmax labels (atlas types), keyed by the colored dots beside the labels in **E**. (**C**) The cluster vote at display-group resolution (Methods); it calls every cell. 31.7% of cells differ from **B**, 27.5% atlas-wide over 1,300,192 cells (means over ten Tangram seeds; **B**, **D** and **E** show seed 42). (**D**) Per-cell top-1 posterior over 29 reference classes: median 0.238 here, 0.244 atlas-wide; 29.3% of the section’s cells (31.3% atlas-wide) pass the confident-label rule. Color clipped to 0.10–0.60. (**E**) Region of each label’s per-cell calls (labels with ≥30 calls, plus every label drawn in **B**); *unassigned*, outside every traced region. Contradiction rates are printed for the two highest among labels with ≥200 calls, *Optic lobe cells* and *Kenyon cells (unclassified)* (seed 42, drawn: 39.1% and 11.4%, with seed-42 call counts; ten-seed means 40.3% and 10.1%). Of 8,909 *Optic lobe cells* calls, 2,930 are region-assigned and 40.3% sit outside the optic neuropils, an upper bound since tracings follow neuropil, not soma layers. Kenyon cell labels land in a Kenyon cell compartment (ten-seed means): 92.6% *Large-type* (*n* = 4,256), 90.0% *Other Kenyon cells* (*n* = 28), 86.9% *Small-type* (*n* = 187), 81.1% *Middle-type* (*n* = 156), 84.3% *Class II* (*n* = 55), and 65.7% for the reference’s generic *Kenyon cells* entry, never resolved into a named type (*Kenyon cells (unclassified)* in **E**; *n* = 490).

**Figure S9.**
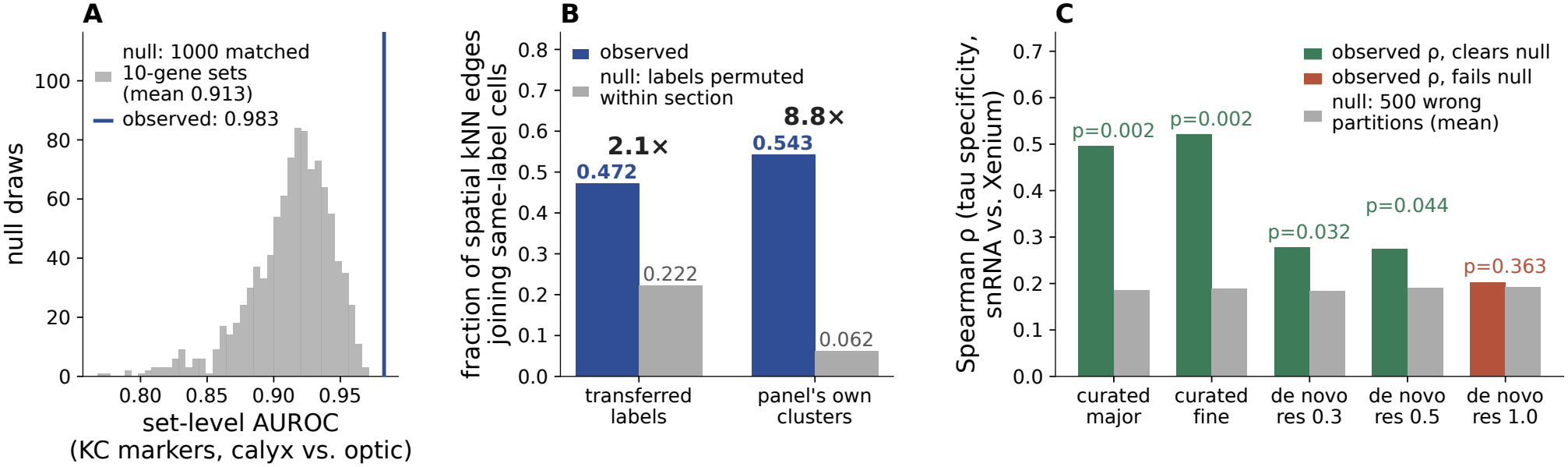
Three tests of whether the spatial atlas recovers the reference’s cell type structure, each against its own null. Per-cell type expression concordance is in Supplementary Fig. S10C; it is optimistic, since Xenium labels are derived from the reference, so it is not repeated here. (**A**) *Anatomy recovery.* Ten Kenyon cell markers separate annotated calyx from optic anatomy at AUROC 0.983, against 1,000 abundance-matched random ten-gene sets (mean 0.913): +0.070 (*P <* 0.001, 1,000 draws), in both brains and all 65 sections (Methods). (**B**) *Spatial organization.* Fraction of 10-NN edges joining same-label cells vs. a within-section permutation (transferred labels: means over ten Tangram seeds; seed 42 drawn): transferred labels 0.461 vs. 0.225 (2.1×), seed 42 drawn at 0.472 vs. 0.222; the panel’s own clusters, an upper reference, 0.543 vs. 0.062 (8.8×); both significant in all 65 sections. (**C**) *Gene specificity.* Cross-modal correlation of Yanai’s *τ* : *ρ* = 0.495 (major) and 0.521 (fine), Δ+ 0.31/+0.33 over null (*P* = 0.002); with unsupervised clusters on both sides it clears the null at res. 0.3 and 0.5 (*ρ* = 0.277 at res. 0.3, *P* = 0.032) but not at 1.0. **A** and **C** use no transferred label. **A** and **C** use the central brain reference only, at cell-*class* resolution; **B** uses the combined central brain and optic lobe reference.

**Figure S10.**
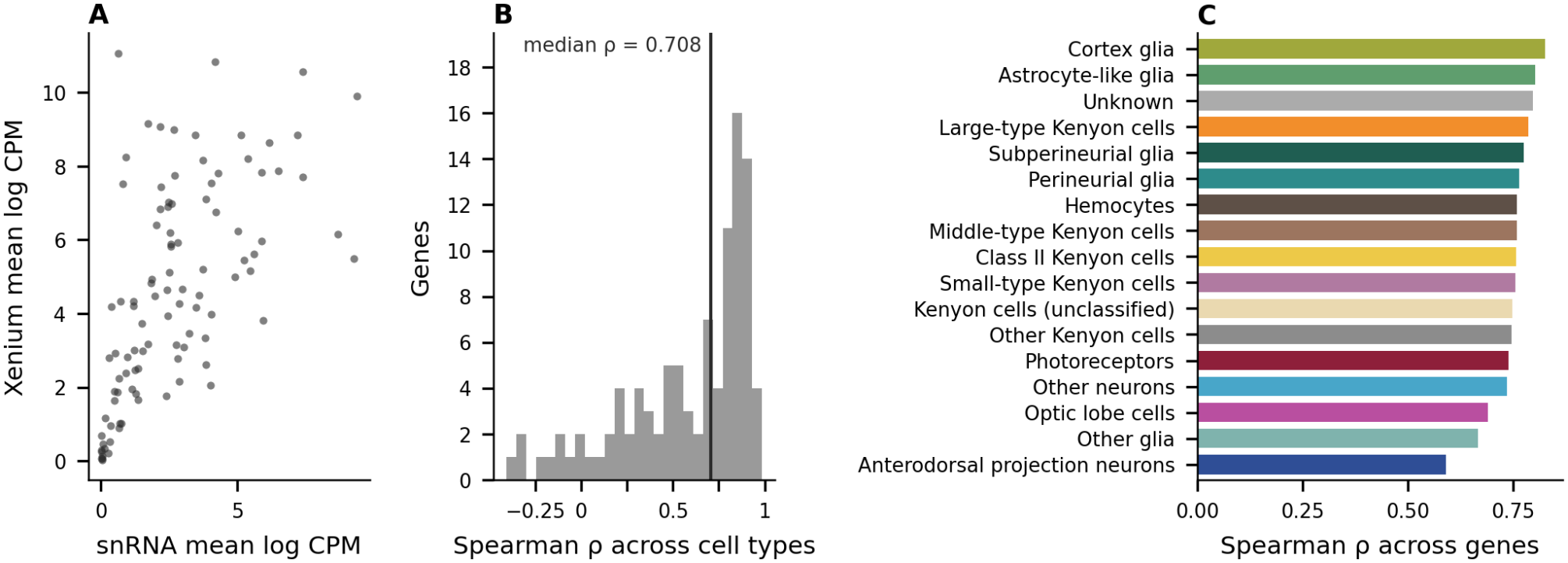
Xenium–snRNA-seq concordance: panel-wide, per gene and per cell type. Per-cell values are means over ten single-seed Tangram fits; the panels draw seed 42. (**A**) Each gene’s mean log CPM, averaged over the 17 atlas types with castes pooled, snRNA-seq vs. Xenium (*ρ* = 0.68, *n* = 100 shared genes); largely carried by transcript abundance. (**B**) Per-gene correlation across cell types over 100 genes; median *ρ* = 0.719 over ten seeds; for the plotted seed 42 the median is 0.708 (line). (**C**) Per-cell type correlation across the 100 panel genes: median *ρ* = 0.751, range 0.588 (anterodorsal projection neurons) to 0.824 (cortex glia), all 17 types significant. 51 of 100 genes agree on the cell class they mark most strongly (47 of 78 among genes with *ρ* ≥ 0.3), against a ≈20.0% chance baseline (Cohen’s *κ* = 0.383). Xenium labels are Tangram-derived from this reference.

**Figure S11.**
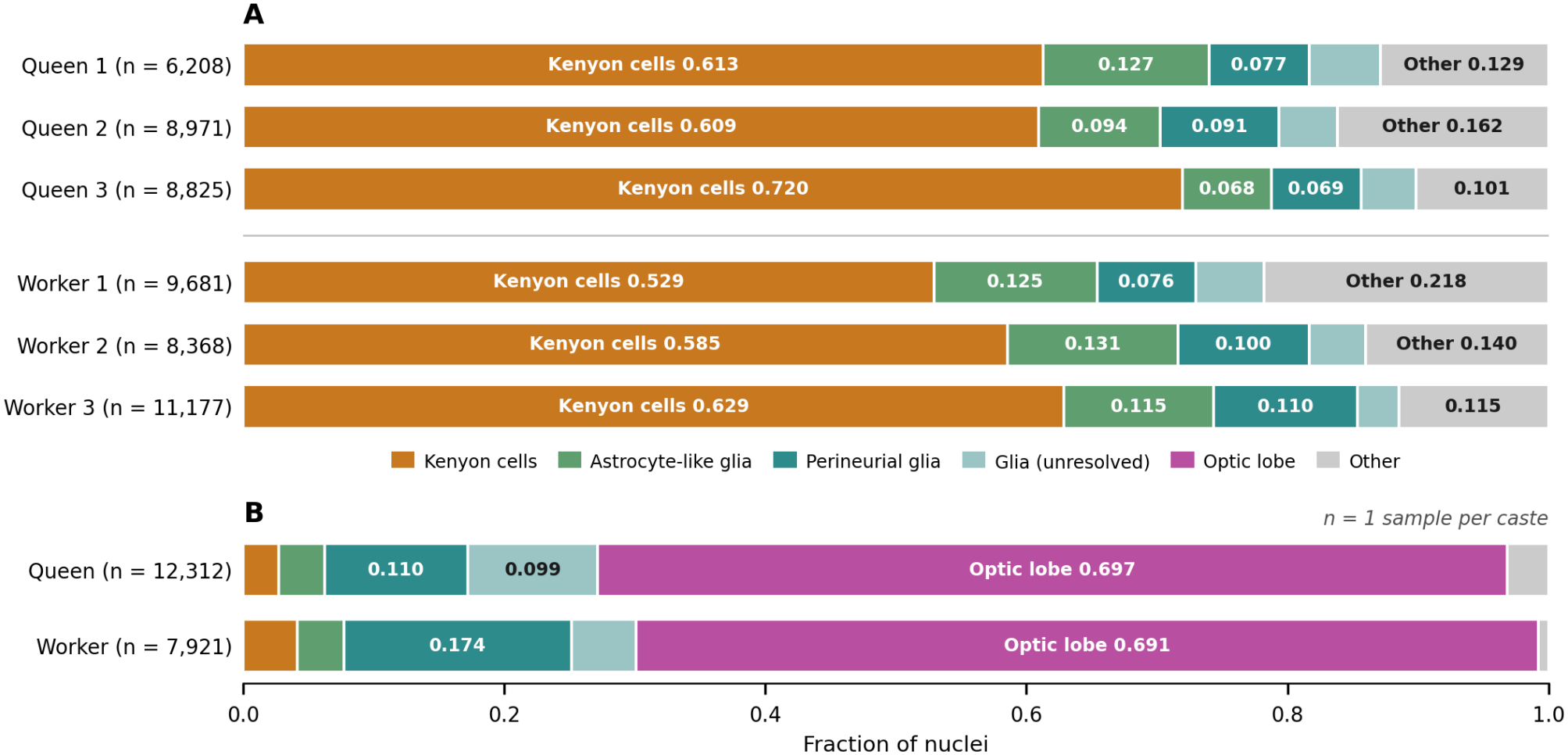
Composition of the snRNA-seq reference by sample. (**A**) Fraction of nuclei per label in each central brain sample (three queen and three worker samples, each pooled from two bees; nuclei per sample in parentheses); labels as in Fig. 3A, except that *Other* here pools *Unknown*, anterodorsal projection neurons, other neurons, photoreceptors and hemocytes; here *Glia (unresolved)* pools cortex, subperineurial and other glia. (**B**) The optic lobe samples, one per caste. Proportions reflect what each dissection contributed, not brain composition, and are not compared with the atlas.

**Figure S12.**
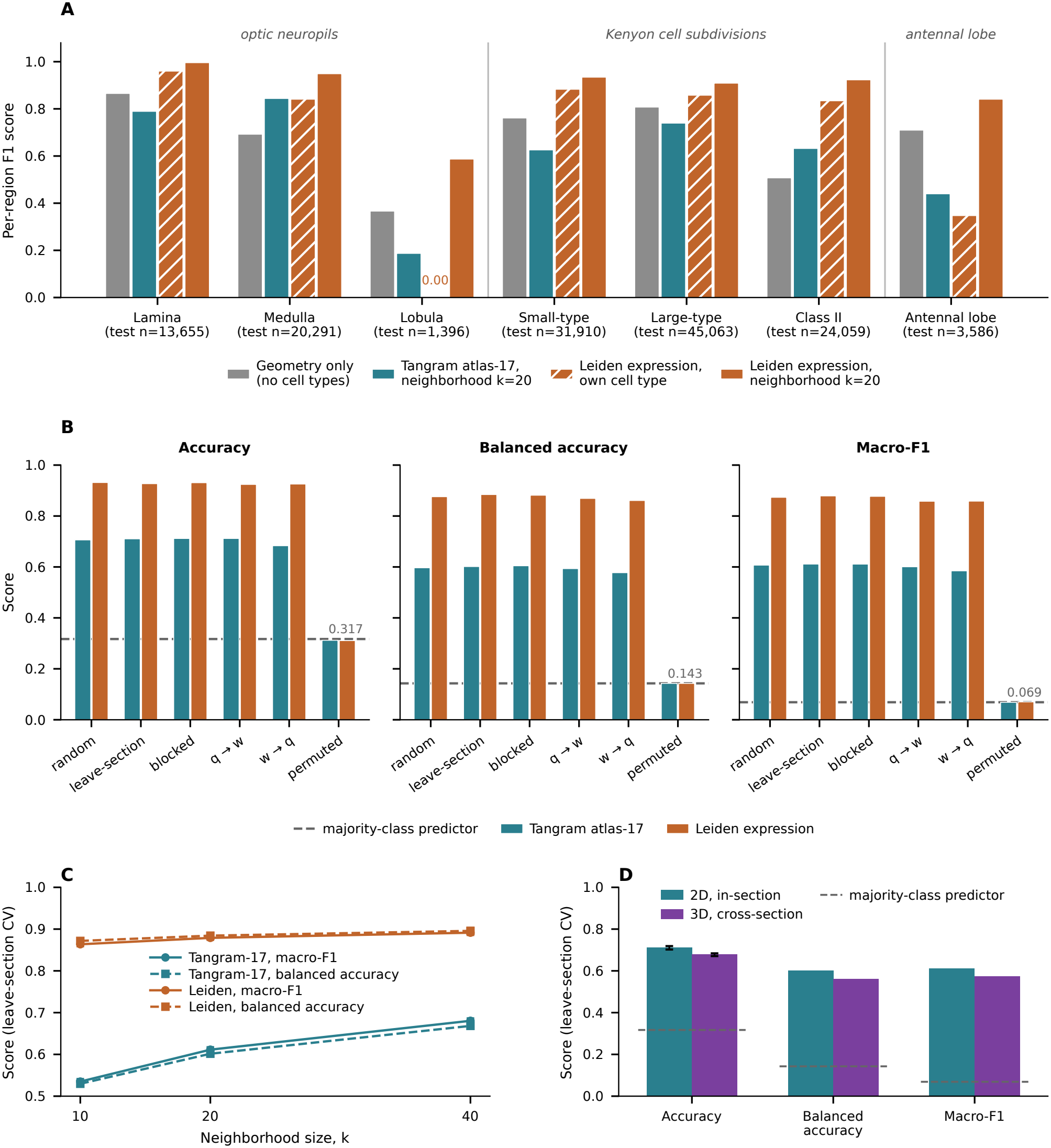
Predicting anatomical region from local cell type composition. Scores are means over ten single-seed Tangram fits. Each cell’s region is predicted from its neighborhood, held out *by section* (Methods), over the 458,194 cells inside exactly one of the seven fitted regions. Regions are imbalanced (Large-type 145,241 cells versus lobula 5,108), so the accuracy null is the majority-class rate of 0.317, not 1/7. (**A**) Per-region F1 (leave-section CV, *k* = 20) for cell type-free geometry, atlas-type neighborhoods, and Leiden clusters (own cell or neighborhood); zero bars are measured *F*_1_ = 0.00, not missing data. (**B**) Accuracy, balanced accuracy and macro-F1 of atlas-type and Leiden neighborhoods (*k* = 20) under random, leave-section, blocked and cross-brain CV (q→w, trained on the queen and tested on the worker; w→q, the reverse), and with cell type labels permuted within sections (mean of leave-section and blocked CV); dashed lines, score of always predicting the majority class, per metric (accuracy 0.317, balanced accuracy 1/7 = 0.143, macro-F1 0.069), drawn the same way in **D**. (**C**) Neighborhood size, *k* = 10, 20, 40. (**D**) 3D neighborhoods from registered adjacent sections score below in-section 2D. Accuracy error bars, s.d. over three cross-validation seeds, averaged over the ten fits. Neighborhood-composition accuracy is 0.710 (**B**, leave-section) and the panel’s own clusters raise accuracy to 0.927; not drawn, a cell’s own type alone gives 0.442, and cell type-free geometry reaches 0.734 and leads on balanced accuracy and macro-F1 (Methods).

**Figure S13.**
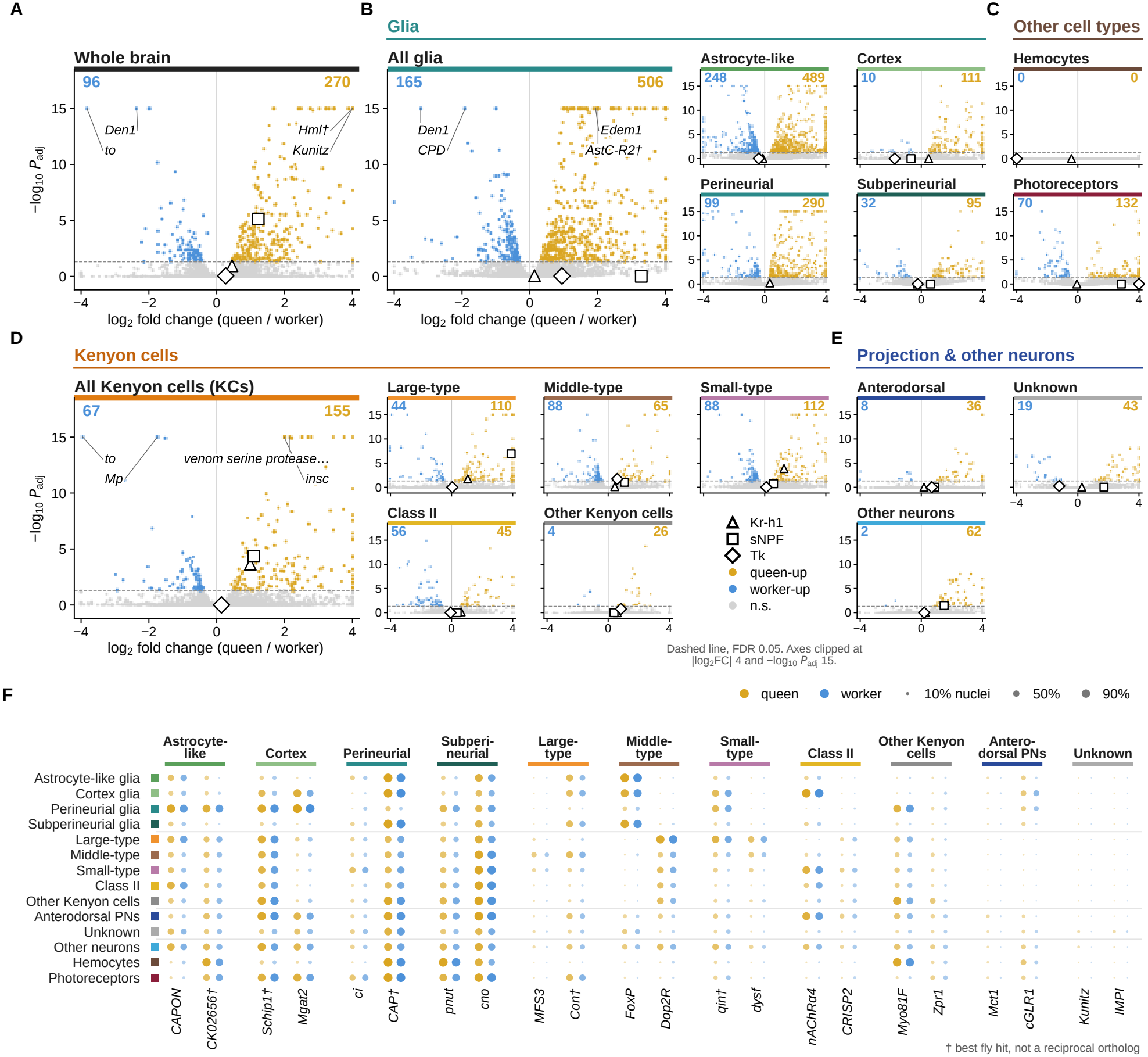
Caste differential expression by cell class and type: volcano plots (snRNA-seq reference, *n* = 3 pooled samples per caste). Pseudobulk DESeq2 per cell type with the design ∼trial + caste, queen vs. worker (positive log_2_FC = higher in queens); Benjamini–Hochberg (Benjamini and Hochberg 1995) FDR < 0.05; gold, queen bias; blue, worker bias; gray, below the FDR line. Numbers in each volcano are worker-biased (left) and queen-biased (right) DEGs. *Kr-h1* triangle, *sNPF* square, *Tk* diamond. Axes clipped at | log_2_ FC| = 4 and − log_10_ *P*_adj_ = 15; small panels share the axes of the large panel in their row. In large panels the two lowest-*P*_adj_ annotated DEGs on each side are labeled. Gene names are *Drosophila* reciprocal-best-hit ortholog symbols, the best non-reciprocal hit (†), or an abbreviation of the NCBI product name (Supplementary Methods). (**A**) Whole brain. (**B**) Glia, pooled and per glial type (*Other glia*, with two complete trial pairs, is not tested; the ten most significant pooled glial genes: Supplementary Data 13). (**C**) Hemocytes and photoreceptors. (**D**) Kenyon cells, pooled (9,291 genes tested; 222 significant at FDR < 0.05: 155 queen-up, 67 worker-up) and per Kenyon cell type. (**E**) Projection neurons (anterodorsal), *Unknown* and other neurons. (**F**) Subtype-specific caste DEGs: for each type in **B**, **D** and **E** except other neurons, the two lowest-*P*_adj_ annotated genes significant in that type but in neither its pooled class nor any other type of the class (for projection neurons and *Unknown*, which have no pooled class, their two lowest-*P*_adj_ annotated genes). Dot area, percentage of nuclei detecting the gene in each cell type, queen (left) and worker (right). The *Kr-h1* effect is significant in Kenyon cells (*P*_adj_ = 2.3 × 10^−4^) and not in the whole brain (*P*_adj_ = 0.11).

**Figure S14.**
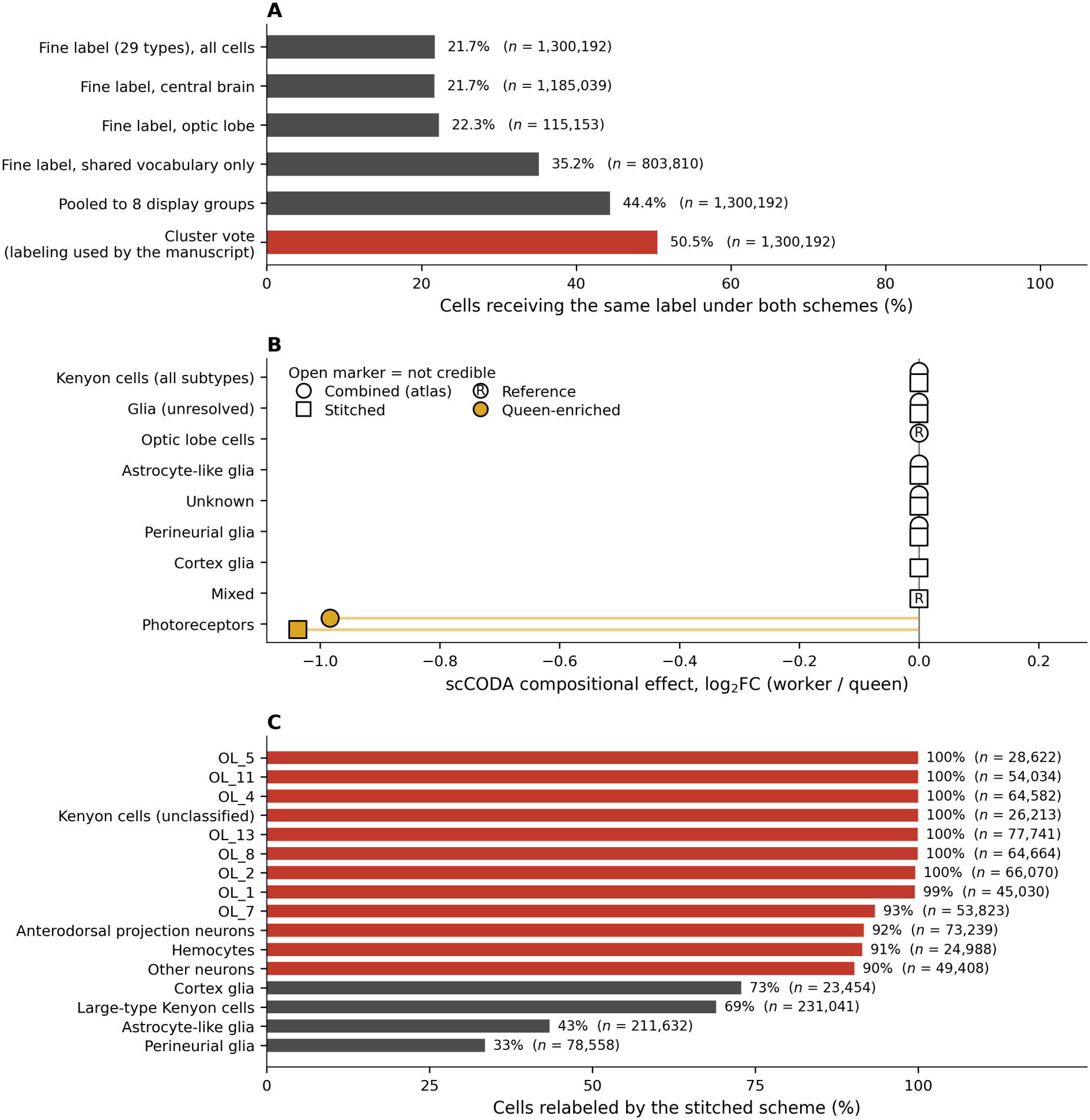
Caste-composition result under two labeling schemes. The **region-stitched** labeling maps the central brain and optic lobe references *separately*, an alternative to the combined-reference **atlas** run used throughout; 1,300,192 cells, 30 queen/35 worker slices (**B** descriptive, *n* = 1/caste). (**A**) Agreement: 20.3% raw 29-type (20.2% central brain, 21.1% optic lobe), 33.3% at the shared-type level, 43.7% display groups, 50.5% for the cluster vote used here (means over ten Tangram seeds; the bars show seed 42: 21.7%, 21.7%, 22.3%, 35.2%, 44.4% and 50.5%). (**B**) scCODA effects (log_2_FC, worker/queen; negative is queen-enriched), the atlas scheme fit on the vote’s seven labels, all drawn (*Glia (unresolved)*, clusters whose glial subtype is undecided); filled, credible at FDR 0.05; open, not credible (one shared placeholder effect size, a property of the package); **R**, reference category. Only photoreceptors are credible, under both schemes (−0.984 atlas, −1.037 stitched; queen-enriched), and no category is credibly worker-enriched (Fig. 3; Supplementary Methods). (**C**) Relabel rate under stitching, 16 most abundant types; red, >90%.

**Figure S15.**
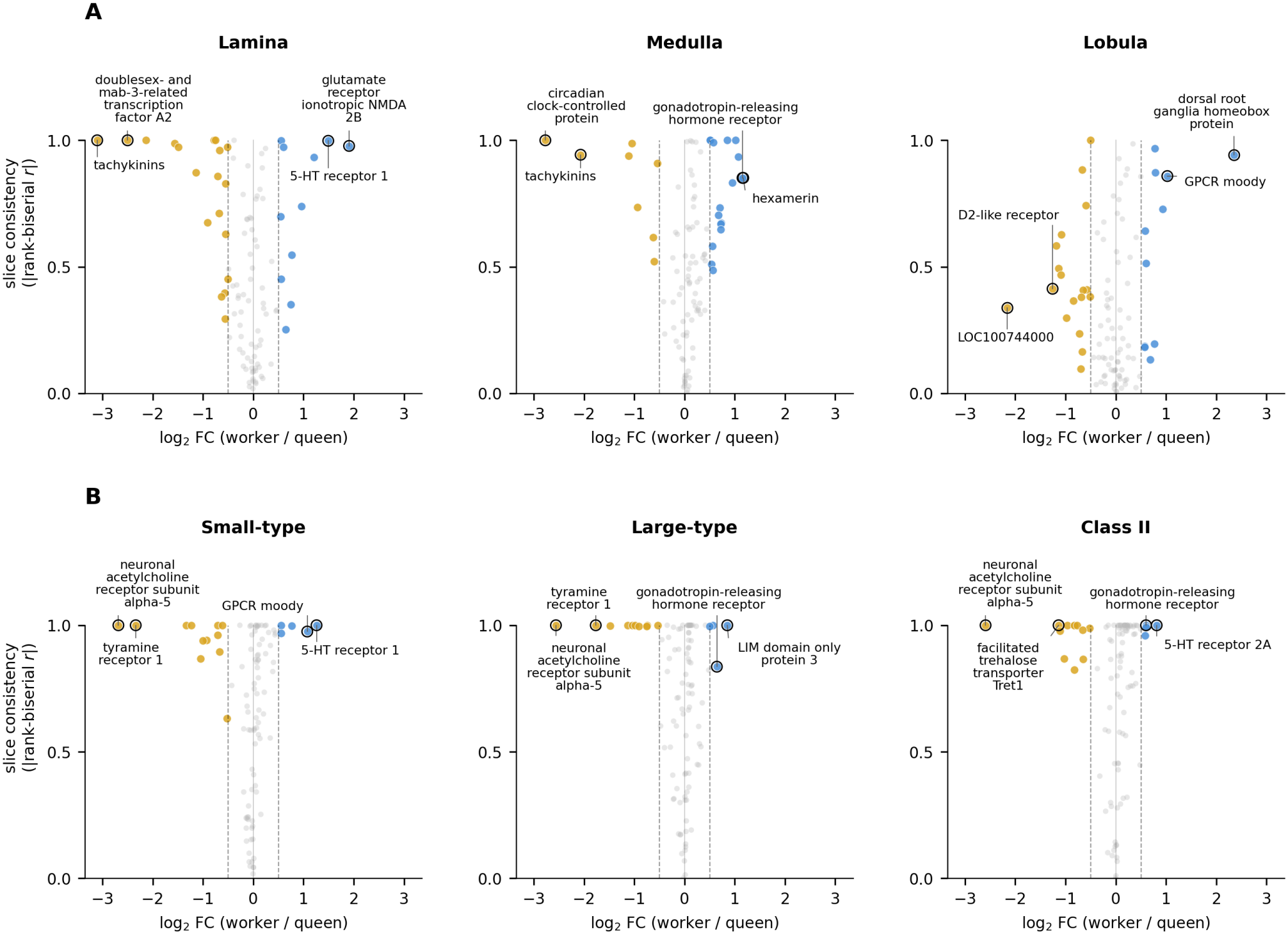
Per-region caste effect sizes, queen vs. worker (descriptive, *n* = 1/caste). Slice-level pseudobulk volcano plots of the 101 panel genes in three optic lobe regions (**A**) and three Kenyon cell compartments (**B**). *x*, log_2_FC (worker/queen, positive means higher in workers); *y*, slice consistency, the absolute rank-biserial correlation of the two brains’ slice means (1, every worker slice on one side of every queen slice), which indexes consistency across slices; no *P* value is computed (one brain per caste). Dashed lines mark ±0.5; no significance threshold is drawn. Genes beyond the band (queen-/worker-enriched): lamina 19/11, medulla 8/17, lobula 18/11, Small-type 12/5, Large-type 10/4, Class II 12/4. Points at the top separate completely. Labeled genes are circled. The antennal lobe, traced on all sixteen queen but eleven of sixteen worker capture regions, is not compared.

**Figure S16.**
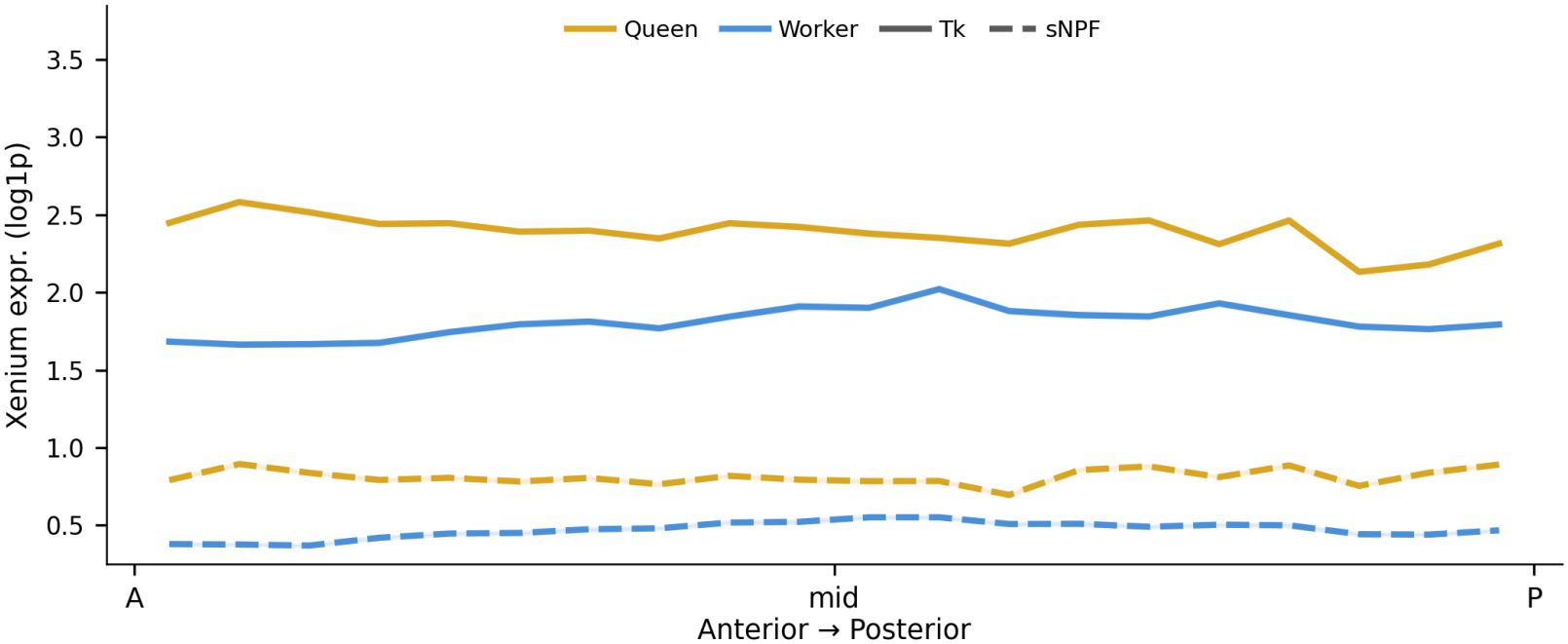
Anterior–posterior profiles of *sNPF* and *Tk* mRNA. Mean Xenium expression (log-normalized; band, ±1 s.e.m. across cells) in 20 normalized anterior–posterior bins. Queen gold, worker blue; *Tk* solid, *sNPF* dashed.

**Figure S17.**
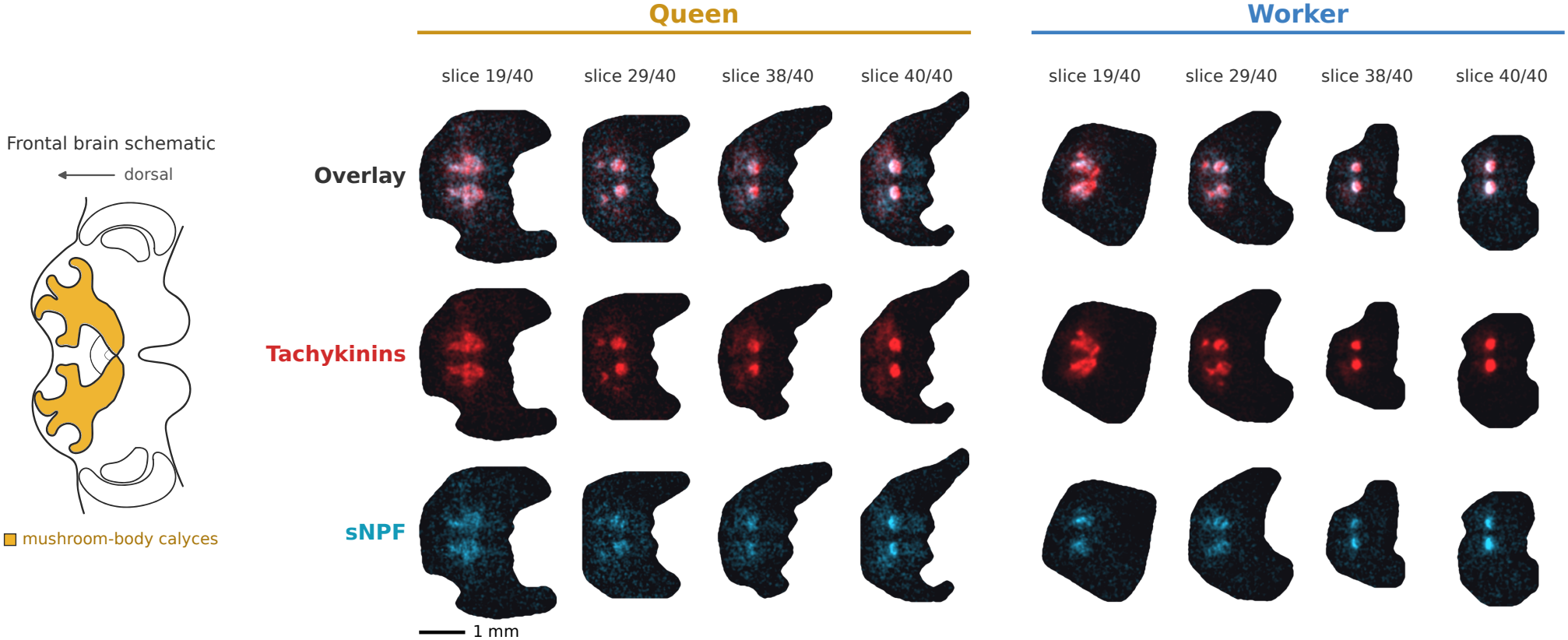
MALDI tachykinin and sNPF signal in single sections of the queen and worker brain. Tachykinins (red; the 993.476, 1002.476 and 1061.524 families summed) and sNPF (cyan; [M+H]^+^ *m/z* 974.589), overlaid (top, white where they coincide) and alone, in slices 19, 29, 38 and 40 of the 40 sections of each brain, counted from the first section of the aligned stack. The same slice number marks the same position in each stack, not the same anatomical depth. Each section is rotated, never mirrored, so that the axis through its two signal foci is vertical with the foci to the left of the tissue, and sections are placed by their foci. Queen and worker share one physical scale (scale bar 1 mm). Each peptide is scaled from the 30th to the 99.7th percentile of tissue pixels within each brain (gamma 0.8) after subtracting a matched off-peak background. The two brains are separate acquisitions, so brightness is comparable within a brain and not between brains. At left, a frontal schematic of the brain turned so that dorsal points left, with the mushroom-body calyces filled; the sections are not registered to it. The foci lie where the calyces lie in the schematic, by position, and MALDI alone does not identify the structure. MALDI is qualitative: it shows where each peptide is, not how much, and the figure carries no caste comparison.

**Figure S18.**
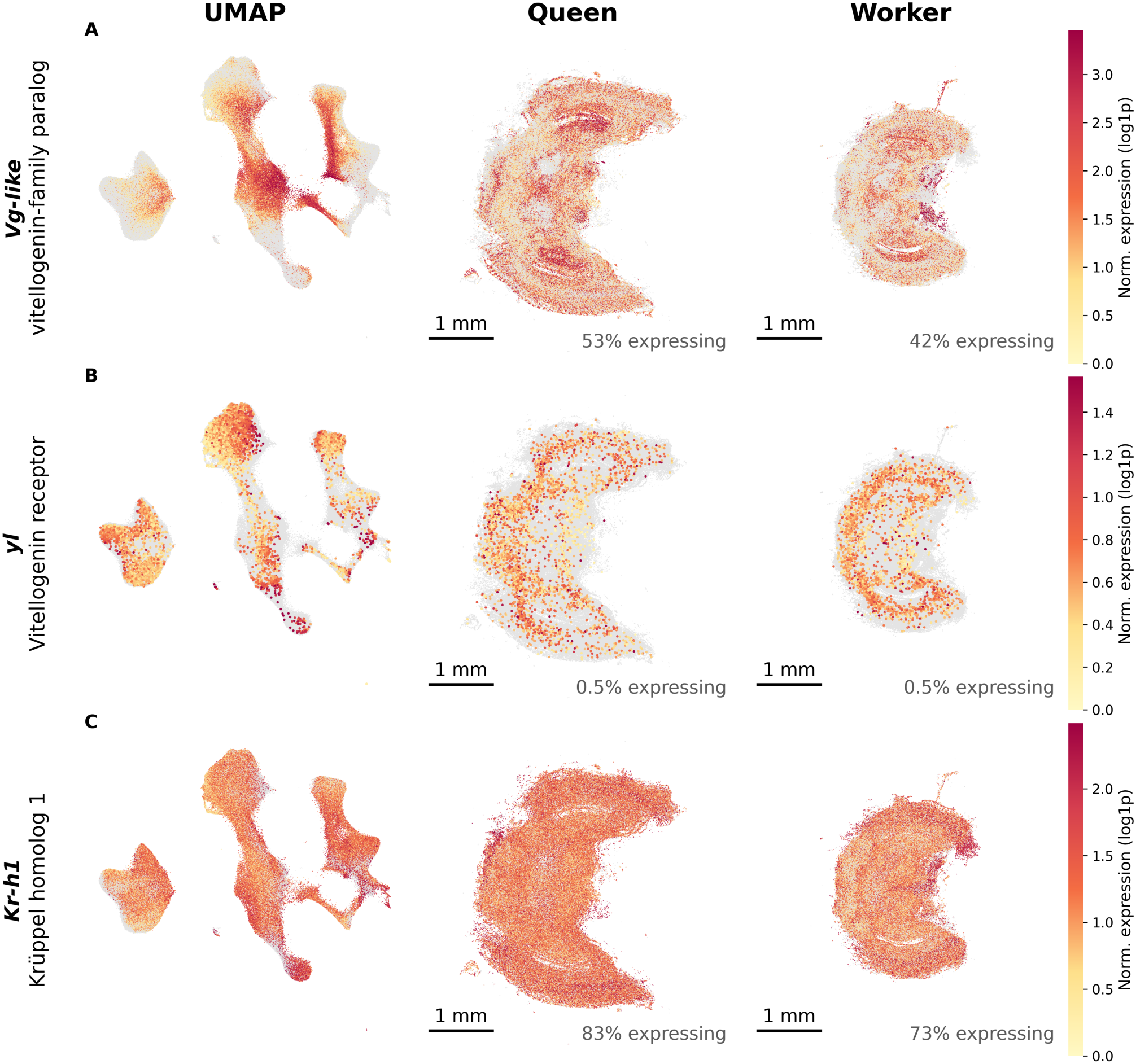
Spatial expression of three focal genes. Columns: UMAP, queen and worker spatial maps; scale bars = 1 mm. (**A**) *Vg-like* (BIMP_v4.3_001050), a short paralog of *Vgn* (Supplementary Methods). Detected in 47.6% of cells (queen 52.6%, worker 42.1%; 2.96 counts/cell); nearly absent from the nuclei-only snRNA-seq reference. (**B**) *yl*, the vitellogenin receptor (*VgR*), in only 0.48% of cells (queen 0.49%, worker 0.47%); its ligand, canonical *Vgn* (BIMP_v4.3_005500), is not on the panel. (**C**) *Kr-h1*, the caste-associated transcription factor with replicated snRNA-seq support (Supplementary Fig. S13D), in 78.4% of cells (queen 83.1%, worker 73.1%); the caste difference is in fraction expressing, not per-cell intensity. (Descriptive, *n* = 1/caste.)

**Figure S19.**
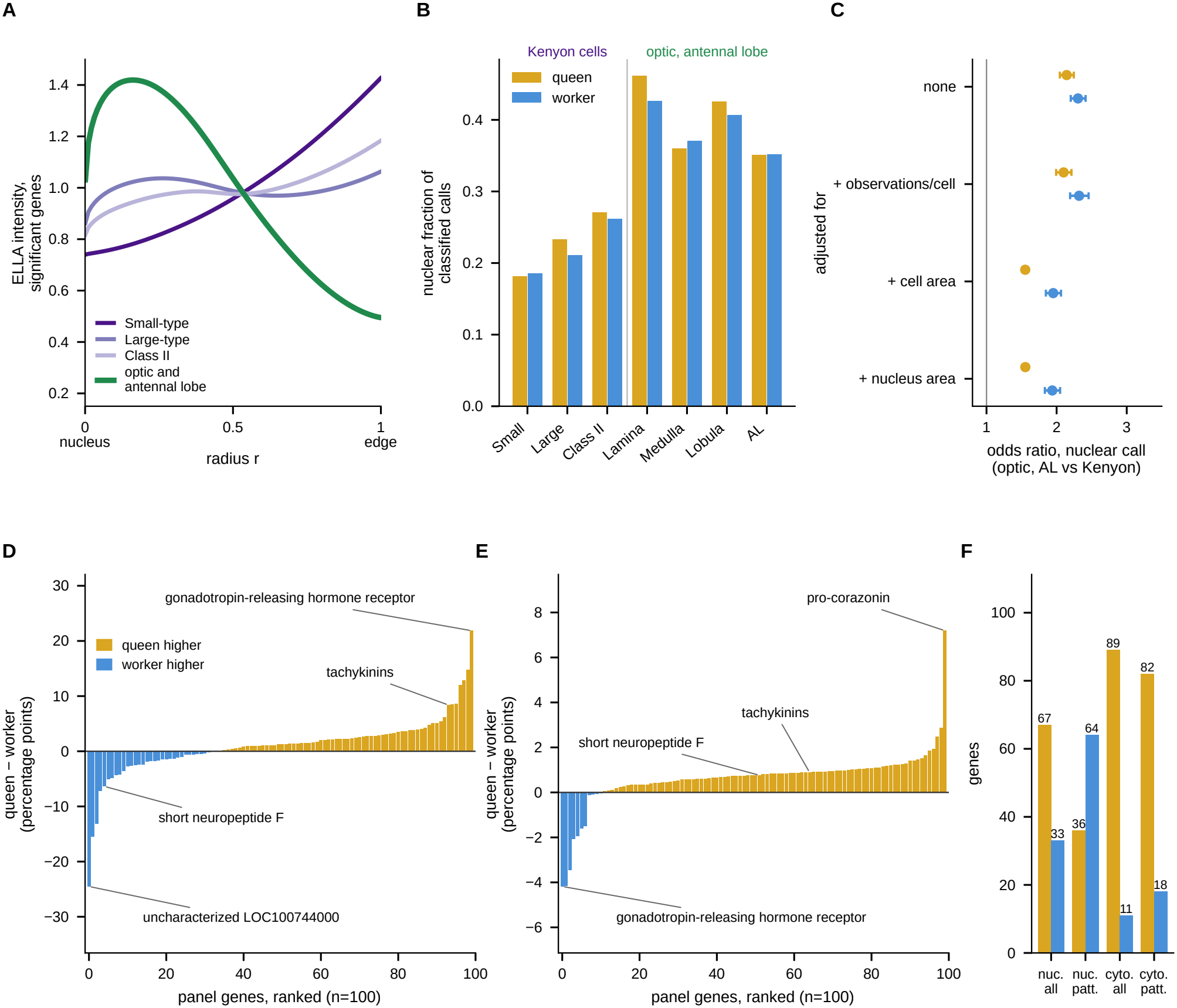
Transcripts sit closer to the cell edge in Kenyon cells. bento-tools (Mah et al. 2024) flags zero or more localization patterns per cell × gene; fractions are among the classified observations (about 60% carry no flag; Supplementary Methods). (**A**) Mean ELLA (Wang and Zhou 2025) intensity profile of significantly localized genes along the radius *r* from the nucleus center (0) to the cell edge (1), averaged over sections and over both brains, for the three Kenyon cell compartments and for lamina, medulla, lobula and antennal lobe pooled; each gene’s profile is divided by its own mean. (**B**) Nuclear fraction per region (mean of per-section fractions). (**C**) Odds of a nuclear call in optic-lobe and antennal-lobe cells relative to Kenyon cells (binomial model per brain with section as a fixed effect), with no adjustment and with observations per cell, cell area and nucleus area added in turn; bars are 95% intervals from standard errors clustered by section. (**D**, **E**) Queen − worker difference in the mean nuclear (**D**) and cytoplasmic (**E**) fraction over 15 queen and 13 worker capture regions, per gene, ranked and colored by direction. (**F**) Genes with a higher queen or a higher worker fraction among all classified observations (all) and after renormalizing to the four patterns (patt.), which removes a run difference in how often *none* alone is flagged: the cytoplasmic difference keeps its direction (82 queen-higher, 18 worker-higher), the nuclear one reverses (36 and 64). One brain per caste: the regional pattern agrees between the brains and carries no caste test, and in **D**–**F** run and caste cannot be separated.

**Figure S20.**
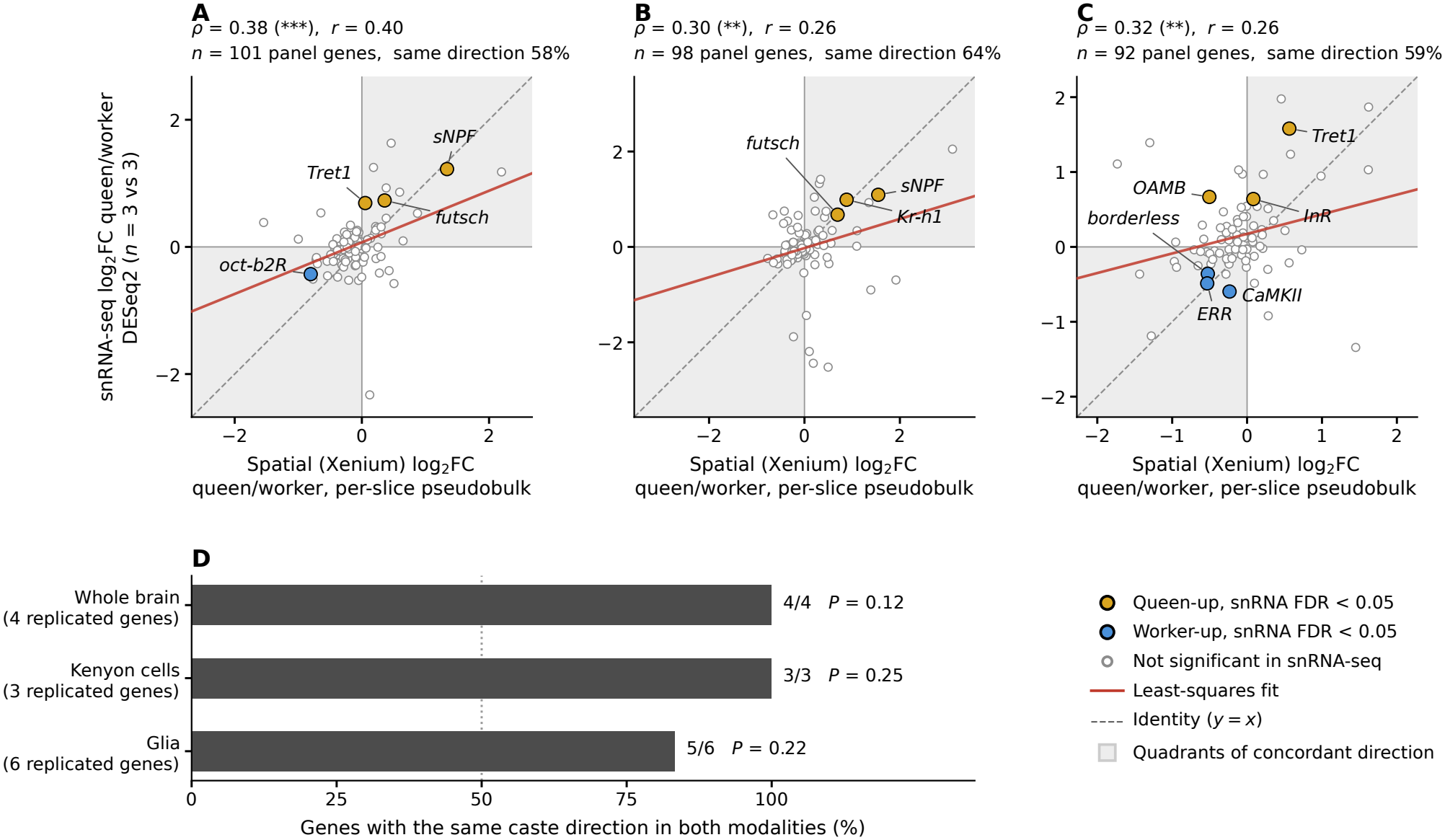
Cross-modal concordance of caste-biased expression across the 101-gene panel. (**A**–**C**) Per-gene caste effect in Xenium (*x*; queen/worker difference of per-slice mean log_2_(CPM + 1), i.e. per-slice pseudobulk, one brain per caste) against snRNA-seq (*y*; DESeq2 log_2_FC queen/worker, *n* = 3 pooled samples per caste) for (**A**) whole brain, (**B**) Kenyon cells and (**C**) glia. Filled points, snRNA-seq FDR < 0.05; shaded quadrants, concordant direction. Concordance: whole brain *ρ* = 0.384 (*P* = 7.4 × 10^−5^, 58.4% same direction, 4/4 replicated genes concordant, *P* = 0.125); Kenyon cells *ρ* = 0.295 (*P* = 3.2 × 10^−3^; 64.3%; 3/3, *P* = 0.25); glia *ρ* = 0.316 (*P* = 2.1 × 10^−3^; 58.7%; 5/6, exact-binomial *P* = 0.22). (**D**) Share of snRNA-seq-replicated genes agreeing in direction; dotted line, chance. With three to six genes per panel, these counts describe effects only. Agreement is carried by the flagship genes, in the whole brain (*sNPF* +1.34/+1.22, *octopamine receptor beta-2R* (*oct-b2R*) −0.80/−0.43) and in Kenyon cells (*Kr-h1* +0.88/+0.99; spatial/snRNA-seq). This spatial estimator differs from the raw-count one of Supplementary Fig. S1C. Spatial *P* values are descriptive; caste inference rests on snRNA-seq. Genes fitted per panel: Supplementary Methods.

**Figure S21.**
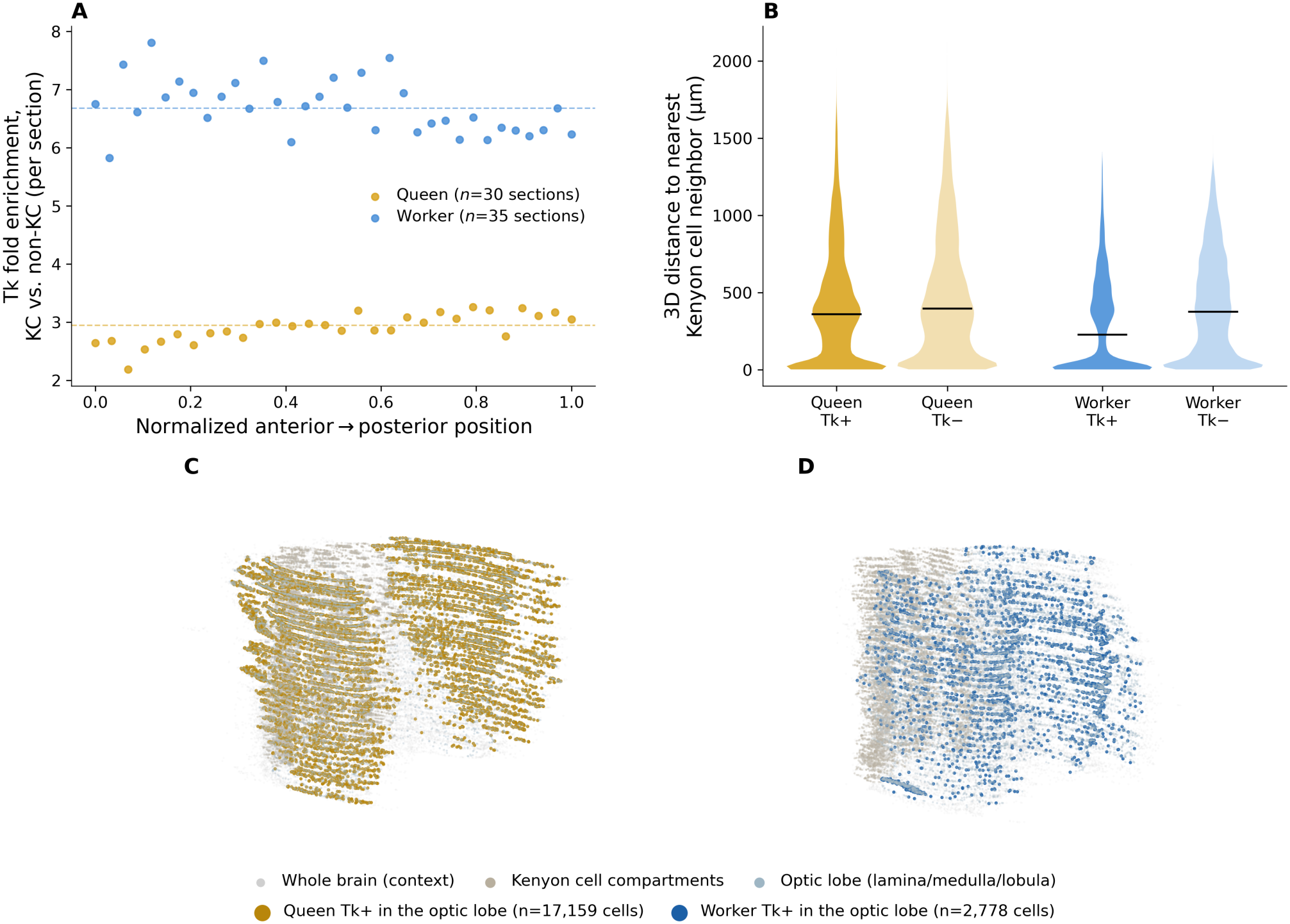
*Tk* outside the Kenyon cells in the 3D reconstruction. (**A**) Kenyon cell versus rest *Tk* fold enrichment per section along the anterior–posterior axis (30 queen, 35 worker sections, ≥20 cells on both sides of the boundary); dashed lines, median per-section fold enrichment (queen 2.9×, worker 6.7×; Fig. 5 gives the same pooled values). The castes separate in every section. (**B**) 3D distance from each non-Kenyon cell to its nearest Kenyon cell, across sections, by *Tk* expression; bars, medians. *Tk*-expressing cells lie closer in both castes (rank-biserial effect size; queen *r* = 0.100, median 361.4 vs. 396.4 µm; worker *r* = 0.275, median 229.2 vs. 377.7 µm). (**C**, **D**) *Tk*-expressing optic lobe cells (color) with the Kenyon cell compartments and optic lobe: 27.6% of optic lobe cells express *Tk* in the queen vs. 5.3% in the worker (17,159/62,242 and 2,778/52,792), a different measure from the optic lobe snRNA-seq dissection’s 12.6%/2.0% (Fig. 5D). Points are subsampled for display.

**Figure S22.**
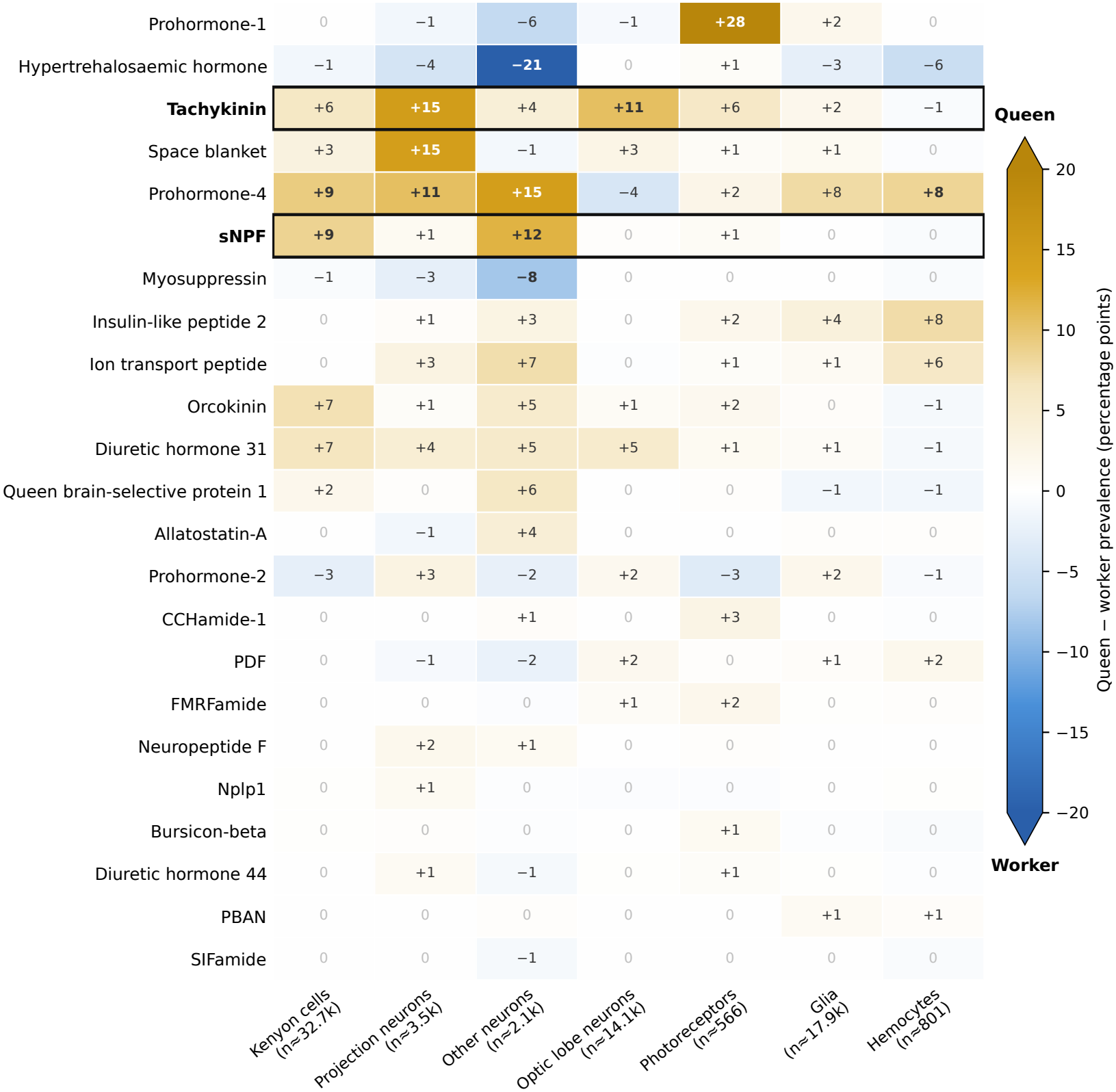
Neuropeptide caste-bias landscape (snRNA-seq). Queen−worker difference in the percentage of nuclei expressing each neuropeptide precursor, per major cell class, in percentage points (gold, queen-lean; blue, worker-lean; color capped at ±20; precursors flat in every class omitted). *sNPF* and *Tk* (boxed) both lean queen, *sNPF* in Kenyon cells and other neurons, *Tk* also in optic lobe neurons (Fig. 5D). Descriptive prevalence: central brain classes, *n* = 3 pooled samples per caste; optic lobe, one pooled dissection per caste; glia and hemocytes pool both dissections. The optic lobe *Tk* difference runs against that library’s sequencing-depth confound (Supplementary Methods).

**Figure S23.**
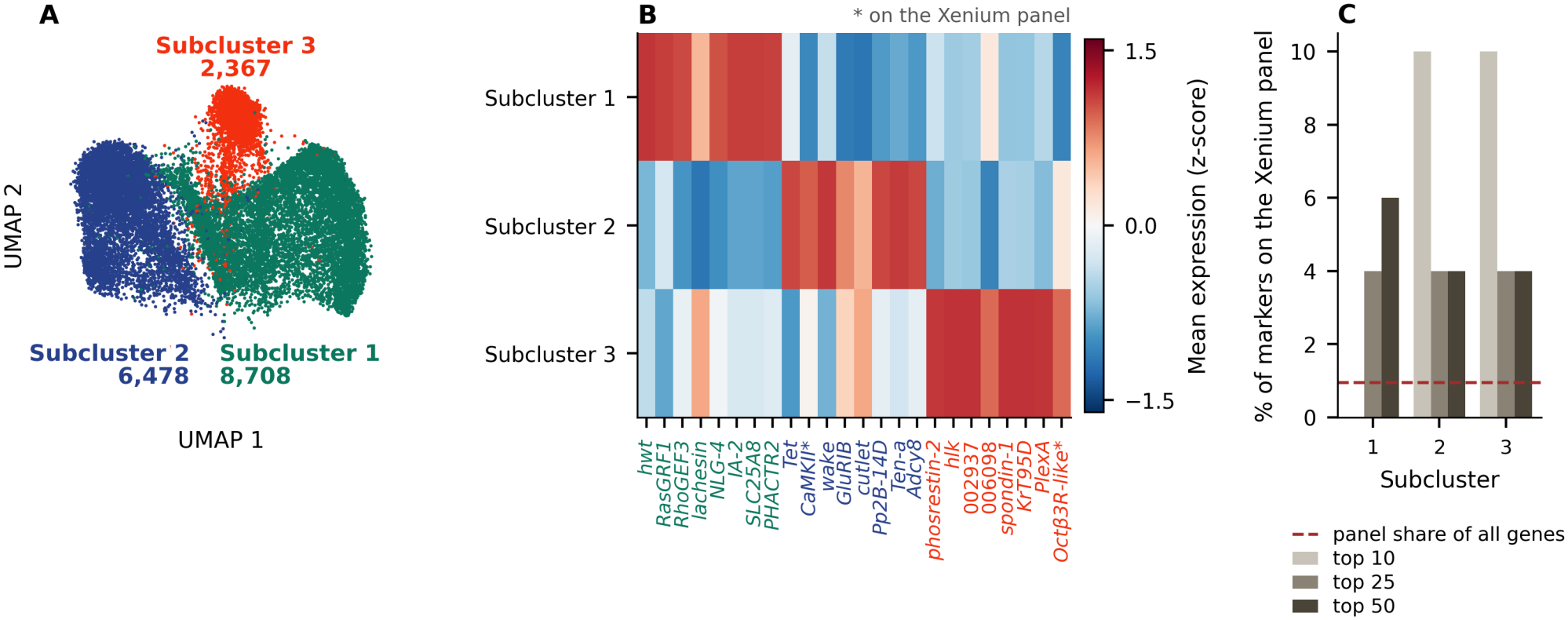
De novo Kenyon cell subclustering in the snRNA-seq reference. (**A**) UMAP of 17,553 *Large-type* Kenyon cell nuclei from the central brain reference (Methods), colored by three unsupervised subclusters (8,708/6,478/2,367 nuclei). Subclusters 1 and 2 are contiguous in the UMAP; Subcluster 3 separates. (**B**) Top markers per subcluster (scaled expression; *, on the Xenium panel; bare numbers are unannotated BIMP v4.3 genes). (**C**) Share of each subcluster’s top 10, 25 and 50 markers on the Xenium panel: 2–3 of the top 50 (3/50, 2/50, 2/50 for Subclusters 1–3), which is 6 unique panel genes among the 145 distinct markers, against the panel’s ∼1% transcriptome share (dashed line). That share predicts about 1.4 such genes by chance: a fourfold enrichment, still too sparse to call subclusters per cell (Supplementary Methods).

**Figure S24.**
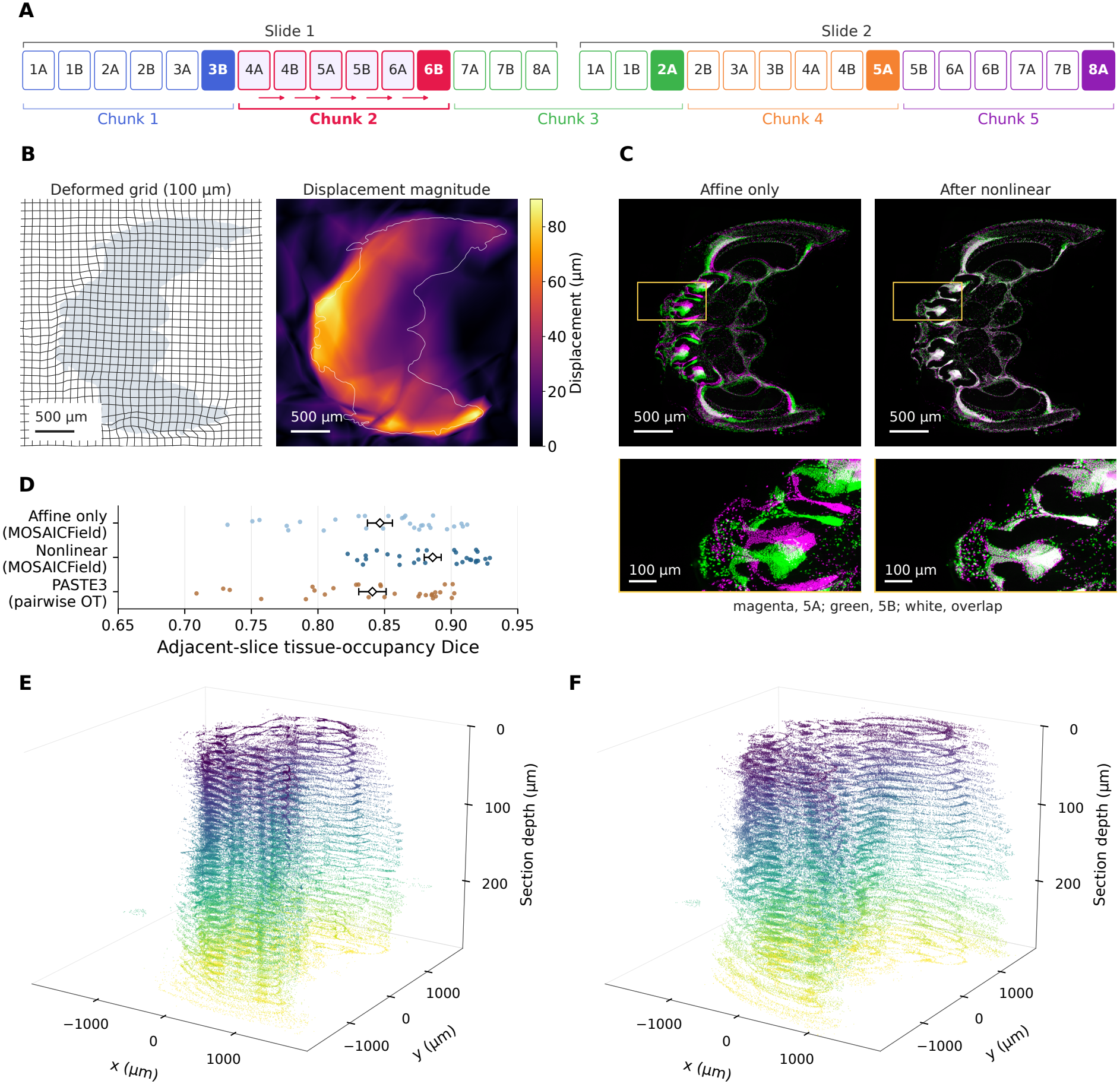
MOSAICField nonlinear alignment of serial Xenium slices, compared with PASTE3. All 30 queen sections (15 per slide). Not used for any result in this paper, which derives from PASTE3. (**A**) Five chunks of ≤6 consecutive slices, each aligned to its reference (filled box), so no slice is more than 5 composed warps from it; chunk 2 is the example in **B** and **C**. Tiles are labeled by capture region number and section within it (A, B). (**B**) Deformed 100 µm grid over the 5B tissue outline, and displacement magnitude (µm), for the 5A→5B step. (**C**) Overlay of the same pair (5A magenta, 5B green, overlap white), affine-only vs. nonlinear; lower row, enlargement of the boxed region of largest displacement. (**D**) Adjacent-slice tissue-occupancy Dice (*n* = 29 pairs; dots, pairs; diamonds, mean ± SEM): nonlinear 0.886 ± 0.034 vs. its affine baseline 0.847 ± 0.051, PASTE3 0.841 ± 0.055 (mean ± SD). Overlap rewards local deformation and does not establish whole-stack fidelity. (**E**, **F**) 3D reconstructions under MOSAICField (**E**) and PASTE3 (**F**) on identical axes in µm, colored by section depth (10 µm per section; depth axis expanded for display). The MOSAICField stack is smaller because its chained affine steps rescale sections, whereas PASTE3 transforms are rigid.

**Figure S25.**
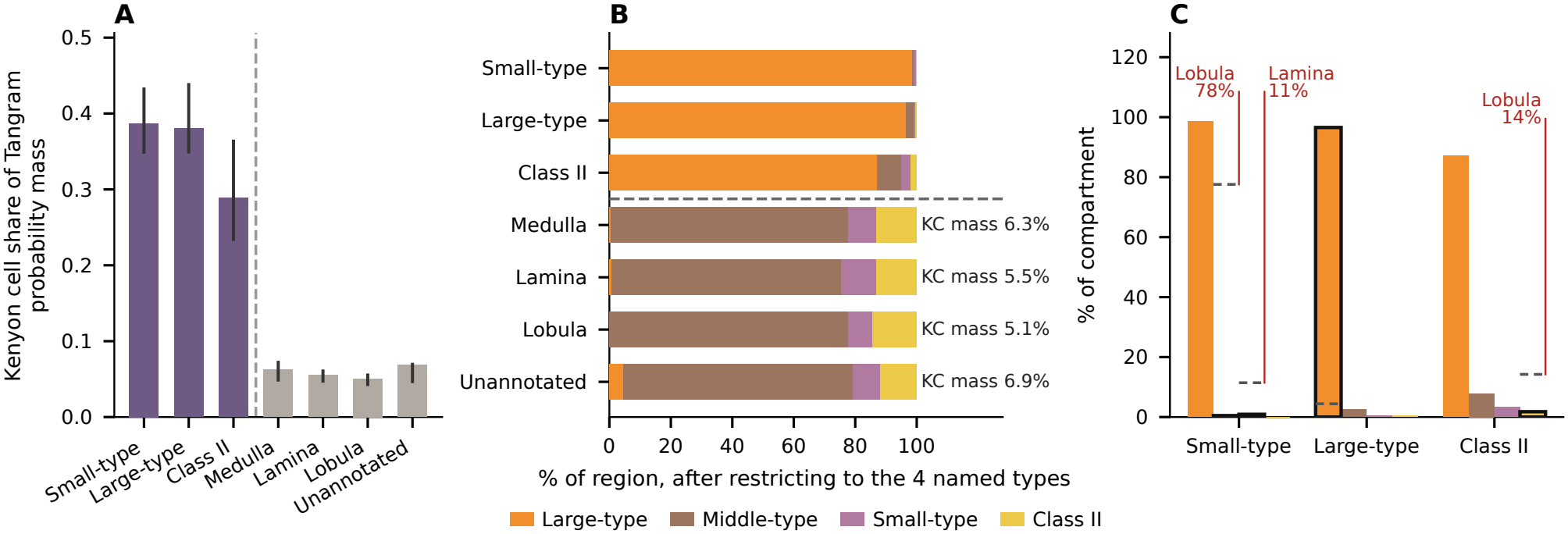
Renormalizing the whole-atlas mapping onto the four named Kenyon cell types recovers only *Large-type*. Cf. Fig. 4B (spatial query restricted) and Fig. 4F,G (de novo subclusters). Cells with one region annotation; optic and unannotated tissue are negative controls (Methods). (**A**) Kenyon cell share of Tangram probability mass: 0.29–0.39 inside the three compartments against 0.05–0.07 in the controls (∼4–8×). Bars, mean; lines, interquartile range. (**B**) Composition over *Large-*, *Middle-*, *Small-type* and *Class II*, renormalized to 100% (*Other Kenyon cells* dropped; including it changes nothing, Supplementary Methods). *Large-type* dominates all three compartments (98.5%, 96.6% and 87.1% of the Small-type, Large-type and Class II compartments); the controls, carrying only 5.1–6.9% total Kenyon cell probability mass (on bars), are led by *Middle-type* and *Class II*. (**C**) Each type’s share of its predicted compartment (outlined) against its highest control (dashed). Only *Large-type* clears, at 96.6% of the Large-type compartment against 4.4% in unannotated tissue. *Middle-* and *Small-type* reach 0.5% and 0.9% in the Small-type compartment and peak in the Class II compartment (7.9% and 3.2%), below medulla 77.4% and 9.0% and lobula 77.6% and 8.1% (*Small-type*’s highest control is lamina, 11.4%). *Class II* peaks in its own compartment but is higher in every control (lobula 14.2%, the highest; medulla 13.1%) than in any compartment (Class II compartment 1.8%, Small-type compartment 0.1%, Large-type compartment 0.4%).

**Figure S26.**
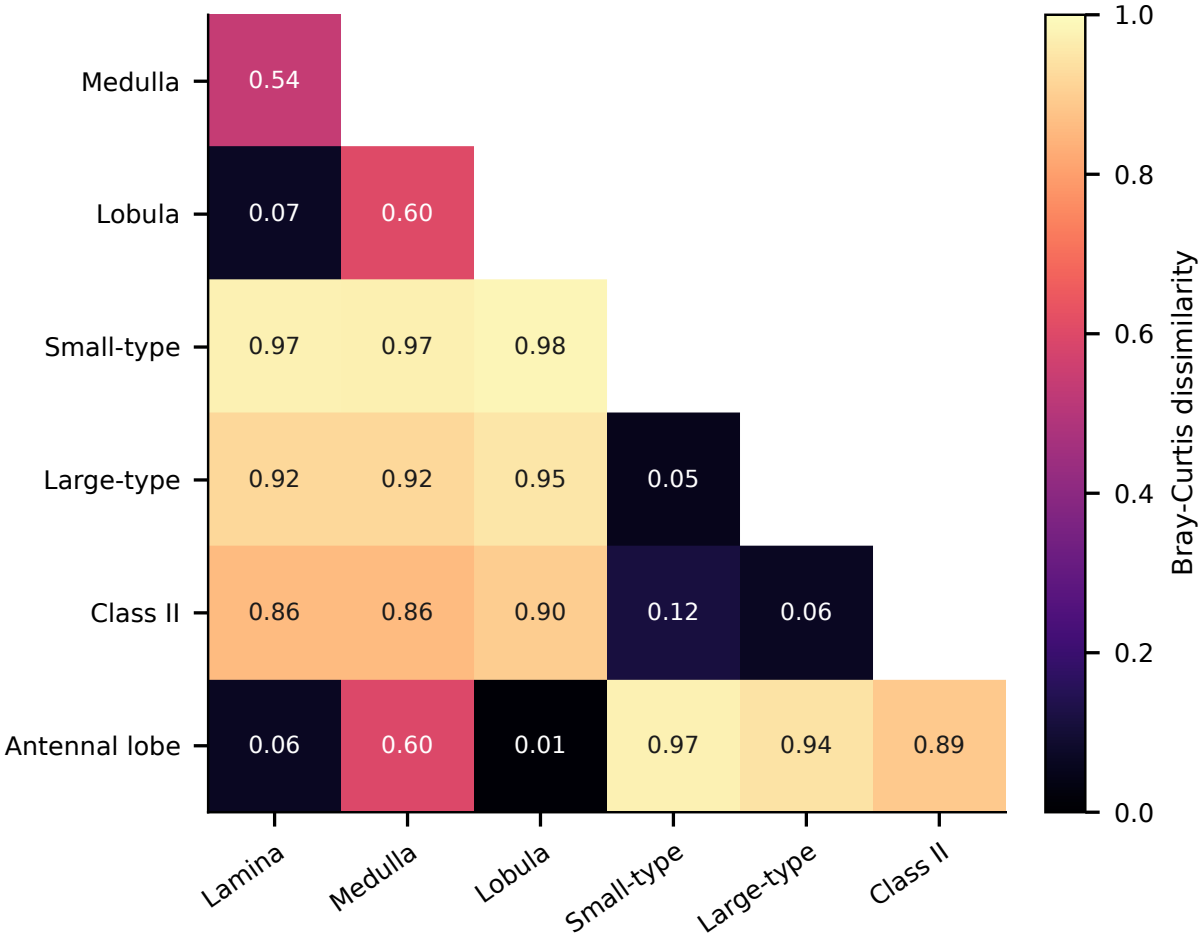
Between-region beta diversity. Bray–Curtis dissimilarity between regions on the vote’s labels pooled to groups (Kenyon cells, glia, *Optic lobe cells*, *Unknown*, photoreceptors), castes pooled: within-optic pairs 0.07–0.60, within-calyx 0.05–0.12, optic–calyx 0.86–0.98; the antennal lobe groups with the optic side (0.01–0.60 from optic neuropils, 0.89–0.97 from calyx). PERMANOVA (Anderson 2001) on Aitchison distance agrees (*F* = 564.4, *R*^2^ = 0.890; 427 section×region rows, 205 queen and 222 worker, from 65 sections, 5–7 regions each). Per-region caste PERMANOVAs, which exclude the antennal lobe (Supplementary Fig. S15), are in Supplementary Methods.

### Supplementary Tables

**Table S1.** Label source of each label-dependent analysis.

| Analysis | Labels used |
|---|---|
| Cell type composition and scCODA | Cluster-vote labels (seven labels; baseline *Optic lobe cells*) |
| Hill diversity and PERMANOVA | Cluster-vote labels pooled to groups, and raw Leiden clusters |
| Region prediction | Per-cell Tangram labels mapped to the 17 atlas types, and the Leiden clus-ters (29 of 30 contain cells in exactly one traced region) |
| Antennal-lobe cross-brain transfer | Per-cell atlas types, cluster-vote labels and Leiden clusters, each scored separately |
| Spatial-organization test | Per-cell Tangram labels, with the Leiden clusters as the unsupervised ref-erence |
| Kenyon cell counts, and the Kenyon cell probability mass of Supplementary Fig. S25 | Per-cell Tangram labels and class-probability vectors |
| Cross-modal per-cell type concordance and joint embedding | Per-cell Tangram labels mapped to the 17 atlas types |

**Table S2.** Five-population Kenyon cell labels in the Kenyon compartments and the optic neuropils. The restricted reclassification (five central brain Kenyon populations as the reference, 32,672 nuclei) was run with the query widened to the three Kenyon compartments plus lamina, lobula and medulla (446,969 cells). Entries are the percentage of each region’s cells called each population. Cramér’s *V* of region by label is 0.757 for the Kenyon compartments and 0.394 for the optic neuropils (cell-level bootstrap 95% intervals 0.755–0.759 and 0.391–0.397). One brain per caste: descriptive. Regions follow an earlier version of the anatomical annotations, so cell counts for the lobula and the Kenyon compartments differ slightly from the current counts in the Supplementary Methods (lobula: 5,227 here, 5,108 currently).

| Region | Cells | Large-type | Middle-type | Small-type | Class II | Other | Median top posterior |
|---|---|---|---|---|---|---|---|
| Small-type compartment | 106,281 | 4.5 | 29.4 | 64.5 | 1.0 | 0.7 | 0.81 |
| Large-type compartment | 144,815 | 78.7 | 12.2 | 3.2 | 2.3 | 3.5 | 0.87 |
| Class II compartment | 80,720 | 3.1 | 9.1 | 14.9 | 61.9 | 11.0 | 0.82 |
| Lamina | 47,254 | 50.0 | 1.9 | 34.0 | 8.1 | 6.1 | 0.69 |
| Lobula | 5,227 | 29.1 | 21.2 | 12.7 | 29.6 | 7.3 | 0.63 |
| Medulla | 62,672 | 18.7 | 16.3 | 9.6 | 24.0 | 31.5 | 0.70 |

### Supplementary Data

Supplementary Data files are comma-separated text (UTF-8, one header row), numbered in order of first citation; each file name begins with Supplementary_Data_ and its number. Genes are identified by BIMP_v4.3 ID; most gene tables also give the product description and *Drosophila* ortholog. Supplementary_Data_README.md defines each file’s columns.

**Supplementary Data 1.** xenium_panel_key.csv The 101 Xenium probes (BIMP vNP3.1) with gene IDs, *Drosophila* orthologs, panel-design category and presence in the snRNA-seq reference. Cited in: Results; Fig. 4D.

**Supplementary Data 2.** xenium_qc_metrics.csv Xenium run metrics of each of the 32 capture regions (transcripts and genes per cell, cells, negative-control and decoding rates), with their median. Cited in: Results; Supplementary Fig. S1.

**Supplementary Data 3.** snrna_populations_top50.csv The 29 populations of the snRNA-seq reference with nuclei per caste and each population’s top 50 marker genes. Cited in: Results.

**Supplementary Data 4.** snrna_caste_degs.csv Caste-differentially expressed genes (FDR < 0.05) in 13 of the 14 tested central brain cell types of the snRNA-seq reference (hemocytes have none; pseudobulk DESeq2, ∼trial + caste, *n* = 3 samples per caste; 1,502 genes and 2,182 gene × cell type rows outside photoreceptors, whose rows are flagged as residual optic lobe contamination, as are those of *Vgn*, for which we give no *P* value), with gene annotation. Cited in: Results.

**Supplementary Data 5.** glia_subtype_caste_de_top10.csv The ten most significant caste-differentially expressed genes in each of the four tested glial subtypes (snRNA-seq, *n* = 3 pooled samples per caste), with annotation and *Drosophila* orthologs. Cited in: Results.

**Supplementary Data 6.** cnmf_program_caste.csv Queen versus worker usage of each of the 50 cNMF expression programs in each of 13 cell types, per trial, with the replicated program × cell type calls (snRNA-seq). Cited in: Results; Fig. 6D.

**Supplementary Data 7.** snrna_caste_gsea_celltypes.csv Preranked GSEA of the caste Wald statistic against GO gene sets in each of 11 cell types (the four glial and six neuronal types, and *Unknown*; snRNA-seq): every term tested, unfiltered by FDR, with leading-edge genes. Cited in: Results; Methods.

**Supplementary Data 8.** snrna_library_qc.csv Cell Ranger mapping and cell metrics and CellBender settings of the eight snRNA-seq samples (four libraries). Cited in: Methods.

**Supplementary Data 9.** snrna_annotation_markers.csv The literature marker genes and references used to annotate the 20 central brain clusters of the snRNA-seq reference (Leiden resolution 0.60), with lineage, major cell type and fine cell type. Cited in: Methods.

**Supplementary Data 10.** cnmf_program_go_terms.csv GO terms of the joint cNMF programs from preranked GSEA on program gene scores (terms at FDR < 0.25, tiered at 0.05), with leading-edge genes, whether the program is shown in Fig. 6D and its replicated caste effect. Cited in: Methods.

**Supplementary Data 11.** egapx_rnaseq_samples.csv The 37 distinct paired-end short-read RNA-seq libraries used for EGAPx genome annotation (24 from the NCBI SRA, 13 generated in-house; the run’s input lists one in-house library twice, under two names), with read file names. Cited in: Methods.

**Supplementary Data 12.** egapx_isoseq_flnc.csv The two PacBio Iso-Seq FLNC read sets used for EGAPx genome annotation, with barcode, run and read counts. Cited in: Methods.

**Supplementary Data 13.** glia_caste_de_top10.csv The ten most significant caste-differentially expressed genes in pooled glia (snRNA-seq, *n* = 3 pooled samples per caste), with annotation and *Drosophila* orthologs. Cited in: Supplementary Fig. S13B; Supplementary Methods.

**Supplementary Data 14.** snrna_markers_top500.csv The 500 top-ranked marker genes of each of the 17 atlas types in the snRNA-seq reference. Cited in: Supplementary Methods.

**Supplementary Data 15.** spatial_markers_top500.csv The 500 top-ranked genes of each traced region by Cohen’s *d*, each marked measured (panel gene, Xenium counts) or inferred (Tangram projection of the reference). Cited in: Supplementary Methods.

**Supplementary Data 16.** spatial_measured_gene_scores.csv Cohen’s *d* of each of the 100 measured panel genes, from Xenium counts, in every traced region. Cited in: Supplementary Methods.

**Supplementary Data 17.** regional_caste_de.csv Queen versus worker expression of the 101 panel genes in each of the six compared regions (spatial arm; log_2_ fold change is worker/queen; one brain per caste, so effect sizes only, no *P* values). Cited in: Supplementary Methods.

**Supplementary Data 18.** regional_caste_benchmark.csv Queen versus worker expression of the 101 panel genes in each of the eight traced regions against the within-brain benchmark, with the median-centred variant, the snRNA-seq caste difference (Kenyon cells for the three Kenyon cell compartments, all central brain nuclei for the other five regions) and cell, section and tracing counts (spatial arm; log_2_ fold change is worker/queen; one brain per caste, so effect sizes only, no *P* values). Cited in: Supplementary Methods.

## Supplementary Methods

### Spatial transcriptomics data acquisition

We profiled one reproductive queen and one 10-day-old worker from the same *Bombus impatiens* colony (Methods) on the 10x Genomics Xenium In Situ platform (Janesick et al. 2023), as serial 10 µm sections along the anterior–posterior axis, 30 from the queen and 35 from the worker, retaining every section we cut. The custom 101-gene panel targets neural and caste-related genes of the BIMP vNP3.1 annotation (pixel size 0.2125 µm).

Each brain occupied two slides of eight capture regions (user-defined imaging regions within the slide’s Sample Area (10x Genomics 2025)), most holding two serial sections. A section is the set of cells inside a rectangular box set by hand within its capture region, and its place in the series was also assigned by hand (both are in the code).

Xenium multimodal segmentation found nuclei from DAPI and cell outlines from the boundary and interior (18S) stains, falling back to nuclear expansion (Supplementary Fig. S1A). It yielded 689,816 queen and 616,507 worker cells; keeping those inside the section boxes with at least 10 detected genes (next section) left 686,105 queen and 614,087 worker cells. A cell cut by a section face can appear in two adjacent 10 µm sections, so cell counts here are counts of cell profiles.

Per section, the queen brain contributed 22,870 cells over 5.4 mm^2^ of tissue, against 17,545 cells over 3.6 mm^2^ in the worker brain. Density was 4,235 cells per mm^2^ in the queen and 4,875 cells per mm^2^ in the worker, and the median cell footprint was 37.7 µm^2^ and 33.4 µm^2^. Tissue area is the filled outline of each section’s cells on a 50 µm grid.

The Xenium adjusted negative-control probe rate is computed per capture region from 20 negative-control probes. It had a median of 0.080% (queen) and 0.052% (worker) of transcripts, and a median of an estimated 0.154 and 0.108 false-positive transcripts per cell (per-region values in Supplementary Data 2).

### Data preprocessing and quality control

We loaded raw Xenium outputs into AnnData (Virshup et al. 2024) with spatialdata-io (Marconato et al. 2025), keeping cell and nucleus boundaries, DAPI images and transcript coordinates for each section, and processed them with Scanpy (Wolf, Angerer, and Theis 2018). We removed cells with fewer than 10 detected genes and genes detected in fewer than 3 cells, normalized each cell to 10,000 counts and log-transformed (log(*x* + 1)). All 101 panel genes were retained.

The stored expression matrix was normalized and log-transformed again at later steps, twice in the per-brain and region-annotated objects; the combined object used for clustering and Tangram was rebuilt with a single pass from the counts. Repeated passes keep zeros and each cell’s within-cell rank, so detection and the percentage of cells expressing a gene are unaffected. They compress nonzero values toward a constant, so means and fold changes from this matrix mostly reflect prevalence and differ from single-pass values. We therefore computed the regional caste contrasts and their benchmark from one pass rebuilt from the counts, and normalized the counts once for the cross-modal concordance.

### Anatomical region annotation

We traced anatomical regions by hand as GeoJSON polygons on DAPI images: the lamina, medulla and lobula of the optic lobe, the three Kenyon cell compartments of the mushroom body calyx, the antennal lobe, and the central complex. We matched annotation files to sections by filename, merged each region’s polygons within a section, and assigned each cell to the region containing it (point-in-polygon test).

The eight traced regions contain 460,373 cells (35.4% of the atlas). The other 839,819 cells keep their positions and cluster assignments. The six regions with matched coverage in both brains hold, in the queen and worker respectively, 26,514 and 20,740 cells (lamina), 32,936 and 29,736 (medulla), 2,792 and 2,316 (lobula), 53,110 and 53,085 (Small-type compartment), 70,207 and 75,034 (Large-type compartment) and 50,415 and 30,633 (Class II compartment).

We traced the ellipsoid and fan-shaped bodies separately but pool them as one central-complex region, reported only descriptively. It holds 2,080 cells across both brains. The other seven regions are the *statistical regions* that every regional model uses.

A region missing from an annotation file may lie outside those sections or may not have been traced. We record a region absent from every capture region of a slide as unknown on that slide, and one absent from only some of them as absent there. Analyses of a region exclude cells of unknown status rather than counting them as outside it.

The antennal lobe is traced on all 16 queen capture regions and 11 of 16 worker ones, so the slide-level rule never applies and it is scored against the whole atlas. The central complex is traced on one of the queen’s two slides and on both of the worker’s, so its denominator is those slides. Both regions differ in coverage between the brains and are reported descriptively.

#### Kenyon cell compartments and the class I/II nomenclature

We name the three Kenyon cell compartments for the population that dominates each: non-compact (Large-type), inner compact (Small-type) and outer compact (Class II). By position these hold the large-type class I, small-type class I and class II Kenyon cells of the honey bee calyx (Farris, Abrams, and Strausfeld 2004; Oya et al. 2017), so “non-compact” denotes a class I population. Middle-type somata lie between the inner compact and non-compact cells (Kaneko et al. 2013) and cannot be outlined by position. Subtype identities come from published markers in the reference (Kaneko et al. 2013; Oya et al. 2017). Compartments only select which spatial cells enter the restricted mapping.

Whole-atlas mapping assigned 231,041 cells (17.8% of the atlas) to *Large-type* in the seed-42 fit, which met the anatomical validation criteria; the other named types came from the restricted reclassification below. On panel genes alone, a classifier trained on reference nuclei recovered the four Kenyon cell populations in held-out nuclei (recall from 0.97 for large-type to 0.69 for middle-type). Confirming class I/II identity directly would need dendritic and axonal criteria, which no published *Bombus* calyx description provides.

The outer compact compartment holds 24.4% of the cells in the three compartments. That exceeds both the honey bee’s class II share (7.6%, from Kenyon cell numbers summarized in Nicolaidou et al. (2026)) and the class II share of Kenyon cell nuclei in our reference (11.1%). We read this as the traced boundary enclosing more than the class II somata. No result relies on this fraction.

#### 3D spatial alignment with PASTE3

We aligned serial sections into one 3D coordinate system with PASTE3 (Raphael Group 2025; Zeira et al. 2022; Liu, Zeira, and Raphael 2023), registering adjacent sections in stack order. We (1) subsampled each section once, at random, to 3,000 (queen) or 8,000 (worker) cells and used that subsample in both of its pairs; (2) coupled the two subsamples of each adjacent pair by fused Gromov–Wasserstein optimal transport (*α* = 0.1; Kullback–Leibler expression dissimilarity on log-normalized panel genes); (3) fitted a rigid transform to that coupling by generalized Procrustes analysis (centering and rotation, without scaling, shear or reflection); and (4) applied the transform to every cell.

A single subsample can return a mirror-image coupling or an unstable angle. We therefore repeated steps 1–3 with ten subsample seeds per pair, discarded fits whose unconstrained Procrustes solution was a reflection, and took the circular median of the remaining rotation angles. Pairs with fewer than three proper fits drew further seeds, one at a time and up to ten, until three were proper. One worker pair with no consensus kept translation only. Translations center each section on all of its cells. Angles were composed along the stack. An absolute rotation above 20^◦^ was applied only for the worker, whose sections include some mounted at a right angle (70–110^◦^). Two disjoint sets of ten seeds place every section within 5^◦^ of each other. z-coordinates follow section order at 10 µm spacing.

#### Tissue overlap

Adjacent-section tissue-occupancy Dice, computed on a grid relative to each pair’s bounding box, is 0.841 ± 0.055 over 29 queen pairs and 0.827 ± 0.047 over 34 worker pairs, against 0.446 and 0.608 with one section rotated by 90^◦^ (Supplementary Fig. S24).

#### Ceiling

On a common 75 µm grid, PASTE3 reaches 99.3% (queen) and 98.9% (worker) of the Dice of the best rigid transform fitted to each pair alone. Centering the two sections alone reaches 96.5% (queen) and 93.9% (worker) of the same ceiling, so most of this figure reflects consistent mounting. The remainder is nonrigid sectioning deformation (Supplementary Fig. S24D).

#### Regions

We traced the regions before alignment. In bins annotated on both sections of a pair, the two name the same region in 78.1% (queen) and 77.2% (worker) of bins, against 43% and 31% under the rotated null. This is the most favorable of three agreement measures. Agreement over all bins is 44% (queen) and 49% (worker), and adjacent-section Dice within a region is 0.41–0.67. A region’s centroids on adjacent sections sit 50–237 µm apart, against a root-mean-square spread of each region’s cells (both hemispheres pooled) of 445–1437 µm.

#### Drift

Per-pair residual rotation does not differ from zero by a one-sample *t* test (queen −0.28^◦^, *P* = 0.55; worker −0.38^◦^, *P* = 0.32), and cumulative rotation tracks the √*n* random-walk bound.

#### Posterior queen sections

By Spearman correlation with section order, queen Dice on the same 75 µm grid declines toward the posterior (*ρ* = −0.51, *P* = 0.005), but the rigid ceiling declines with it and the gap stays flat (*P* = 0.94). The queen’s posterior slide is still the weakest-registered part of the atlas. A Mann–Whitney *U* test compares it with the other queen slide (mean Dice on that grid, 0.783 versus 0.851, *P* = 0.005).

### Alternative nonlinear alignment (MOSAICField)

We also aligned the 30 queen sections with MOSAICField (Liu, Zheng, et al. 2026), a nonlinear registration based on neural displacement fields; no reported result uses this alignment. We registered each adjacent pair by a fused Gromov–Wasserstein optimal-transport (Vayer et al. 2020) affine step and then fitted a neural displacement field to it (3,000 epochs, learning rate 0.005, Jacobian regularization weight 2.5, deformation-magnitude weight 5 × 10^−4^; overlays and displacement maps in Supplementary Fig. S24).

### Unsupervised clustering

We concatenated the queen and worker cells, computed 50 principal components of the log-normalized matrix from all 101 panel genes (no highly-variable-gene selection), built a *k*-nearest-neighbor graph on them (*k* = 15, Euclidean) and ran Leiden community detection (Traag, Waltman, and Eck 2019) (igraph implementation, two iterations, random state 0) at resolution *r* = 2.2. This was the value in a 1.5–3.5 sweep whose cluster count came closest to a target of 31 (*r* = 2.2 and 2.4 give 30 and 32 clusters; the lower resolution is taken). It gives 30 clusters. Twenty-nine hold at least 1,236 cells and one holds 233.

We applied no batch correction between the two brains. Two clusters each come almost entirely from one brain, and the vote labels both *Optic lobe cells*. UMAP (McInnes, Healy, and Melville 2018) (minimum distance 0.1, spread 1.0) on the same graph is used only for display.

#### Resolution stability under resampling

Adapting the subsampling scheme of chooseR (Patterson-Cross, Levine, and Menon 2021), we drew 20 random subsamples of 80% of the 1,300,192 cells (seeds 0–19). On each, we reran PCA, the 15-nearest-neighbor graph and Leiden (igraph, 2 iterations, fixed random state) at resolutions 0.1–2.0 in steps of 0.1 and at 2.2–3.5, and compared the result with the full-data clustering at the same resolution, on the subsampled cells, by adjusted Rand index. The index falls from 0.95 at *r* = 0.2 to 0.67 at *r* = 0.9 and stays between 0.63 and 0.69 from there to *r* = 3.5 (Supplementary Fig. S4). At the atlas resolution it is 0.65 ± 0.05, with 30.4 clusters on average across subsamples. Rerunning Leiden on the stored graph at *r* = 2.2 reproduces the atlas labels exactly, whereas another random state or a rebuilt neighbor graph changes the partition, so the atlas clusters are those of the stored graph.

### snRNA-seq reference dataset

The reference comprises eight samples (four queen, four worker): a central brain sample from each of three trials and one optic lobe sample per caste. For each sample, we removed ambient RNA with CellBender (Fleming et al. 2023), filtered outliers by median absolute deviation and removed doublets with Scrublet (Wolock, Lopez, and Klein 2019). This left 73,463 nuclei (36,316 queen, 37,147 worker).

The central brain (15 cell types) and optic lobe (20 cell types) atlases were annotated separately (Fig. 1E). Glial and other non-neuronal types are annotated in both; together the atlases give 29 *fine types*. These are six Kenyon cell populations (*Large-type*, *Middle-type*, *Small-type*, *Class II*, *Other Kenyon cells*, and the generic *Kenyon cells* entry), anterodorsal projection neurons, *Unknown* (a transcriptionally complex cluster of unresolved identity), *Other neurons*, *Photoreceptors*, five glial populations (astrocyte-like, cortex, perineurial, subperineurial, and *Other glia*), *Hemocytes*, and thirteen optic lobe subclusters (OL_1–OL_13). We treat the annotated clusters as fixed inputs, because rerunning Leiden on the stored neighbor graphs reproduces them closely but not exactly.

#### Atlas types and groups

Cell types are named at three levels, starting from the 29 *fine types* above. The 17 *atlas types* keep the sixteen annotated fine types and pool OL_1–OL_13 into one type, *Optic lobe cells*. The eight *groups* pool the atlas types into *Kenyon cells*, *Projection neurons*, *Other neurons*, *Photoreceptors*, *Glia*, *Hemocytes*, *Optic lobe cells* and *Unknown*, because the panel does not resolve Kenyon cell, glial or optic lobe subtypes individually. “Optic lobe” alone denotes the neuropils. Compartments are written as “the Large-type compartment” and cell types in italics (*Large-type*).

*Other Kenyon cells*, *Other neurons* and *Other glia* are the reference clusters annotated within their class that fit none of its named types; each is its own fine and atlas type and pools into the class in the groups. *Unknown*, a well-defined reference cluster, is drawn in grey and forms its own group. *Glia (unresolved)* and *Mixed* exist only as vote labels, the first for a cluster that is mostly glial with no single glial type dominant, the second for a cluster undecided at both levels.

The central brain DESeq2 has no *Optic lobe cells*, because central brain nuclei contain none. The cluster vote (below) emits seven labels: *Kenyon cells*, *Optic lobe cells*, *Astrocyte-like glia*, *Perineurial glia*, *Glia (unresolved)*, *Unknown* and *Photoreceptors*. It never emits *Hemocytes*, *Other neurons* or anterodorsal projection neurons, which pass the vote in no spatial Leiden cluster (*Other neurons* wins 0 of the 30), so only the per-cell labels carry them.

The generic *Kenyon cells* entry (662 optic lobe nuclei never resolved into a named type) is retained only in the whole-atlas mapping and the reference composition. Every Kenyon cell analysis instead uses the 32,672 central brain Kenyon cell nuclei: the Kenyon cell DESeq2 and prevalence tests, the restricted reclassification and the *Large-type* subclusters. We keep anterodorsal projection neurons and *Unknown* separate because they agree with Xenium to different degrees (*ρ* = 0.588 anterodorsal, 0.799 for *Unknown*, 0.622 merged).

#### Which labels each analysis uses

Supplementary Table S1 lists the label source behind each label-dependent analysis, among the per-cell Tangram labels, the cluster-vote labels and the raw 30 Leiden clusters, which carry no cell type name. A per-cell label is the cell’s most probable fine type in a single fit, mapped to the 17 atlas types.

### Cell type annotation by cluster vote

#### Mapping

Tangram2 (Huang et al. 2025) (Tangram below) mapped all 73,463 reference nuclei onto all 1,300,192 spatial cells. We ran it for 500 epochs in cluster mode, which collapses the reference to one profile per fine type. Each side was normalized once from raw counts. We scaled every spatial cell and every reference nucleus to the median total of its modality and took square roots.

The spatial density prior was uniform (*λ_d_* = 1), the setting Tangram recommends for single-cell-resolution data. We set the reference-side density *d*_source_ to each type’s abundance *within its own dissection*. Each of the central brain (53,230 nuclei) and optic lobe (20,233) dissections then keeps the share of weight the uniform prior gives it, which is set by its number of fine types and not by its nucleus count. Tangram2 does not expose this term in cluster mode, so our mapping script supplies it. All other Tangram2 settings are at their defaults.

We fitted this configuration at ten seeds (42–51), each also holding out a different 15 of the 100 shared genes. These are drawn at random from the 81 genes that are detected in at least 15% of spatial cells and are not among five focal genes always kept in training (*Vg-like*, *Kr-h1*, *VgR*, *GAD1* and *apolpp*). The cluster vote below is taken from each cell’s normalized mapping probabilities averaged over the ten fits. Per-cell fine labels are instead taken from the single fits, because the ten-fit mean flattens per-cell calls toward the most abundant types, and statistics computed from the per-cell labels are averaged over the ten fits unless a seed is named.

We chose the input transform and the two density terms from a preregistered grid of fifteen configurations at three seeds each, gated on stability across seeds and on an anatomy floor (each Kenyon cell compartment at least half *Kenyon cells* and the optic neuropils at least a quarter *Optic lobe cells* by vote), and ranked by held-out-gene accuracy. The grid carries three dated amendments, the first made before any grid output existed and the second, which defined the ten-seed stability gate used below, after the single-seed results. No configuration passed the stability gate at single seeds, so the preregistered rule selected none. We took the configuration that passed the anatomy floor with the smallest spread across seeds and averaged ten seeds, which brings its labels within the stability gate on random five-seed subsets of the ten. Anatomy therefore entered the choice of configuration, never a cell’s or a cluster’s label.

#### Vote

Each Leiden cluster is named in two steps from its cells’ most probable types under the ten-fit mean, with fine types mapped to atlas types before counting. First, the cluster takes the winning atlas type if that type holds at least half the cluster, or if it leads the runner-up by at least 1.5-fold while its group also leads the cluster’s groups. Exact ties are undecided. Second, a cluster undecided at the type level takes the winning group if that holds at least half. It is labeled *Mixed* only when undecided at both levels.

Kenyon cell subtypes are held at the group name whatever the vote returns, because the panel cannot name them. It carries only 6 of the 145 distinct top markers of the three de novo *Large-type* subclusters (Supplementary Fig. S23C). Glial subtypes are named, with perineurial and astrocyte-like clusters voting at 0.96 and 0.95 purity. Across the 29 large clusters, group purity has median 0.81 and range 0.39–0.99, and 0 clusters are undecided at both levels.

Per-cell and cluster-vote labels agree on 73% of cells across the 65 sections (Supplementary Fig. S8 shows one section). Of the vote’s *Optic lobe cells*, 89% lie outside every traced region. From expression alone, the vote recovers the Kenyon cell compartments (86–97% Kenyon cells) and resolves the medulla to ∼61% *Optic lobe cells*. It assigns most lamina and lobula cells to glia, so we treat their composition as untested by the vote.

#### Per-cell calls

Averaged over the ten single Tangram fits, the median highest per-cell probability across the 29 candidate classes was 0.244, and 31.3% of cells met both confidence thresholds (Supplementary Fig. S7). The 15 panel genes held out of the seed-42 fit’s training reach mean cosine similarity 0.704 (of square-rooted values), a score separate from the leave-one-out scores below.

We keep the 13 optic lobe subclusters separate in the fit. Pooling them into one profile lowers Kenyon cell *F*_1_ from 0.808 to 0.746, leaves Kenyon cell recall at 0.746 and 0.753, and lowers optic recall from 0.365 to 0.237 (seed 42). Pooling the 29-way per-cell posterior to the 17 atlas types raises median top-1 from 0.244 to 0.531, no more than a random grouping of the same size profile gives (*z* = 1.3).

#### Section margin and detached fragments

For each section, we marked cell positions on a 10 µm grid, applied a morphological closing of 30 µm radius and filled holes to give a tissue mask. A cell’s edge distance is the Euclidean distance from its grid square to the nearest grid square outside the mask. We call a cell detached if its connected component of the mask is smaller than 5% of the section’s largest.

#### Reference data and gene mapping

We matched gene identifiers between the panel (BIMP_vNP3.1) and the reference (BIMP_v4.3) with a curated crosswalk distributed with the code. Of the 101 panel genes, 100 are in the combined reference, which holds only genes detected in both dissections. The missing gene, pro-corazonin (BIMP_vNP3.1_10280), is absent from the optic lobe reference but is tested in the central brain DESeq2.

#### Seed stability of the mapping

We compared the single fits at seeds 42, 43 and 44, which also redraw the 15 held-out genes. Per-cell labels are unstable. Pooled to the groups, two seeds assign the same group to 62.8% of cells on average. The changes fall mostly on small groups: 6.0% of *Other neurons* calls persist at another seed, against 79.8% of Kenyon cell calls.

The cluster vote is stable, agreeing between seeds on 94.9% of cells (at least 93.3%). Kenyon cell *F*_1_ against the calyx is 0.920 at each of the three seeds, against 0.791–0.842 for the per-cell argmax. Cluster-vote shares at the three seeds are 25.7% for Kenyon cells at each, 33.7, 30.0 and 30.0% for glia, 40.6, 38.7 and 40.6% for *Optic lobe cells* and 0.0, 5.6 and 3.7% for *Mixed*; the ten-seed labels give 25.7, 33.7 and 36.6%, with no *Mixed*. At every seed the Kenyon cell queen–worker difference stays below within-brain variation (at most 0.93 times the within-brain SD).

Reproducibility alone comes from aggregation. With plain majority labels, the same cells in random groups of exactly the Leiden cluster sizes are at least as reproducible across seeds (99.996% against 98.7% for the Leiden clusters; 20 draws). Accuracy comes from the real clusters. Kenyon cell *F*_1_ against the calyx is 0.920 under the Leiden grouping (mean of three seeds) and 0.000 under random groups.

In the optic neuropils, the cluster votes of the three seeds agree pairwise on 94.8–99.6% of cells. *Optic lobe cells F*_1_ against the traced neuropils is 0.132–0.137 at every seed, and no caste claim rests on that label.

#### Gene imputation and leave-one-out cross-validation

For leave-one-out cross-validation (LOO-CV), we ran Tangram separately in cell mode, with a uniform density prior and no reference-side density, restricting reference counts to the shared genes and normalizing both sides as for the cell type mapping. Cross-validation used 500 epochs, 100,000 spatial cells and a reference subsample of 14,564 nuclei (up to 15,000, with an equal quota per cell type capped at each type’s size).

We held out each of the 100 shared genes in turn, retrained on the other 99, and scored predicted against measured expression by cosine similarity (median 0.67; Supplementary Fig. S5A). Any two brain-wide maps share the tissue outline and cell density, so the null is the similarity between all 4,950 pairs of unrelated measured genes (median 0.380). Scores fell with reference sparsity, the fraction of zero-count nuclei (Spearman *ρ* = −0.84; Supplementary Fig. S5C).

The browsable atlas also carries an inferred transcriptome. The cell type mapping (cluster mode) also projects reference expression onto every Xenium cell, adding 9,610 inferred genes to the 100 measured ones. These are the reference genes detected in at least 1% of nuclei of at least one fine type, plus the neuropeptide precursors and panel genes present in the reference. A cell’s inferred value (from the seed-42 fit) is its Tangram mapping weights over the types, on the cell’s mapping scale, multiplied by the per-type sums of the square-root-transformed normalized reference counts. The viewer flags these values as inferred, and only the leave-one-out scores bear on their reliability.

### Marker gene tables

We ranked genes for each of the 17 atlas types in the snRNA-seq reference with Scanpy (Wilcoxon rank-sum test of each type against all other nuclei). We kept the 500 top-scoring genes per type and report Cohen’s *d* beside the score, because the score grows with the number of nuclei (Supplementary Data 14).

The regional counterpart covers measured and inferred genes. Measured (panel) genes are scored on their Xenium counts (one pass of total-count normalization and log(1 + *x*)). For every other gene, each cell receives its expected reference expression: its Tangram cell type probabilities (seed-42 fit) applied to each type’s mean square-rooted, total-count-normalized expression, without the mapping’s per-cell scale factor. For each traced region (the seven statistical regions and the central complex), we compared its cells with the other cells on sections traced for that region, so an untraced section never counts as outside it (except for the antennal lobe; see above). We ranked all 9,710 genes by Cohen’s *d* over the 1,300,192 cells and labeled each *Measured* or *Inferred* (Supplementary Data 15 and 16). An inferred gene ranks highly when the region’s cell types express it in the reference, so these lists are candidates to test, not spatial measurements. We report no *P* values for the regional ranking, because cells within a section are not independent and each caste is a single brain.

### Cross-modal concordance between snRNA-seq and Xenium

#### Anatomy recovery from reference markers

We scored ten Kenyon cell markers, defined entirely within the snRNA-seq reference, against traced Kenyon cell versus optic anatomy by set-level area under the receiver operating characteristic curve (AUROC; results in Supplementary Fig. S9A). Kenyon cell soma tissue carries 2.34× the area-normalized transcript counts of surrounding tissue, so the null is 1,000 random ten-gene sets matched to the markers’ expression abundance rather than 0.5. Of cells with the cluster-vote Kenyon label, 91.9% lie inside a Kenyon cell compartment, and 92.2% of Kenyon-compartment cells carry it.

The test does not extend to *Optic lobe cells*. Optic markers give AUROC 0.163–0.174 against nulls of 0.080–0.084 (*P* = 0.048–0.060). This signal disappears (*P* ≈ 0.32–0.34) when expression is scored as within-cell composition, which removes soma-density differences, while the Kenyon cell gain over its null grows 4.5-fold (0.069 to 0.313). Only three optic markers clear a reference AUROC of 0.80, against all ten Kenyon markers, and the panel’s optic-informative genes are pan-neuronal (*syntaxin 1A*, *VGlut*, *VAChT*, *eEF-1α*, *Hsp90*).

Within the optic lobe, where density cannot confound the test, we scored markers of each reference subcluster on medulla versus lobula cells. Markers of six of the 12 testable subclusters exceed their nulls in the same direction in both brains (best OL_12, AUROC 0.879 vs. null 0.727). None survives Benjamini–Hochberg correction across 19 marker sets (12 subclusters plus 7 controls), so we report this signal as suggestive.

#### Spatial organization of transferred labels

Within each section, we computed the fraction of spatial 10-nearest-neighbor edges joining two cells with the same per-cell Tangram label (results in Supplementary Fig. S9B). The null permutes labels within the section, holding positions and label composition fixed. It does not remove a label’s concentration in one compartment, so the statistic includes anatomical concentration and does not indicate structure finer than anatomy.

#### Gene-specificity concordance (Yanai’s τ)

To test whether the modalities agree on how cell type specific each gene is, we computed Yanai’s *τ* per gene within each modality, using the 30 joint Leiden clusters for Xenium and the reference’s own curated labels or de novo clusters for snRNA-seq, so that no label crosses modalities, and correlated *τ* across genes against a wrong-partition null in which the snRNA-seq nuclei are regrouped at random into groups of the same sizes (500 draws; results in Supplementary Fig. S9C). Against the reference’s curated labels, *ρ* = 0.495 (major types) and 0.521 (fine types), +0.31 and +0.33 over the null (*P* = 0.002). With de novo clusters on both sides, the correlation exceeds a random partition of the same shape at resolutions 0.3 and 0.5 but not at 1.0 (*P* = 0.032, 0.044 and 0.36).

#### Expression concordance across genes, per gene and per cell type

For each modality, we normalized counts to counts per million, log1p-transformed them, and averaged them within each atlas type with at least 100 cells (or nuclei). The crosswalk above maps no two probes to one identifier, giving 100 shared genes. We scored three levels by correlation between modalities.

1. Bulk: each gene’s mean expression across atlas types (Spearman).
2. Per gene: each gene’s profile across atlas types (Spearman and Pearson), excluding genes with zero variance in either modality.
3. Per cell type: each shared atlas type’s 100-gene vector (Spearman).

Because six atlas types are Kenyon cell populations, we also scored agreement on each gene’s top-expressing type after pooling to the groups. The Xenium labels are per-cell Tangram labels derived from the same reference, so these comparisons are optimistic.

Results are in Supplementary Fig. S10. Per-gene agreement (median *ρ* = 0.719) is weaker than agreement within atlas types, and the modalities name the same top-expressing group for 51 of the 100 genes (Cohen’s *κ* = 0.383). Part of this gap is expected, because Xenium counts cytoplasmic and nuclear transcripts, whereas snRNA-seq retains mainly nuclear transcripts (Bakken et al. 2018).

The mapping that labels the Xenium cells was trained on 85 of the 100 shared genes, so we also scored the 15 it held out. On these, per-gene agreement holds (median *ρ* = 0.766, against 0.693 on the 85). The held-out genes are all detected in at least 15% of spatial cells, so this comparison does not cover the sparsest genes. Agreement on mean expression (*ρ* = 0.38, *P* = 0.29), within atlas types (median *ρ* = 0.600) and on the top-expressing group (7 of 15 genes, *κ* = 0.259) is weaker.

All eight cell types with an unambiguous expected territory occupy it (the six Kenyon cell entries in the three Kenyon cell compartments, and Photoreceptors and *Optic lobe cells* in the optic neuropils). In a weaker, panel-wide test, the modal territory of every atlas type clears the atlas-wide baseline by at least 1.25-fold.

#### Joint embedding and cross-modal mixing

We embedded the reference (central brain and optic lobe concatenated) and 80,000 Xenium cells, stratified by atlas type, separately and jointly on their shared BIMP_v4.3 genes (normalized to 10,000 total counts and log-transformed, no highly-variable-gene selection, scaling clipped at 10, PCA with up to 40 components, *k* = 15 neighbor graph, UMAP, seed 0). Mixing is the fraction of each cell’s 15 nearest joint neighbors from the other modality, scored on the joint PCA before and after Harmony on modality (harmonypy, at most 25 iterations). It is 0.013 against 0.499 for perfect mixing at the observed modality ratio, and Harmony raises it only to 0.091. Each type’s modality balance ranges from 0.10 to 0.50, violating Harmony’s assumption of shared composition. No cross-modal claim rests on this analysis.

#### Panel-restricted re-embedding of the reference

We embedded each reference atlas (central brain, optic lobe) twice from the same matrix with an identical pipeline and seed, once on all detected genes and once on the panel genes only. Local reorganization is the fraction of each nucleus’s 15 nearest neighbors shared between the two embeddings, against the chance value for two independent 15-neighbor draws. Separability is the mean silhouette of the atlas’s own labels (Supplementary Fig. S2).

#### Panel-only classification of reference nuclei

To measure how much cell type information the panel carries, we trained a multinomial logistic regression (scikit-learn; *C* = 1, up to 3,000 iterations, standardized expression) on the 100 panel genes in the combined reference. Nuclei were labeled by the 17 atlas types, excluding types with fewer than 40 nuclei, and split 70/30, stratified by type, with a fixed seed. Balanced accuracy is the mean per-type recall on the held-out 30%, and chance is a stratified-random classifier on the same split. The panel reaches 0.75 balanced accuracy (0.06 at chance), against 0.93 with all 10,469 genes of the combined reference.

### Differential cell type abundance

We tested for composition differences with scCODA (Büttner et al. 2021) in pertpy (Heumos et al. 2026), a Bayesian Dirichlet-multinomial model with a spike-and-slab prior. We counted the seven cluster-vote labels in each section (30 queen, 35 worker). The reference category was the most abundant label, *Optic lobe cells* (37.0% of queen cells and 36.2% of worker cells). Inference used the No-U-Turn Sampler (500 warmup and 1,000 sampling iterations). We report log_2_ fold change (worker/queen) for credible labels (pertpy gives non-credible ones a shared placeholder).

scCODA treats each section as one sample, but the sections come from one brain per caste. A credible effect at FDR 0.05 therefore describes these two brains and does not support a caste-level claim.

We refitted with five reference categories, including scCODA’s automatic choice, and five sampler seeds. *Photoreceptors* were credible in all 25 fits (log_2_ fold change −1.08 to −0.96, queen-leaning), and no other label in any. In the main fit, *Unknown* cells came closest (inclusion probability 0.88, worker-leaning), followed by perineurial glia (inclusion probability 0.481, queen-leaning; 0.44–0.85 across reference categories and sampler seeds). Across the 65 sections, the photoreceptor share tracks the section’s lamina share (ordinary least squares, *P* = 0.005). With lamina share in the model the caste term is −0.25 percentage points, so the call follows lamina coverage rather than caste. The regression pools serially adjacent sections of the two brains, which are not independent, so its *P* value is descriptive.

We then compared the caste difference with variation within one brain, dividing each label’s absolute difference between the queen and worker mean section shares (Fig. 3B) by the mean of the two brains’ standard deviations across sections. The ratio is 0.10 for *Optic lobe cells*, 0.31 for glia, 0.93 for Kenyon cells and 0.52 for photoreceptors. *Unknown* cells reach 2.38 (worker-leaning; scCODA inclusion probability 0.88, not credible). Composition estimates also depend on the labeling scheme (Supplementary Fig. S14).

### Differential gene expression

We compared queen and worker expression within each region of the spatial atlas, averaging log-normalized expression over the region’s cells in each section to give one pseudobulk replicate per section. We dropped region–section combinations with fewer than 5 cells and tested a region only if it had at least 3 qualifying sections per brain. All sections of a caste come from one brain and are pseudoreplicates, so we report two effect sizes per gene and region and no *P* value.

The first is the log_2_ ratio of mean log-normalized expression, log_2_((*x̅*_worker_ + 0.01)/(*x̅*_queen_ + 0.01)), where *x̅* is a brain’s mean of per-section means. As a ratio of log-scale means, it is smaller in magnitude than a count fold change. The count-based estimators of Supplementary Figs. S1C and S20 are defined in their captions. The second is the slice consistency, the rank-biserial correlation of the two brains’ section means from the Mann–Whitney *U* statistic. It is +1 when every worker section exceeds every queen section, and it measures consistency across sections, not a caste-level effect.

Fold changes are queen/worker in the snRNA-seq and cross-modal analyses (Supplementary Fig. S20) and worker/queen in the regional spatial analyses. Across the panel, we correlated the replicated snRNA-seq caste effects with the spatial caste contrast of the matching cells (per-section pseudobulk log_2_(CPM + 1), queen minus worker; Kenyon cells and glia by cluster-vote label). The two correlate positively (Spearman *ρ* = 0.38 whole brain, 0.30 Kenyon cells, 0.32 glia). They share direction for 58%, 64% and 59% of genes, respectively, so sign agreement is close to chance in the whole brain and in glia. Panel genes significant in the snRNA-seq reference share direction in the spatial atlas in 4 of 4 whole-brain, 3 of 3 Kenyon cell and 5 of 6 glial cases.

### Replicated caste differential expression in the snRNA-seq reference

#### Samples and fits

In each trial the queen and worker samples (two pooled bees each) shared one GEM-X channel. Besides the whole brain and each pooled class, we fitted the central brain fine types that pass the nucleus filter (Methods). These are four glial, five Kenyon cell and one projection neuron type, *Unknown*, *Other neurons*, hemocytes and photoreceptors. Optic lobe types come from one pooled sample per caste and were not tested, except photoreceptors, which occur in all six samples (Supplementary Fig. S13C).

Log fold changes are unshrunk maximum-likelihood estimates. Benjamini–Hochberg correction (Benjamini and Hochberg 1995) is applied within each cell type after independent filtering. With two residual degrees of freedom, dispersions rest mostly on the fitted trend. We therefore use adjusted *P* values to rank genes and set the FDR threshold, not as calibrated evidence. With three samples per caste, exact permutation and Mann–Whitney tests cannot reach a two-sided *P* below 0.1, so where they appear we also give effect sizes.

#### Subtype composition and hormone-pathway genes

To test whether subtype composition drives the glial and Kenyon cell DEG lists, we rebuilt each sample’s pseudobulk from its own per-subtype profiles at the mean composition of the six samples and refitted. This retains 634 of 671 glial and 203 of 222 Kenyon cell DEGs (FDR < 0.05, same sign). Composition alone predicts a median |log_2_ FC| of 0.03 for the glial DEGs, against an observed 1.08.

Before looking at the results, we fixed a list of juvenile hormone and ecdysone pathway genes from their *D. melanogaster* orthologs. Of these, 30 were tested in Kenyon cells, and only *Krüppel homolog 1* (*Kr-h1*) passed FDR 0.05, up-regulated in queens (log_2_FC = +0.99, *P*_adj_ = 2.3 × 10^−4^; Supplementary Fig. S13D).

For the receptors (*EcR*, *usp*, *gce*, *Tai*), a 1.4- to 1.5-fold change would have been detected with 80% power. We computed power with the normal approximation, in which the detectable log_2_ fold change is (*z*_crit_ + *z*_0.80_) times the gene’s standard error and *z*_crit_ is the smallest |*z*| passing FDR 0.05 in Kenyon cells. Most synthesis and degradation enzymes were tested but are expressed too sparsely in brain for useful power (minimum detectable change above 2-fold). *spok*, *sad* and *shd* were not tested.

#### Control for cytoplasmic content

To test whether the queen-biased signal reflects cytoplasmic content, we refit the ∼ trial + caste model after removing the 37 mitochondrial-encoded and 73 cytosolic ribosomal-protein genes and recomputing size factors. Pooled glia gave 652 DEGs (671 originally; 75.5% queen-biased; Jaccard 0.95 with the original list), Kenyon cells 223 (222 originally; 69.5%; Jaccard 0.98) and the whole brain 368 (366 originally; 73.4%; Jaccard 0.96). The *path*-like (003962) signal in all four glial types, *Kr-h1* in Kenyon cells and the top 20 DEGs of glia and Kenyon cells stayed significant.

#### Gene names and figure panels

Supplementary Fig. S13 names a gene by its symbol elsewhere in the paper, else as its caption describes. Reciprocal best hits used DIAMOND blastp of BIMP_v4.3 proteins (*e* ≤ 10^−10^, ≥ 30% query coverage), requiring the second-best FlyBase gene to score below 0.9 of the best bitscore. In its panel F, an annotated gene is one with an NCBI product name, and genes shown for an earlier type are skipped.

In Fig. 6A, 2,176 to 4,037 genes per pair pass the baseMean filter (Methods). Averaged across the six annotated neuronal subtypes in panel B, 64% of DEGs are queen-biased and 36% worker-biased, a weaker queen lean than in glia.

For projection neurons and other neurons, the observed DEG counts (44 and 64) fall within the range obtained when the caste labels of one trial pair are swapped (7, 24 and 136 for projection neurons; 3, 86 and 1 for other neurons). The glial count (671, against 71, 1 and 0) and the Kenyon cell count (222, against 16, 11 and 19) clearly exceed it. With three trial pairs, the observed labeling and the three single-pair swaps are the only distinct labelings up to exchanging the caste names, so the smallest *P* this comparison can give is 0.25, and we report it descriptively. A refit on the uncorrected Cell Ranger counts gives the same sign for nearly all DEGs, and glia remain the largest and mostly queen-biased set.

Panel C labels give the BIMP v4.3 symbol and product description, with the six-digit identifier for lncRNAs. Gene 004137 (*Hsp90*, heat shock protein 90) is the gene the Xenium panel calls *Hsp83* (LOC100749195), not the gene annotated as heat shock protein 83 (001975).

#### Expression programs

We used *k* = 50 for the joint cNMF, and program numbers refer to that factorization. Programs 18 and 7 have no significant GO term, so Fig. 6D labels them by their top genes (transporters and oxidoreductases for program 18; extracellular matrix, Notch and Rho signaling genes for program 7).

The correlation *ρ* in panel D also uses genes removed by independent filtering. It is modest in the cell types with the largest usage effects (*ρ* = 0.37, −0.23 and 0.31 for programs 20, 6 and 18), so individual DEGs do not fully capture the programs. With three trial pairs only 8 relabelings exist, so the smallest attainable permutation *P* is 0.25, and the label-swap comparison is descriptive. Under a stricter replication rule (mean at least 0.8 SD, weakest trial at least 0.4 SD, usage at least 1%), 6 of the 9 program × cell type calls remain, all glial.

#### Vitellogenin

Four BIMP_v4.3 genes carry a vitellogenin annotation: three are described as “vitellogenin” and one, 001668, as vitellogenin-4. 005500 (*Vgn*) is the 1:1 ortholog of *Apis mellifera Vgn* (NCBI GeneID 406088). 001050 (*Vg-like*) and 001051 are short paralogs that retain only the N-terminal lipid-binding domain. The Xenium panel targets *Vg-like* and 001668 (vitellogenin-4) but not *Vgn* (Supplementary Fig. S18), so canonical *vitellogenin* is measured only by snRNA-seq.

*Vg-like* is detected in 1.6% of central brain nuclei and is not caste-differential in any cell class (per-class *P*_adj_ 0.83–1.00; whole brain *P*_adj_ > 0.99). *Vgn* is queen-biased (whole brain log_2_FC = +5.26), but most of its reads come from non-neural tissue in the queen dissections. Just 38 of 24,004 queen central brain nuclei carry two-thirds of queen *Vgn* UMIs, and 13 of them carry half. These 13 have a fat-body profile, with a Kunitz-type protease inhibitor and, in 12 of them, *apolipophorin*. No central brain hemocyte carries *Vgn*. Its reads are concentrated in a few nuclei and the trial-1 queen sample is nearly empty of them, so its dispersion, estimated from six samples with two residual degrees of freedom, is unreliable. We therefore give *Vgn* no *P* value. Refitting without the 13 nuclei changes the whole-brain list (366 to 364) and the Kenyon cell list (222 to 219) and leaves every other class unchanged. It keeps all 81 genes that are queen-biased in at least three cell classes.

#### Software version check

For the 14 fine types fitted on all six samples, an independent PyDESeq2 v0.5.2 run on the same pseudobulk counts fitted the same genes as v0.5.4, with Wald statistics agreeing at Pearson *r* ≥ 0.9995. DEG counts differed by at most three genes per type.

### The generic Kenyon cell entry

We tested whether the reference’s generic *Kenyon cells* entry changes how Kenyon cells are labeled. The entry takes 26,213 spatial cells (2.02% of the atlas), a minority of the atlas’s Kenyon cells (252,286 cells land on one of the four named types instead). Its correlation to the cells it wins (0.760) is slightly above that of the named Kenyon subtypes (0.633–0.720). We rebuilt the combined reference without the entry and reran the mapping at three seeds. Inside the traced calyx compartments, the share of cells with any Kenyon label in the single fits went from a mean 75.95% (range 74.26–78.97%) to 73.68% (68.12–79.37%), less than the seed spread. The released cells went to *Large-type* Kenyon cells, not *Other neurons*. We retain the entry as part of the reference annotation.

### Kenyon cell subtype mapping

The six Kenyon cell populations are nearly collinear on the panel. Their pseudobulk profiles have median Pearson *r* = 0.95 over the fifteen pairs (range 0.91–0.97), against 0.69 for pairs of non-Kenyon atlas types. For these profiles, raw counts are summed per population, CPM-normalized on the full transcriptome, log1p-transformed and restricted to the 100 matched panel genes. Per-cell atlas-type labels carry almost no information about a cell’s Kenyon cell compartment (Bayes ceiling 0.470 against a 0.437 majority baseline).

We asked whether the Large-type compartment holds recoverable subpopulations. We subclustered the 17,553 *Large-type* nuclei of the six-sample central brain reference into three de novo subclusters on the Harmony-integrated (Korsunsky et al. 2019) principal components (batch key sample). Leiden resolution 0.05 was the only value in a 0.05–0.4 sweep giving exactly three.

We did not use a separate *Large-type* dataset (13,442 nuclei). The treatment and control arms of an immediate-early-gene experiment supply 58% of its nuclei, and it is 90.4% worker, with all queen nuclei from one library.

To check recoverability, we clustered two disjoint random halves of the 17,553 nuclei from scratch (new highly variable genes and PCA, without Harmony). Each half yields three subpopulations, and a classifier trained on one half’s clustering recovers the other’s at an adjusted Rand index of 0.891. The silhouette on the Harmony-corrected PCs is 0.156, which indicates a continuous partition, so we describe three recoverable subpopulations rather than discrete groups.

The caste balance of the subclusters is weak evidence, because Harmony on sample removed within-type caste structure in the reference. Each subcluster is 47–53% from either caste, and sample predicts subcluster at a ceiling of 0.500 against a 0.496 majority baseline. Subcluster proportions (1/2/3) are 48.2/37.3/14.5% in queens against 50.9/36.5/12.6% in workers. This is within the sample-to-sample range, with the three queen samples spanning 41.3–53.5% on subcluster 1 and the three worker samples 45.0–55.0%.

We mapped the three subclusters with Tangram onto the cells of the Kenyon cell compartments, giving each cell a probability vector over the three (argmax for discrete calls). Figure 4F and **G** color this vector as an RGB blend whose saturation is set by the excess probability over uniform, so a near-uniform cell appears white.

The Large-type compartment argmax shares differ between brains (33.6/50.8/15.6% queen vs. 28.9/39.1/32.0% worker), but the gap behaves as a technical difference. Cells called Hemocytes or Other glia by the whole-atlas run, and cells in the other Kenyon cell compartments, show the same gap. In the whole-atlas mapping over 29 types, the largest caste difference in any type’s share of the same cells is 2.4 pp in the Large-type compartment and 5.2 pp across all three, against 16.4 pp and 17.1 pp under the three-way projection. The gap grows with mapping confidence (7.4 pp in the least confident fifth of cells to 28.4 pp in the most confident). Without Tangram it persists at about half the magnitude (6.8 pp when cells are called by Pearson correlation with the subcluster mean profiles). Restricting to Kenyon-lineage or whole-atlas *Large-type* calls, or stratifying by transcript count, does not remove it. We therefore report the composition in Fig. 4 descriptively, without a caste interpretation.

#### Classical Kenyon cell subtype proportions in the replicated arm

The classical subtypes are present in every sample of both castes (*n* = 3 snRNA-seq samples per caste, generic entry and *Other Kenyon cells* excluded). The proportions are *Large-type* 57.2% in queens against 55.6% in workers (Hedges’ *g* = +1.0), *Small-type* and *Middle-type* together 28.4% against 35.5% (*g* = −4.4), and *Class II* 14.4% against 8.9% (*g* = +3.2). The samples of the two castes do not overlap on either proportional measure. Three per caste cannot separate a caste effect from sample-to-sample variation, so we report no *P* value.

#### Spatial ordering of the Large-type subcluster axis

Among Large-type compartment cells called subcluster 1 or 2 (*n* = 109,983), we scored how well each covariate separates the two calls (|AUROC|). Distance to the nearest Small-type compartment cell is the strongest at 0.808, with the same direction in each brain (queen 0.810, worker 0.810). Cell and nucleus area follow at 0.62. By contrast, total transcript count (0.51), section depth (0.51) and the RNA-count-based spatial density (0.59) are near chance, so the ordering does not reflect capture efficiency or packing.

#### Measured markers of the subcluster zones and their caste comparison

Fig. 4H and I use measured Xenium detection (at least one transcript of the gene in a cell), not the projection. Each Large-type compartment cell was given its distance to the nearest Small-type compartment cell in the same section. The detection curves pool every Large-type compartment cell in every section (queen 69,774 cells in 30 sections, worker 75,041 cells in 35) and are smoothed with a Gaussian kernel of width 0.1 in log_10_ distance; bands are 95% bootstrap intervals over sections. The queen-to-worker ratio compares pooled detection fractions within and beyond 120 µm of the core. Within 30 µm of the core a median 75% of queen and 37% of worker cells per section detect *sNPF*, and the queen-to-worker ratio is 2.0 within 120 µm and 1.0 beyond.

Large-type compartment cells far from the core include cells that express Small-type markers, so we also computed the ratio on cells whose restricted-mapping argmax is Large. It is 2.05 within 120 µm and 1.43 beyond (section-bootstrap interval 1.24–1.67). Among these cells a smaller queen excess remains beyond 120 µm. The interval resamples sections within each brain, not animals. The queen excess is therefore largest near the core.

Counting only nuclear transcripts (quality value ≥ 20), the ratio within 120 µm of the core is 2.5. Using all transcripts and excluding cells within 20 µm of the core, it is 2.1. Excluding cells that the restricted mapping assigns to the Middle-type population, or the quarter with the highest Middle-type probability, leaves it at 2.02 and 1.98. The *Oamb* gradient is unchanged after excluding cells within 30 µm of the Class II compartment.

Three panel genes enriched in the Small-type core (*oct-β3R-like*, panel identifier 009612, *Nmdar2* and *5-HT2A*) decline within 10–20 µm of it and show no queen excess. We ranked panel genes detected in at least 15% of Small-type compartment cells (excluding *sNPF* and *Oamb*) by their Small-/Large-type detection ratio. Besides these three, the top five included a muscarinic receptor (*gar-3*, 005208), which also shows no queen excess, and *oct-β1R* (009611), the most widely detected of these genes in Small-type cells, which we treat separately. It is detected in 5.5–8.9% of Large-type cells at 60–120 µm. It declines with distance, stays above its background level to about 60 µm in the queen and 30 µm in the worker, and shows a queen excess at 20–60 µm. Excluding *oct-β1R*-positive cells leaves the sNPF queen excess within 120 µm of the core (ratio 1.88), and distance to the core still separates subclusters 1 and 2 (AUROC 0.807). *sNPF* detection, by contrast, is flat over 0–30 µm in the queen and declines only slightly in the worker.

For the example maps, we found each Small-type core by single-linkage clustering (120 µm) of Small-type cells within a section. We scored each lobe by how many of 16 angular bins around the core center (40 to 200 µm) hold at least five Large-type cells. In the section of panels F and G, each caste is represented by the lobe with the largest share of its rarest subcluster, among lobes with coverage of at least 0.6 and 300 Large-type cells. Maps smooth detection with a 16 µm Gaussian. Across all 253 lobe cross-sections, the within-lobe rank correlation between detection and distance had the expected sign for *Oamb* in 100% of lobes and for *sNPF* in 99% (queen) and 96% (worker).

The snRNA-seq comparison counts nuclei with at least one *sNPF* or *AChE* count, per sample and subcluster. It compares the three queen and three worker samples descriptively with Welch and trial-paired *t* tests, with no correction across subclusters or genes. *Oamb* is detected in 36.9% of subcluster 1 nuclei against 3.9% and 7.0% of subclusters 2 and 3. *AChE* is detected in 30.2% of subcluster 3 nuclei against 13.3% and 8.7% of subclusters 1 and 2. Per sample, 18.7, 18.3 and 27.2% of queen subcluster 2 nuclei detect *sNPF*, against 5.9, 0.3 and 0.3% in workers. *AChE* is detected in a mean of 34.3% of queen subcluster 3 nuclei against 24.4% in workers, higher in the queen sample in each of the three trials.

#### Restricted reclassification of the named Kenyon cell types

Fig. 4**B** uses a separate projection onto the five named Kenyon cell populations of panel **A**. The query is restricted to Kenyon cell compartment cells. The reference is the central brain atlas filtered to the five types (32,672 nuclei, without the generic *Kenyon cells* entry). The settings are those of the Large-type subcluster run (the atlas mapping’s square-root input on both sides, uniform spatial prior, reference type abundance as the reference-side density, cluster-sum reference expression, 500 epochs, seed 42). Renormalizing the unrestricted whole-atlas mapping onto the same five columns instead gives *Large-type* 94.8% of the pooled compartments. This matches its rank as the largest reference population (53.7% of nuclei).

The restricted reclassification has a median top renormalized probability of 0.841 (6.1% of cells below 0.5), against 0.671 (14.2%) for the Large-type subcluster projection. Each named type dominates the compartment of its own name in both brains (*Small-type* 63.5%/61.2%, *Large-type* 77.8%/81.4%, *Class II* 57.7%/64.9%, queen/worker).

The design forces every queried cell onto a Kenyon population, so we ran the identical projection on the optic neuropils as a control (115,153 cells, 0.12% called any Kenyon cell type by the most probable type under the ten-fit mean of the unrestricted run, against 91.31% inside the Kenyon cell compartments). Under restriction, the association between compartment and call (Cramér’s *V*) rises from 0.211 to 0.713 in the Kenyon cell compartments but falls from 0.402 to 0.252 in the optic neuropils, against a label-shuffle floor of 0.003. One restricted run of both, as in Supplementary Table S2, gives 0.394 for optic and 0.757 for Kenyon.

The control reaches median confidence 0.675 (15.4% below 0.5) and roughly reproduces the reference rank order, so neither confidence nor rank order validates the projection. Its compartment assignment also changes between brains, with the lamina going from *Small-type* in the queen to *Large-type* in the worker. Panel **B** therefore rests on the compartment correspondence and its replication in both brains.

Cells inside a Kenyon cell compartment carry 4–8× the whole-atlas Kenyon cell probability mass of optic or unannotated cells (Supplementary Fig. S25A). Non-Kenyon cells inside this anatomical mask are forced onto a Kenyon label, which adds noise to the compartment majorities.

### Compositional data analysis

We compared Large-type subcluster composition between castes over the 30 queen and 35 worker sections with at least 100 Large-type compartment cells. We replaced zeros additively (*ɛ* = 10^−6^), applied the centered log-ratio (CLR) transform and took the Aitchison distance as the Euclidean distance between CLR vectors (Aitchison 1982; Aitchison et al. 2000; Gloor et al. 2017). We describe these compositions without a test, because the sections come from one brain per caste.

Panels **F** and **G** use the Large-type subcluster projection over all three Kenyon cell compartments with no cell type gate (331,816 cells, 144,815 of them in the Large-type compartment, the cells of panel **I**). Compartment membership is the flag stored with the projection, so these counts differ slightly from the region counts above. We chose the section shown in **C**, **F** and **G** from six candidates because it had the most complete, well-separated calyx cups and the most Kenyon cell compartment cells in both brains.

### Regional structure of the atlas: cell type diversity and region prediction

Both analyses use the combined atlas (1,300,192 cells) and the label sources of Supplementary Table S1.

#### Regional cell type diversity

We asked which of the seven statistical regions hold the most and the fewest cell types, using only cells in exactly one region and labeling each cell both by the cluster vote pooled to its groups (*Kenyon cells*, glia, *Optic lobe cells*, *Unknown* and photoreceptors) and by its raw Leiden cluster (30 clusters). For each labeling we computed Shannon and Simpson diversity, richness (labels above 1% abundance) and evenness, rarefied to a common *N* and averaged over 200 subsamples drawn without replacement; the 95% intervals give the spread of these rarefaction subsamples. *N* was 5,108 cells (the smallest region) for the whole brain and 2,316 for each caste.

A label-free measure, the mean pairwise distance between cells in the first 20 principal components, was rarefied to *N* = 2,000 over 50 subsamples. It is not batch-corrected between the brains, but its region ranking holds within each caste, except that the antennal lobe ranks second in the worker.

The three measures differ in scale, so we compare rankings only. All three place the medulla highest and the Small-type compartment among the three lowest regions; the lobula is also among them by the pooled vote and pairwise distance, but not by the raw clusters. The pooled vote puts the lobula lowest, pairwise distance and the raw clusters the Small-type compartment.

The vote rankings of the lamina and lobula are partly labeling artifacts. The vote assigns 89.8–91.9% of lamina cells and 97.4–98.7% of lobula cells to astrocyte-like glia, so these two regions look like single-type glia. The bands come from resampling cells, not sections. They shrink toward zero where *N* equals the region’s cell count (the worker lobula, 2,316 cells) and do not measure variation between sections.

Fig. 3D splits the rarefied diversity by caste across Hill numbers (Hill 1973; Jost 2006). For the pooled vote, at *q* = 1–3 both castes rank the medulla first and the Class II compartment second. The caste direction holds from *q* = 0.25 to *q* = 3 in every region. Unrarefied diversity per section and region gives the same ordering (205 queen and 222 worker units of at least 30 cells).

#### Predicting anatomical region from cell type composition

The models, cross-validation schemes and null are described in the main Methods and Supplementary Fig. S12.

#### Models

A cell’s features are the atlas-type fractions among its 20 nearest neighbors, drawn from all cells of its section. All models are multinomial logistic regressions (scikit-learn, up to 2,000 iterations) and use no spatial coordinates. Leave-section and blocked cross-validation (CV) splits hold out 30% of sections (seeds 0–2). We use per-cell Tangram labels because the regression needs all 17 atlas types for every cell. These labels are noisy for classes the panel resolves poorly, so we do not interpret the per-type weights.

A geometry model replaces composition with the mean and maximum distance to the *k* nearest neighbors and the neighborhood means of cell area, nucleus area, transcript count and gene count. It omits nucleus count, which is undefined for every worker cell and would identify the brain.

Neighborhood composition predicted region with accuracy 0.710 under leave-section CV, against 0.442 from a cell’s own atlas type and a majority-class rate of 0.317. Blocked CV gave 0.712, cross-brain transfer 0.712/0.683 and within-section permutation 0.323. Accuracy rose with neighborhood size up to *k* = 40.

The geometry model reached 0.734 accuracy and also led on balanced accuracy (0.657 vs. 0.602) and macro-*F*_1_ (0.673 vs. 0.611). It is carried by transcript density and reaches 61.8% without the transcript-count features. Per-region *F*_1_ for every model is in Supplementary Fig. S12A.

#### Expression clusters

Replacing the atlas types with the 30 Leiden clusters, which are computed from expression alone, raised accuracy to 0.927 (balanced accuracy 0.884, or 0.889 when refit in the fold-wise script below). Cluster identity alone predicted region at 85.6%. Five clusters of at least 100 cells have more than 90% of their region-assigned cells in a single region, and together they hold 44.3% of the cells in exactly one region. The clusters recover the three Kenyon cell compartments much better than the atlas types do (Supplementary Fig. S12A).

The clusters were fit once over all cells, so we also rebuilt them inside each split. We ran principal components and Leiden (resolution 3.0) on a 60,000-cell subsample of the training sections, giving 26–27 clusters. We assigned every other cell to the nearest training centroid in training principal-component space. Over three splits this gives 0.933 accuracy (±0.002 s.d.) and 0.889 balanced accuracy (±0.006), against 0.927 ± 0.000 and 0.889 ± 0.003 for the pooled clusters in the same script. At resolution 2.0 the fold-wise clustering gives 15–21 clusters, close to the 17 atlas types, and still reaches 0.930 ± 0.003 accuracy and 0.869 ± 0.005 balanced accuracy, against 0.640 and 0.554 for the atlas types in that script.

#### Three-dimensional variant

This variant also draws neighbors from adjacent sections, which supply 29.6% of them. It puts *z* (serial index times 10 µm) on the scale of (*x, y*) in aligned camera pixels (0.2125 µm/px) with the factor 4.705882. It scored below the two-dimensional model under leave-section CV (accuracy 0.677 vs. 0.710) and blocked CV (0.679 vs. 0.712; Supplementary Fig. S12D).

#### Benchmarking caste effect sizes against within-brain variation

For each of the eight regions and 101 panel genes, we took the mean log-normalized expression of each section with at least five cells in the region and averaged it over each brain’s sections. The caste contrast is log_2_ [(worker + 0.01)/(queen + 0.01)] of these brain means.

For the null we ordered each brain’s sections from anterior to posterior and drew 200 contiguous blocks of half its sections in the region, with replacement, so blocks repeat. Each block gave the same fold change against the remainder, and we pooled the draws from both brains (400 per region and gene; fixed seed). Contiguous blocks absorb anterior–posterior gradients, so this null should be wider than one from random splits. Every region had at least four sections in each brain (central complex 9 queen and 21 worker sections).

For direction we used the sign of the unshrunk pseudobulk DESeq2 log_2_ fold change for central brain Kenyon cells, flipped to worker over queen, for all 101 genes whatever their adjusted *P*. The other five regions have no matching central brain cell type.

In the three Kenyon cell compartments, 62 to 74 of the 101 panel genes exceeded the null’s 95th percentile in absolute value (Supplementary Data 17 and 18). Of these, 43 to 49 per compartment matched the snRNA-seq Kenyon cell direction. That is 66 to 69% against 49 to 50% expected from the two arms’ marginal sign rates.

Removing each region’s median caste log_2_ fold change, a shift shared by most genes, leaves 59 to 64 genes above the null in the Kenyon cell compartments and 24 to 39 in the other regions. Elsewhere, 30 to 44 genes exceeded the null in the optic neuropils, 40 in the antennal lobe and 21 in the central complex, all descriptive.

#### Antennal lobe: matched anterior–posterior range and cross-brain transfer

The queen’s antennal lobe holds a larger share of cells than the worker’s. We asked whether this reflects which part of each brain was sectioned, since the antennal lobe is traced on only 23 of the 35 worker sections. We number each brain’s two slides by ascending serial number (Supplementary Data 2), so worker slide 2 is serial 0069041. Its antennal-lobe polygons lie only in capture regions 3–5 and are much smaller than those on worker slide 1.

We therefore compared the brains only over the anterior–posterior range where the worker antennal lobe is traced. We rescaled each brain’s PASTE3 section order to a fractional position in its stack. We kept the queen sections that fall inside the interval of a traced worker section, assuming that equal fractional positions are the same anatomical level. This keeps 5,324 queen antennal-lobe cells in 20 of the 30 queen sections and 3,038 worker antennal-lobe cells in the 23 traced worker sections (22 of which contain cells).

The queen/worker antennal-lobe prevalence ratio was 2.25 over the whole atlas and 1.52 in the matched range (1.12–2.56). Dropping worker slide 2 gave 1.20 (95% interval 0.93–1.74), and keeping only capture regions 3–5 of every slide gave 1.73 (1.13–5.92). The intervals resample capture regions within each brain, not animals. Antennal-lobe composition was the same in both brains (astrocyte-like glia 45–51%; Spearman *ρ* = 0.97 across atlas types). To test cross-brain transfer, we trained a multinomial logistic regression on the 20-nearest-neighbor label frequencies of the queen’s seven statistical regions and applied it to worker cells in exactly one region on the traced worker sections (141,588 cells, 3,038 in the antennal lobe). Antennal-lobe precision and recall were 0.60 and 0.30 with per-cell atlas types, 0.66 and 0.07 with the cluster vote, and 0.74 and 0.88 with Leiden expression clusters.

### Subcellular localization analysis

We characterized subcellular transcript localization with bento-tools (Mah et al. 2024) on 28 of the 32 capture regions (15 queen, 13 worker), pooling the two brains. Transcripts and cell and nucleus boundaries were loaded from the Xenium output with spatialdata-io (Marconato et al. 2025) and filtered to the 101-gene panel. Two probes (BIMP_vNP3.1_04108 and BIMP_vNP3.1_08577) target two different genes that share the name *fatty acid synthase* and collapse to one entry in per-gene tables, giving 100 named genes. This is not the 100-gene set of the cross-modal analyses.

For each gene in each cell, bento’s random-forest classifier flags zero or more of five patterns (nuclear, nuclear edge, cytoplasmic, cell edge and *none*). About 60% of cell–gene observations carry no flag. We report this share separately and compute pattern fractions among the classified observations. An observation flagged with both a pattern and *none* counts as that pattern, so the five fractions sum to one.

For five focal genes (*Vg-like*, *VgR*, *apolpp*, *Kr-h1*, *Met*) in capture region 4 of slide 1 of each brain (queen serial 0040240, worker serial 0068401), nucleus distance distributions and within-cell cross-Ripley’s K stayed close to their permutation nulls.

We compared castes for each gene and pattern as the difference between the queen and worker means of the per-capture-region fractions, an effect size without a test. Among classified observations, the queen fraction is the higher one for 67 of 100 genes in the nuclear pattern and 89 of 100 in the cytoplasmic pattern.

Caste is confounded with instrument run, and the queen and worker runs differ in segmentation and detection (cell area 49.1 vs. 43.0 µm^2^, nucleus:cell ratio 0.501 vs. 0.524, transcript density 9.3 vs. 10.3 µm^−2^). Across capture regions, the nuclear fraction tracks the nucleus:cell area ratio (*ρ* = −0.57, *P* = 1.5 × 10^−3^) and transcript density (*ρ* = −0.65, *P* = 1.8 × 10^−4^). The runs also differ in the share of classified observations flagged *none* alone (44.2% vs. 46.1%). Renormalizing each capture region’s fractions to the four patterns removes that difference. The cytoplasmic difference then keeps its direction and the nuclear one reverses (Supplementary Fig. S19F). Leaving out any one capture region gives 80–84 queen-higher genes for the cytoplasmic pattern and 33–38 for the nuclear.

### Subcellular localization across regions and compartments

To compare localization between Kenyon cells and optic-lobe and antennal-lobe cells, we used the 55 sections with per-transcript bento localization output (28 queen, 27 worker). The other ten sections, on four capture regions, lack that output. We assigned cells to the three Kenyon cell compartments and to the lamina, medulla, lobula and antennal lobe from the region annotations, leaving out cells flagged in more than one region. Pattern fractions per section and region were computed as above.

We also fitted ELLA (Wang and Zhou 2025) (https://github.com/jadexq/ELLA), which models the radial intensity of a gene’s transcripts from the nuclear centroid (0) to the cell outline (1). In every section we sampled up to 150 cells (seed 0) from each of the seven regions. In each group we kept genes with at least 20 transcripts of quality value 20 or higher and fitted the Newton version of the model on CPU. A gene was localized when its Benjamini–Yekutieli adjusted *P* was at most 0.05, and its peak position is where its fitted intensity is highest. The profiles in Supplementary Fig. S19A average genes within each section before averaging over sections and brains.

Because Kenyon cells carry more transcripts per cell than optic-lobe cells and differ in cell and nucleus size, we compared the groups within matched bins of observations per cell (edges 20, 30, 40, 50, 60, 80 and 120), nucleus-to-cell area ratio (0.1, 0.15, 0.2, 0.25, 0.3, 0.4, 0.6 and 1) and cell area (12, 16, 20, 25, 30, 40, 55 and 80 µm^2^). We omitted bins with fewer than 200 cells in either group.

The binomial model of Supplementary Fig. S19C adds log observations per cell, log cell area and log nucleus area in turn. At the gene level we used the 39 genes with at least 200 classified observations in all seven regions in both brains. We compared each gene’s nuclear fraction in the optic-lobe regions (mean of lamina, medulla and lobula) with that in the Kenyon cell compartments.

Kenyon cells place transcripts closer to the cell edge than optic-lobe and antennal-lobe cells do. Among classified observations, the nuclear fraction is 0.18 to 0.27 in the three Kenyon cell compartments and 0.35 to 0.46 in the other four regions. ELLA places the peak at the cell edge for 99% (queen) and 94% (worker) of the significant Small-type genes. It places the peak on the nuclear side for 79 to 95% of the significant genes in each optic-lobe or antennal-lobe region (Supplementary Fig. S19A). The pattern is weaker in the Large-type and Class II compartments, where the edge holds only about 40 to 65% of the significant genes.

The difference persists in all 40 matched bins, with ratios of nuclear fractions of 1.2 to 1.8. In the binomial model, the odds ratio for a nuclear call falls from 2.14 (queen) and 2.30 (worker) with no adjustment to 1.55 and 1.94 with transcripts per cell, cell area and nucleus area included. Of the 39 genes, 38 are more nuclear in optic-lobe than in Kenyon cells in both brains.

### MALDI mass spectrometry imaging

MALDI imaging of a queen and a worker brain not used for the Xenium atlas was adapted from the protocols of Castro et al. (2025) and Okyem et al. (2025). Section preparation and acquisition are in Methods. Peptide identities and masses follow the *B. impatiens* neuropeptidome annotation. We extracted ion images of mature amidated tachykinin (APMGFQGMR-NH_2_, [M+H]^+^ *m/z* 993.4757) and short neuropeptide F (SPSLRLRF-NH_2_, [M+H]^+^ *m/z* 974.5891) from the centroided data. In each pixel we took the most intense peak within ±15 ppm of the expected mass and divided it by the pixel’s total ion count. The centroided export carries no ion-mobility dimension, so we extracted each image by mass alone, and an image can include signal from isobaric ions. MALDI is qualitative. It shows where each peptide is, not caste-level abundance, and the two brains are single specimens acquired in separate batches.

#### Averaged maps

For display, we aligned each brain’s sections with the center alignment of PASTE3 (Raphael Group 2025; Zeira et al. 2022; Liu, Zeira, and Raphael 2023), using a random 4,000 pixels per section. The alignment compared pixels by their normalized intensities in a fixed set of mass windows derived from the annotated neuropeptide precursors other than sNPF and tachykinin. These windows serve as spatial landmarks, and we do not read them as peptide identifications. We then averaged the aligned pixels of all sections in 40 µm bins (mean intensity per pixel). We left blank the bins holding fewer than 5 pixels, which lie at the tissue edge. This is the smallest count at which the standard error of a bin mean is at most half the mean for both peptides in both brains. We then rotated and translated the worker map, without mirroring, to best overlap the queen’s tissue mask, divided each map by its median over tissue and smoothed it with a one-bin Gaussian.

#### Single sections

Supplementary Fig. S17 shows single sections without averaging, in native 20 µm pixels. There, each peptide is the sum of the mass windows (three nodes of 5 ppm at the measured apex) over its [M+H]^+^, oxidised, sodium and potassium forms and the M+1 isotope. The tachykinin map sums the 993.476, 1002.476 and 1061.524 families. We subtracted an off-peak window of matched width, smoothed with a Gaussian of 0.8 pixel, and scaled each peptide from the 30th to the 99.7th percentile of tissue pixels within a brain (gamma 0.8). Each section is rotated, without mirroring, so that the axis through its two signal foci is vertical with the foci to the left of the tissue. The mushroom-body calyces in the schematic are the two largest closed regions of the viewer’s brain outline.

### Specificity of the tachykinin compartment shift

Caste and Xenium run are the same variable in the spatial cohort. We therefore tested whether the caste difference in *Tk* Kenyon cell enrichment (2.9× queen versus 6.7× worker) could reflect a run offset. Enrichment is the fraction of cells with *Tk* detected inside the Kenyon cell compartments, divided by that fraction among non-Kenyon cells (cells outside the compartments).

*Is the shift specific to Tk?* We computed the enrichment per caste for all 101 panel probes and ranked genes by log(enrichment_worker_/enrichment_queen_), which absorbs a uniform run offset. *Tk* ranks first of 101 (*z* = +4.0 against the 99-gene null of all genes except *Tk* and *sNPF*), and *sNPF* ranks third of 101. Panel genes detected in a similar share of queen non-Kenyon cells (34–44%) are detected in a median of 1.3 percentage points more worker non-Kenyon cells, whereas *Tk* is detected in 19.4 points fewer.

*Does Tk change in amount or in breadth? Tk* is detected in 97.5% (queen) and 97.6% (worker) of Kenyon cells, so detection cannot separate the castes there and we compared mean expression. Mean expression depends on how often the matrix was normalized (Data preprocessing), so we give three versions: the stored matrix, a single normalization pass and counts per 10,000 (CP10k).

Inside the compartments, worker *Tk* differs from queen by +0.1% on the stored matrix (5.07 queen versus 5.08 worker), −2.6% after one pass and −14% on CP10k. Outside, it falls 57.3% on the stored matrix (1.78 to 0.76), 57.3% after one pass and 55.1% on CP10k.

Mean *sNPF* falls inside by 33.6%, 42.0% and 63.3% and outside by 52.0%, 54.5% and 62.2%. The inside values therefore depend on normalization, and we rest the conclusion on prevalence. *Tk* falls much more outside than inside on every scale, whereas *sNPF* falls inside as well. We therefore call the *Tk* shift, but not the *sNPF* shift, a localization effect.

*Could transcript depth explain it?* We restricted both castes to a common band of 134–667 transcripts per cell, from the higher of their 10th percentiles to the lower of their 90th. The enrichment barely changes (queen 2.86 to 2.80; worker 6.67 to 6.87).

*Could segmentation bleed explain it?* Excluding non-Kenyon cells within 50 µm of a compartment cell in the same section strengthens the effect (queen 3.06×, worker 8.95×).

*Is it consistent across sections?* We recomputed the enrichment in every section with ≥20 cells on both sides of the Kenyon cell boundary (30 queen and 35 worker sections). The castes never overlap (queen 2.19–3.26×, worker 5.83–7.81×; Supplementary Fig. S21A).

*Do Tk-expressing cells lie near the Kenyon cells in 3D?* We measured each non-Kenyon cell’s distance to the nearest Kenyon cell in the 3D coordinates of the region-prediction analysis. Each brain had its own neighbor tree. We compared *Tk*-expressing and non-expressing cells by the rank-biserial effect size from the Mann–Whitney *U* statistic, without a test, because cells are not independent replicates. *Tk*-expressing cells lie closer in both castes, although the worker has far fewer *Tk*-positive non-Kenyon cells (66,645 versus the queen’s 174,424). Supplementary Fig. S21B gives the effect sizes and medians, and C, D the optic lobe fractions.

*Is the optic lobe snRNA-seq excess Kenyon cell carryover?* The optic lobe dissection also captured Kenyon cells, which express *Tk* at high rates. They make up 2.7% of the queen optic lobe sample against 4.1% of the worker’s, the opposite of what carryover would need. The queen sample is also the shallower one (median 1,938 against 2,640 transcripts per optic lobe neuron).

Within shared quintiles of per-nucleus depth, *Tk* is detected in 3.9 to 26.6% of queen optic lobe neurons against 0.6 to 4.6% of worker ones. The queen excess is also uneven across the 13 optic lobe subclusters, unlike ambient RNA.

### Genome assembly

We combined PacBio HiFi and Omni-C sequencing to construct an upgraded *Bombus impatiens* genome assembly. The final assembly (BIMP_genome_v4) comprises 19 sequences totaling 273.6 Mb: the 18 chromosome-length scaffolds and the mitochondrial genome. The chromosome-length scaffolds hold 26 contigs joined by 8 gaps of 100 bp, and the mitochondrial genome is a single contig, so the assembly has 27 contigs in total and no unplaced sequence. The scaffold N50 is 17.4 Mb. These counts were measured from the assembly FASTA. For comparison, the previous reference assembly, BIMP_2.2 (Sadd et al. 2015), has 16,060 contigs (contig N50 59 kb), and the long-read, chromosome-level assembly BIMP_3.0 (Toth et al. 2024) has 970 contigs (contig N50 3.2 Mb) in 209 sequences (NCBI assembly reports). Gene models from those assemblies use different identifiers from ours, so we did not carry them over. The EGAPx annotation identified 10,994 genes, with a BUSCO score of 99.0% for the predicted proteins (Genome annotation, Methods).

Unless noted, steps ran as pipemake pipelines in Singularity containers.

#### HiFi read filtering

We converted PacBio HiFi reads from BAM to FASTA with bamtools v2.5.2 and screened them for adapter contamination with NCBI FCS-adaptor v0.5.4 (av_screen_x, --euk). We removed flagged reads with HiFiAdapterFilt v3.0.0 (hifiadapterfiltFCS.sh). Filtering used the pipemake trim-fcs-hifi-pacbio pipeline.

#### Contig assembly

HiFi reads, at approximately 120× coverage (estimated using BIMP_2.2, GCF_000188095.3 (Sadd et al. 2015)), were assembled with hifiasm (Cheng et al. 2021) v0.24.0-r702 in primary mode (--primary) with default parameters and no Hi-C phasing. We converted the primary contigs (p_ctg.gfa) to FASTA.

#### Scaffolding

We aligned the Omni-C reads to the contig assembly with BWA-MEM2 v2.2.1, aligning read 1 and read 2 independently. We processed the alignments with the Arima Genomics mapping pipeline (aewebb/arima_mapping:05222024): 5’-end filtering (filter_five_end.pl) and pairing of read 1 and read 2 with *MAPQ* ≥ 10 (two_read_bam_combiner.pl). We added read groups and removed duplicates with GATK v4.6.1.0 (AddOrReplaceReadGroups; MarkDuplicates with REMOVE_DUPLICATES=TRUE). We scaffolded the contigs with YaHS (Zhou, McCarthy, and Durbin 2023) v1.2.2 at default settings, with and without contig error correction (without: --no-contig-ec). We generated contact maps with juicer pre (YaHS v1.2.2) and Juicer Tools (Durand, Shamim, et al. 2016) v1.19.02 and converted FASTAs with bedtools (Quinlan and Hall 2010) v2.31.1. We inspected both scaffold sets manually in Juicebox (Durand, Robinson, et al. 2016) v2.17.00 using the contact maps and selected the assembly generated without contig error correction for curation. We selected eighteen chromosome-length scaffolds (8.6–24.7 Mb), comprising 26 contigs connected by 8 joins (100 bp gaps), and generated the reviewed assembly FASTA from the curated Juicebox assembly file with juicebox_assembly_converter.py from juicebox_scripts (Phase Genomics; https://github.com/phasegenomics/juicebox_scripts; downloaded May 2025).

#### Contamination screening

We mapped HiFi reads to the reviewed assembly FASTA with minimap2 v2.28 (-ax map-hifi) (Li 2018) to estimate per-sequence coverage. We split the reviewed assembly by sequence and cut it into 250 kb chunks, which we searched against NCBI nt with BLASTn (BLAST+ v2.16.0; E-value 1e-25, maximum 10 targets, 1 HSP per target; database created 26 April 2025) and against UniProt with DIAMOND blastx v2.1.11 (--sensitive, E-value 1e-25, 1 target; release-2025_02). We combined the hits, HiFi coverage and BUSCO results (run manually; v5.7.1, hymenoptera_odb10) for the reviewed assembly in BlobToolKit v4.4.6 (--taxrule bestsumorder; NCBI taxdump 1 May 2025) and summarized per-sequence calls with blobblurb (aewebb/blobblurb:05152024). All chromosomes were assigned to *Bombus* and retained.

#### Final assembly assessment

We assessed the completeness of the reviewed (final) assembly with BUSCO v6.1.0 (run manually) in genome mode against the hymenoptera_odb12 dataset (5,920 BUSCOs). Of these, 99.5% were complete (5,889 BUSCOs; 11 duplicated), 6 were fragmented and 25 were missing. Run the same way, BIMP_2.2 was 99.2% complete and BIMP_3.0 98.6%, so the three assemblies differ mainly in contiguity.

### Experimental design, randomization and blinding

No randomization or blinding was performed. The two spatial specimens are one queen and one worker. Caste is a property of the animal rather than an assigned treatment, and every downstream step is a computational pipeline applied identically to both, except the alignment settings stated above (cells per fit and the right-angle allowance). The annotator who traced the regions knew each section’s caste, so the annotations are not blind. Sample sizes were set by animal and tissue availability, not a power calculation. No data were excluded beyond the per-cell quality filters above, applied identically to both castes, and the analysis-specific exclusions stated with each analysis.

### Software and data availability

All analysis code is at https://github.com/kocherlab/bombus-impatiens-brain-atlas, which indexes the script that produces each figure and table. Key software versions were Python 3.12, Scanpy 1.11 (Wolf, Angerer, and Theis 2018), AnnData 0.11 (Virshup et al. 2024), scikit-learn 1.9 (Pedregosa et al. 2011) and PASTE3 (Raphael Group 2025; Zeira et al. 2022; Liu, Zeira, and Raphael 2023) (https://github.com/raphael-group/paste3, commit b1f3f84). Snakemake 9.26 (Mölder et al. 2021) ran the pipeline from raw data to figures on a SLURM cluster.

Differential expression used PyDESeq2 0.5.4 (Muzellec et al. 2023; Love, Huber, and Anders 2014) with statsmodels 0.15.0 in an isolated Python 3.12 environment. Compositional testing used scCODA in pertpy 1.1.1 (Heumos et al. 2026). The PASTE3 alignment fits and the ten Tangram mapping fits ran on CPU under PyTorch 2.5.1 (the alignment in double precision). The Tangram cross-validation and the two restricted Kenyon cell projections ran on a single NVIDIA GPU (an H100 for the cross-validation) under PyTorch 2.5.1 with CUDA 12.1. config/envs/requirements-freeze.txt lists the analysis environment.

The cell type mapping and the leave-one-out cross-validation both used Tangram2 (Huang et al. 2025), the successor to Tangram (Biancalani et al. 2021), at commit 0af3056. This is not the PyPI tangram-sc package. The two are separate runs with different configurations, so the cross-validation scores describe the method on this panel and reference, not the specific mapping. The ten mapping fits (seeds 42–51) ran on CPU; the cross-validation (seed 42) ran on a GPU, where CUDA kernel non-determinism was not constrained, so a rerun on other hardware may differ in low-order digits. A different seed is a larger perturbation, so the seed comparison (Seed stability of the mapping) bounds this from above.

Raw Xenium data, the snRNA-seq libraries and the processed h5ad objects will be deposited at GEO on publication. GEO does not accept the MALDI imaging data, so they will be deposited at Zenodo under a DOI cited here on publication.

#### Additional statistics for supplementary figures

*Supplementary Fig. S2.* Going from all genes to panel genes, mean silhouette falls 0.181→0.055 (central brain, 70%) and 0.182→0.119 (optic lobe, 35%). It falls more in the central brain because five labels there are near-collinear Kenyon cell populations.

*Supplementary Fig. S26.* Caste PERMANOVAs (Anderson 2001) exclude the antennal lobe (Supplementary Fig. S15). Because caste is aliased to brain, we report each only as the share of variance between the brains, without a test. The shares are Class II (*R*^2^ = 0.082), Large-type (*R*^2^ = 0.198), medulla (*R*^2^ = 0.041), Small-type (*R*^2^ = 0.129), lobula (*R*^2^ = 0.004), lamina (*R*^2^ = 0.003) and all pooled (*R*^2^ = 0.001). Whatever differs between the brains is regionally localized, not diffuse.

*Supplementary Fig. S20.* Panel *n* counts the genes DESeq2 fitted and reported, 101 whole-brain, 98 Kenyon cells and 92 glia; all 101 panel genes are fitted in each, and 3 Kenyon cell and 9 glial genes receive no adjusted *P* value and are withheld. The whole-brain count includes *pro-corazonin* (BIMP_v4.3_002239), which is absent from the 100-gene cross-modal comparisons (Reference data and gene mapping).

*Supplementary Fig. S22. Tk*‘s queen-up prevalence in the optic lobe runs *against* a technical gradient. The queen sample is shallower (median 2,274 vs. 2,759 UMI/nucleus), and across genes it leans worker-up (29.9% of genes queen-higher). *Tk*‘s +7.5 pp difference across all optic lobe-dissection nuclei (4.8% worker, 12.3% queen; *n* = 7,921 and 12,312) sits at the 98.7th percentile of the per-gene differences. Restricted to optic lobe neurons, as in Fig. 5D, the difference is +10.5 pp (2.0% to 12.6%; *n* = 5,475 worker and 8,584 queen neurons).

*Supplementary Data 13.* The 671 pooled glial DEGs split 506 queen-biased and 165 worker-biased.

## Notes

https://kocherlab.github.io/bombus-impatiens-brain-atlas/

