## Supplementary Data 1-18 for "A 3D transcriptomic atlas of the queen and worker bumble bee brain": Supplementary_Data_README.md

# Supplementary Data

CSV files, UTF-8, one header row. Methods are in the paper. Code: https://github.com/kocherlab/bombus-impatiens-brain-atlas

**Caste fold changes:** `snrna_*` and `glia_*` files are queen/worker; every caste column in the `regional_*` files is worker/queen.

**Fly orthologs:** `dmel_ortholog_call` columns are genome-wide reciprocal best hits; `dmel_ortholog_method` columns are the panel's curated calls, so a panel gene can be blank in one and filled in the other.

| File | Contents | Rows |
|---|---|---|
| `xenium_panel_key.csv` | The 101 Xenium probes: gene IDs, fly orthologs, design category | 101 |
| `xenium_qc_metrics.csv` | Xenium run metrics per capture region; last row is the median | 33 |
| `snrna_populations_top50.csv` | The 29 snRNA-seq populations: nuclei per caste and top 50 markers | 1,450 |
| `snrna_caste_degs.csv` | Caste-different genes (FDR < 0.05) by central brain cell type (snRNA-seq) | 2,384 |
| `glia_subtype_caste_de_top10.csv` | Top 10 caste-different genes in each of four glial subtypes | 40 |
| `cnmf_program_caste.csv` | Queen vs worker usage of 50 expression programs (cNMF) per cell type | 650 |
| `snrna_caste_gsea_celltypes.csv` | GO enrichment of the caste contrast, every term tested | 65,297 |
| `snrna_library_qc.csv` | Cell Ranger metrics and CellBender settings per snRNA-seq sample | 8 |
| `snrna_annotation_markers.csv` | Marker genes and references used to name the central brain clusters | 20 |
| `cnmf_program_go_terms.csv` | GO terms enriched in the expression programs (FDR < 0.25) | 9,693 |
| `egapx_rnaseq_samples.csv` | RNA-seq libraries used to annotate the genome | 37 |
| `egapx_isoseq_flnc.csv` | Iso-Seq read sets used to annotate the genome | 2 |
| `glia_caste_de_top10.csv` | Top 10 caste-different genes, pooled glia (snRNA-seq) | 10 |
| `snrna_markers_top500.csv` | Top 500 marker genes of each of the 17 cell types | 8,500 |
| `spatial_markers_top500.csv` | Top 500 genes of each brain region | 4,000 |
| `spatial_measured_gene_scores.csv` | 100 panel genes (all but corazonin) in every region | 800 |
| `regional_caste_de.csv` | Queen vs worker, 101 panel genes, six brain regions (Xenium) | 606 |
| `regional_caste_benchmark.csv` | Regional queen vs worker differences vs differences within one brain | 808 |

## `xenium_panel_key.csv`

100 of 101 probes are in the snRNA-seq reference (corazonin is missing from the optic lobe data).

Two genes are both named fatty acid synthase, so there are 101 probes but 100 distinct gene names.

| Column | Meaning |
|---|---|
| `symbol` | Gene name used in the paper |
| `symbol_source` | Where that name comes from |
| `gene_id` | *B. impatiens* gene ID (BIMP_v4.3); MT-* for mitochondrial genes |
| `xenium_probe_id` | Xenium panel probe ID |
| `ncbi_gene` | NCBI (LOC) gene ID |
| `ncbi_protein_name` | NCBI protein name |
| `dmel_ortholog_symbol` | Fly ortholog name; blank if none was called or no name was retrieved |
| `dmel_flybase_id` | Fly ortholog FlyBase ID; blank if none was called |
| `dmel_ortholog_method` | How the panel's fly ortholog was called |
| `category` | Cell type or signalling class marked; blank if none |
| `relevance` | Function the gene was chosen for; blank if none |
| `anatomical_marker` | Cell type or region marked; blank if none |
| `molecular_class` | Transmitter system or protein class; blank if none |
| `circuit_sender` | Signal the cells send; blank if none |
| `circuit_receiver` | Signal the cells receive; blank if none |
| `in_snrna_reference` | Gene is in the combined snRNA-seq reference |
| `probe_note` | Marks the two fatty acid synthase probes |

## `xenium_qc_metrics.csv`

| Column | Meaning |
|---|---|
| `caste` | queen, worker, or all (median row) |
| `slide` | Xenium slide serial number (seven digits) |
| `capture_region` | Xenium output folder for the region |
| `median_transcripts_per_cell` | Median transcripts per cell |
| `median_genes_per_cell` | Median genes per cell |
| `num_cells_detected` | Cells detected |
| `adjusted_negative_control_probe_rate` | Negative control probe rate |
| `adjusted_negative_control_codeword_rate` | Negative control codeword rate |
| `negative_control_probe_counts_per_control_per_cell` | Negative control counts per control per cell |
| `estimated_number_of_false_positive_transcripts_per_cell` | Estimated false transcripts per cell |
| `fraction_transcripts_decoded_q20` | Fraction of transcripts with quality Q20 or better |
| `fraction_transcripts_assigned` | Fraction of Q20 transcripts assigned to a cell |
| `decoded_transcripts_per_100um2` | Assigned transcripts per 100 um2 of cell area |
| `false_positives_pct_of_median_transcripts` | False transcripts as % of median transcripts per cell |

## `snrna_populations_top50.csv`

The 29 transcriptionally distinct populations. OL_1 to OL_13 are unannotated optic lobe subclusters.

| Column | Meaning |
|---|---|
| `population_id` | Population number, paper order |
| `population` | Population name |
| `pooled_group` | Broader group the cell type belongs to |
| `nuclei_queen` | Queen nuclei |
| `nuclei_worker` | Worker nuclei |
| `panel_genes_in_top50` | Panel genes among the 50 markers |
| `rank` | 1 = highest Wilcoxon score in the cell type |
| `gene_id` | *B. impatiens* gene ID (BIMP_v4.3); MT-* for mitochondrial genes |
| `symbol` | Gene name; blank if none |
| `description` | Gene product; blank if none |
| `dmel_ortholog_symbol` | Fly ortholog name; blank if none was called or no name was retrieved |
| `dmel_flybase_id` | Fly ortholog FlyBase ID; blank if none was called |
| `dmel_ortholog_call` | Reciprocal best hit, one-to-one or one-to-many |
| `wilcoxon_score` | Wilcoxon test z-score, cell type vs all others |
| `log2_fold_change` | log2 fold change, this group vs the rest |
| `adjusted_p_value` | Benjamini-Hochberg adjusted P |
| `on_xenium_panel` | Gene is one of the 101 panel genes |

## `snrna_caste_degs.csv`

The gene total quoted in the text (1,502) leaves out photoreceptors. Gene names are the genome annotation's; for the paper's panel names match `gene_id` in `xenium_panel_key.csv`.

| Column | Meaning |
|---|---|
| `cell_type` | Cell type |
| `gene_id` | *B. impatiens* gene ID (BIMP_v4.3); MT-* for mitochondrial genes |
| `gene_name` | Annotation gene name; blank if none |
| `description` | Gene product; blank if none |
| `display_name` | Name, else description, else ID |
| `gene_biotype` | Gene type (protein coding, lncRNA, ...) |
| `chromosome` | Chromosome |
| `direction` | Caste with higher expression |
| `baseMean` | Mean normalized counts (DESeq2) |
| `log2FoldChange` | Positive = higher in queens |
| `lfcSE` | Standard error of the fold change |
| `stat` | Wald statistic |
| `pvalue` | P value |
| `padj` | Benjamini-Hochberg adjusted P |
| `flag` | Rows to treat with care (photoreceptors, vitellogenin) |

## `glia_subtype_caste_de_top10.csv`

| Column | Meaning |
|---|---|
| `cell_type` | Cell type |
| `rank` | 1 = smallest adjusted P |
| `gene_id` | *B. impatiens* gene ID (BIMP_v4.3); MT-* for mitochondrial genes |
| `description` | Gene product; blank if none |
| `gene_biotype` | Gene type (protein coding, lncRNA, ...) |
| `dmel_ortholog_symbol` | Fly ortholog name; blank if none was called or no name was retrieved |
| `dmel_flybase_id` | Fly ortholog FlyBase ID; blank if none was called |
| `dmel_ortholog_call` | Reciprocal best hit, one-to-one or one-to-many |
| `higher_in` | Caste with higher expression |
| `log2_fold_change_queen_over_worker` | Positive = higher in queens |
| `adjusted_p_value` | Benjamini-Hochberg adjusted P |
| `degs_in_cell_type` | Caste-different genes in this subtype |
| `genes_tested_in_cell_type` | Genes tested in this subtype |
| `on_xenium_panel` | Gene is one of the 101 panel genes |

## `cnmf_program_caste.csv`

Replication rule: same direction in all three trials, |mean| >= 0.5 SD, the weakest trial >= 0.25 SD and mean usage >= 2 percent. Descriptive only: the smallest attainable permutation P is 0.25.

| Column | Meaning |
|---|---|
| `cell_type` | Cell type |
| `program` | Expression program number |
| `effect_trial_1` | Queen minus worker usage, in SD, trial 1 |
| `effect_trial_2` | Same, trial 2; blank for hemocytes (too few nuclei) |
| `effect_trial_3` | Same, trial 3 |
| `mean_effect` | Mean of the trials |
| `weakest_trial_abs_effect` | Smallest absolute trial effect |
| `same_sign_all_trials` | All three trials agree in direction (False for hemocytes) |
| `usage_pct` | Mean program usage in this cell type (%) |
| `replicated` | Passes the replication rule above |
| `program_home_cell_type` | Cell type with the most total usage (favors abundant types) |
| `program_home_fraction` | Its share of the program's total usage |
| `program_label` | Figure label; blank if not shown; dagger = from top genes, no GO term |
| `program_label_go_id` | GO term behind the label |
| `program_label_go_fdr` | FDR of that term |

## `snrna_caste_gsea_celltypes.csv`

| Column | Meaning |
|---|---|
| `cell_type` | Cell type |
| `direction` | queen-up (NES > 0) or worker-up |
| `go_id` | GO term ID |
| `term` | GO term name; blank for GO IDs since merged into another |
| `namespace` | BP, MF or CC; blank for merged GO IDs |
| `NES` | Normalized enrichment score |
| `nominal_p` | Unadjusted P (1,000 permutations) |
| `FDR_q` | FDR |
| `FWER_p` | Family-wise error P |
| `n_genes_in_set` | Genes in the set |
| `n_leading_edge` | Genes of the set in the leading edge |
| `gene_pct` | Percent of the ranked list reached at the leading edge |
| `n_ranked` | Genes ranked |
| `leading_edge_genes` | Genes driving the enrichment (BIMP_v4.3 IDs) |

## `snrna_library_qc.csv`

| Column | Meaning |
|---|---|
| `Tissue` | Central brain or optic lobe |
| `Run` | Trial |
| `Sample ID` | Sample name |
| `Caste` | Queen or worker |
| `Cells` | Nuclei called by Cell Ranger, before filtering |
| `Confidently mapped antisense` | Cell Ranger mapping fraction of reads (0-1) |
| `Confidently mapped reads in cells` | Fraction of mapped reads in called cells (low = more ambient RNA) |
| `Confidently mapped to exonic regions` | Cell Ranger mapping fraction of reads (0-1) |
| `Confidently mapped to genome` | Cell Ranger mapping fraction of reads (0-1) |
| `Confidently mapped to intergenic regions` | Cell Ranger mapping fraction of reads (0-1) |
| `Confidently mapped to intronic regions` | Cell Ranger mapping fraction of reads (0-1) |
| `Confidently mapped to transcriptome` | Cell Ranger mapping fraction of reads (0-1) |
| `Mapped to genome` | Cell Ranger mapping fraction of reads (0-1) |
| `Median UMI counts per cell` | Median UMIs per cell |
| `Median genes per cell` | Median genes per cell |
| `Number of reads in cells` | Reads in cells |
| `Total genes detected` | Genes detected |
| `Cellbender_Notes` | CellBender settings |

## `snrna_annotation_markers.csv`

| Column | Meaning |
|---|---|
| `leiden cluster (res = 0.60)` | Cluster number |
| `lineage` | Broad lineage |
| `major_cellType` | Major cell type |
| `fine_cellType` | Fine cell type |
| `markers` | Marker genes used to name the cluster |
| `references` | Sources for those markers |

## `cnmf_program_go_terms.csv`

Programs with no term at FDR < 0.25 have no rows (14, 19, 24, 26, 28, 30, 34, 35, 39, 43, 48, 50), except program 18, shown in the figure, which has one empty row.

| Column | Meaning |
|---|---|
| `program` | Expression program number |
| `in_figure` | Program is shown in the caste figure |
| `replicated_caste_effect` | Cell types passing the replication rule; blank if none |
| `namespace` | BP (process), MF (function) or CC (component) |
| `go_id` | GO term ID |
| `term` | GO term name |
| `NES` | Normalized enrichment score |
| `nominal_p` | Unadjusted P (1,000 permutations) |
| `FDR_all_GO_library` | FDR across all GO terms |
| `FDR_BP_only_library` | FDR across process terms only (figure programs) |
| `tier` | FDR band: below 0.05, 0.05 to 0.25, or no term |
| `n_genes_in_set` | Genes in the set |
| `gene_pct` | Percent of the ranked list reached at the leading edge |
| `n_leading_edge` | Number of leading-edge genes |
| `leading_edge_genes` | Genes driving the enrichment; a bare number is a BIMP_v4.3 ID |

## `egapx_rnaseq_samples.csv`

| Column | Meaning |
|---|---|
| `#` | Row number |
| `Source` | NCBI SRA or in-house |
| `Sample` | Run or library name |
| `R1 file` | Read 1 file |
| `R2 file` | Read 2 file |
| `EGAPx entries` | Times the library appears in the annotation input |

## `egapx_isoseq_flnc.csv`

| Column | Meaning |
|---|---|
| `egapx_set` | Read set name |
| `egapx_input_fasta` | FASTA given to the annotation pipeline |
| `smrt_link_flnc_bam` | Source BAM |
| `pacbio_bio_sample` | PacBio sample name |
| `barcode` | Barcode |
| `library` | Library name |
| `movie` | Movie name |
| `run_id` | Sequencing run ID |
| `smrt_cell_id` | SMRT Cell ID |
| `segmented_reads_with_primers` | Reads with both primers |
| `flnc_reads` | Full-length reads before the poly(A) filter |
| `flnc_polya_reads` | Of those, with a poly(A) tail (the set used) |

## `glia_caste_de_top10.csv`

| Column | Meaning |
|---|---|
| `rank` | 1 = smallest adjusted P |
| `gene_id` | *B. impatiens* gene ID (BIMP_v4.3); MT-* for mitochondrial genes |
| `description` | Gene product; blank if none |
| `gene_biotype` | Gene type (protein coding, lncRNA, ...) |
| `dmel_ortholog_symbol` | Fly ortholog name; blank if none was called or no name was retrieved |
| `dmel_flybase_id` | Fly ortholog FlyBase ID; blank if none was called |
| `dmel_ortholog_call` | Reciprocal best hit, one-to-one or one-to-many |
| `higher_in` | Caste with higher expression |
| `log2_fold_change_queen_over_worker` | Positive = higher in queens |
| `adjusted_p_value` | Benjamini-Hochberg adjusted P |
| `on_xenium_panel` | Gene is one of the 101 panel genes |

## `snrna_markers_top500.csv`

| Column | Meaning |
|---|---|
| `cell_type` | Cell type |
| `pooled_group` | Broader group the cell type belongs to |
| `rank` | 1 = highest Wilcoxon score in the cell type |
| `gene_id` | *B. impatiens* gene ID (BIMP_v4.3); MT-* for mitochondrial genes |
| `symbol` | Gene name; blank if none |
| `description` | Gene product; blank if none |
| `dmel_ortholog_symbol` | Fly ortholog name; blank if none was called or no name was retrieved |
| `dmel_flybase_id` | Fly ortholog FlyBase ID; blank if none was called |
| `dmel_ortholog_call` | Reciprocal best hit, one-to-one or one-to-many |
| `wilcoxon_score` | Wilcoxon test z-score, cell type vs all others |
| `log2_fold_change` | log2 fold change, this group vs the rest |
| `adjusted_p_value` | Benjamini-Hochberg adjusted P |
| `cohens_d` | Effect size: difference in means / pooled SD |
| `on_xenium_panel` | Gene is one of the 101 panel genes |

## `spatial_markers_top500.csv`

Measured means are log(1 + counts per 10,000); Inferred means are predicted from square-rooted reference expression, not measured. The two are on different scales.

| Column | Meaning |
|---|---|
| `region` | Brain region (Kenyon cell compartments are named by their cell type) |
| `rank` | 1 = largest Cohen's d |
| `gene_id` | *B. impatiens* gene ID (BIMP_v4.3); MT-* for mitochondrial genes |
| `symbol` | Gene name; blank if none |
| `description` | Gene product; blank if none |
| `dmel_ortholog_symbol` | Fly ortholog name; blank if none was called or no name was retrieved |
| `dmel_flybase_id` | Fly ortholog FlyBase ID; blank if none was called |
| `dmel_ortholog_call` | Reciprocal best hit, one-to-one or one-to-many |
| `basis` | Measured (panel gene, Xenium counts) or Inferred (predicted from the snRNA-seq reference) |
| `cohens_d` | Effect size: difference in means / pooled SD |
| `log2_fold_change` | log2((region mean + 0.001) / (mean elsewhere + 0.001)) |
| `mean_expression_in_region` | Mean expression per cell in the region |
| `mean_expression_elsewhere` | Mean expression per cell elsewhere |

## `spatial_measured_gene_scores.csv`

| Column | Meaning |
|---|---|
| `region` | Brain region (Kenyon cell compartments are named by their cell type) |
| `rank_among_measured` | Rank among the 100 measured genes in the region |
| `gene_id` | *B. impatiens* gene ID (BIMP_v4.3); MT-* for mitochondrial genes |
| `symbol` | Gene name; blank if none |
| `description` | Gene product; blank if none |
| `dmel_ortholog_symbol` | Fly ortholog name; blank if none was called or no name was retrieved |
| `dmel_flybase_id` | Fly ortholog FlyBase ID; blank if none was called |
| `dmel_ortholog_call` | Reciprocal best hit, one-to-one or one-to-many |
| `cohens_d` | Effect size: difference in means / pooled SD |

## `regional_caste_de.csv`

No P values: there is one brain per caste.

| Column | Meaning |
|---|---|
| `region` | Brain region (Kenyon cell compartments are named by their cell type) |
| `rank_in_region` | 1 = most consistent across sections, then largest fold change |
| `gene_id` | *B. impatiens* gene ID (BIMP_v4.3); MT-* for mitochondrial genes |
| `xenium_probe_id` | Xenium panel probe ID |
| `symbol` | Gene name; blank if none |
| `description` | Gene product; blank if none |
| `dmel_ortholog_symbol` | Fly ortholog name; blank if none was called or no name was retrieved |
| `dmel_flybase_id` | Fly ortholog FlyBase ID; blank if none was called |
| `dmel_ortholog_method` | How the panel's fly ortholog was called |
| `log2_fold_change_worker_over_queen` | Positive = higher in workers |
| `slice_consistency` | +1 = every worker section above every queen section; -1 = reverse |
| `mean_expression_queen` | Mean log-normalized expression, averaged over sections (queen) |
| `mean_expression_worker` | Same, worker |
| `sections_queen` | Queen sections used |
| `sections_worker` | Worker sections used |
| `cells_queen` | Queen cells used |
| `cells_worker` | Worker cells used |

## `regional_caste_benchmark.csv`

No P values for the Xenium comparison: there is one brain per caste.

| Column | Meaning |
|---|---|
| `region` | Brain region (Kenyon cell compartments are named by their cell type) |
| `region_class` | statistical, statistical_no_pvalue (antennal lobe) or descriptive_only (central complex) |
| `rank_in_region` | 1 = largest ratio to benchmark |
| `gene_id` | *B. impatiens* gene ID (BIMP_v4.3); MT-* for mitochondrial genes |
| `xenium_probe_id` | Xenium panel probe ID |
| `symbol` | Gene name; blank if none |
| `description` | Gene product; blank if none |
| `dmel_ortholog_symbol` | Fly ortholog name; blank if none was called or no name was retrieved |
| `dmel_flybase_id` | Fly ortholog FlyBase ID; blank if none was called |
| `dmel_ortholog_method` | How the panel's fly ortholog was called |
| `log2_fold_change_worker_over_queen` | Positive = higher in workers |
| `slice_consistency` | +1 = every worker section above every queen section; -1 = reverse |
| `mean_expression_queen` | Mean log-normalized expression, averaged over sections (queen) |
| `mean_expression_worker` | Same, worker |
| `benchmark_p95_abs_log2_fold_change` | How much two halves of one brain differ (95th percentile) |
| `ratio_to_benchmark` | Absolute caste log2 fold change / benchmark |
| `exceeds_benchmark` | Ratio above 1 (a yardstick, not a significance test) |
| `region_median_log2_fold_change` | Median shift across all panel genes in the region |
| `log2_fold_change_centred` | Fold change after removing that shift |
| `benchmark_p95_centred` | Benchmark with each split centred the same way |
| `exceeds_benchmark_centred` | Centred fold change exceeds centred benchmark |
| `snrna_comparator` | snRNA-seq group compared: Kenyon cells for the three compartments, all central brain nuclei elsewhere |
| `snrna_log2_fold_change_worker_over_queen` | snRNA-seq fold change; positive = higher in workers |
| `snrna_adjusted_p_value` | snRNA-seq adjusted P |
| `same_direction_as_snrna` | Xenium and snRNA-seq agree in direction |
| `cells_queen` | Queen cells used |
| `cells_worker` | Worker cells used |
| `sections_queen` | Queen sections used |
| `sections_worker` | Worker sections used |
| `sections_total_queen` | All queen sections |
| `sections_total_worker` | All worker sections |
| `sections_untraced_queen` | Queen sections on slides with no outline for the region |
| `sections_untraced_worker` | Same, worker |
| `benchmark_null_draws` | Splits into contiguous half-blocks of sections |
| `coverage_note` | Sections missing the region, if any |
